# Paleogenomic evidence of bacterial pathogen infections in Mexico following European Colonization

**DOI:** 10.64898/2026.12.10.772972

**Authors:** Laura Carrillo-Olivas, Itzy Daniela Pérez-Alvarado, Xavier Roca-Rada, Mateo Jiménez-Sotelo, Maximiliano Enrique Bustamante-Lira, Miriam Bravo-López, Viridiana Villa-Islas, Alejandra Castillo, Ernesto Garfias-Morales, Julie K. Wesp, Walter Nicolás-Ortega, Miguel Angel Flores-Varela, Corina Solís, María Rodríguez-Ceja, Jorge Gómez-Valdés, Maria Moreno-Cabrera, Alejandro Meraz-Moreno, Marcela Sandoval-Velasco, Lourdes Márquez-Morfin, Daniel Blanco-Melo, Emilia Huerta-Sanchez, Flora Jay, María C. Ávila-Arcos

## Abstract

European colonization altered the American disease landscape, yet genomic traits of introduced pathogens remain poorly characterized. We analyzed the genomes and metagenomes of 95 individuals from colonial-period epidemic and non-epidemic contexts from Mexico City, uncovering a suite of bacterial infections and an ancestry-biased pathogen distribution. Pathogens with the genetic potential to cause systemic infections, including *S. enterica, S. pneumoniae and S. pyogenes,* concentrated among one African and non-admixed Indigenous individuals, whereas periodontal “Red Complex” bacteria were ubiquitous across ancestries. We identify new introductions for *S. pneumoniae*, *T. denticola*, and *P. gingivalis* and reveal typhoidal/non-typhoidal *S. enterica* co-circulation. Our findings suggest that colonization created social structures that disproportionately affected the health of Indigenous peoples, offering a historical framework for understanding the emergence of health disparities in colonized societies.

## Main Text

The European colonization of the Americas set off a cascade of demographic, ecological and epidemiological transformations (1,2). In New Spain (modern-day Mexico), the arrival of Spaniards, the forced displacement of enslaved Africans and the subjugation of Indigenous populations under colonial regimes reshaped the social and disease landscapes at an unprecedented scale (3).

Historical, documentary and archaeological sources such as codices, paintings, and skeletal lesions provide clear descriptions of epidemic disease in early colonial Mexico (4–7). These accounts consistently describe a high burden of hemorrhagic, enteric, respiratory, and oral diseases, mainly affecting the Indigenous populations(4–6,8). While the devastating demographic effects of colonial epidemics are well documented (9), their molecular and evolutionary legacies remain incompletely resolved. Of particular interest is how pathogens brought during the European colonial period (1510–1821) interacted with new host populations. Furthermore, as a colonial diverse colonial population began to form, it is yet to be explored how the susceptibility to infectious disease was distributed across the emerging demographic and social groups.

Ancient DNA (aDNA) research of archaeological remains from Mexico has uncovered several pathogens, including *Salmonella enterica*, which has been suggested as a possible agent of a fever-related epidemic outbreak termed *Cocoliztli* (10), though it persisted within urban populations beyond widespread epidemic events (11). In addition, ancient sequences representing distinct treponemal lineages have been identified both before (12) and after (13,14) European arrival, revealing distinct lineages between periods. Also, pathogens with an African origin during the colonial period have been identified, including hepatitis B virus and human parvovirus B19 (13,15,16). Finally, a clear example of pathogen lineage replacement associated with introductions during colonization has been documented for the oral pathogen

*Tannerella forsythia* (17). Together, these studies have provided important insights into specific diseases and transmission histories but have largely focused on individual pathogens. However, a comprehensive molecular characterization of the diversity of pathogens co-circulating during early colonial Mexico, their origins, and differential impact in the emerging multiethnic society, has not been examined.

To address this gap, we used a paleogenomic approach to jointly identify ancient bacterial pathogen DNA and host genetic ancestry in 95 individuals from two colonial urban contexts in Mexico City: the *Hospital Real San José de los Naturales* (HSJN, n=75), an urban hospital primarily serving Indigenous populations between the sixteenth and eighteenth centuries (6), and the Temple of the Immaculate Conception (“*La Conchita*”, n=20), the first colonial chapel in Mexico with burials spanning from its 16th–17th-century open-chapel phase to its early 18th-century reconstruction (18). We recovered and characterized the genomes of 13 bacterial pathogens obtained from 33 individuals across sites. These include respiratory, enteric and oral pathogens with distinct inferred continental origins and differential presence between Indigenous and non-Indigenous hosts. To our knowledge, this work represents the first integrated analysis of multiple bacterial pathogens alongside host ancestry. This joint analysis provides a broader framework to understand how the colonial social class, where power imbalances were driven by the convergence and mixing of people with different continental ancestries, shaped the infectious disease landscape and their evolutionary trajectories.

### Colonial Individuals Sampling and Genomic Data Generation

To characterize host genetic ancestry and associated pathogens, we screened archaeological samples from 95 individuals excavated at two colonial sites in Mexico City (Fig. 1A, Table S1). A total of 75 individuals were sampled from the HSJN archaeological collection, with dental calculus additionally collected from seven of these individuals (Table S2). Fifteen individuals were collected from the *La Conchita*. Furthermore, we generated additional shotgun sequencing data for five individuals from *La Conchita* previously reported at lower sequencing depth in (15,17) (Table S1), yielding genome-wide and metagenomic data for the 95 colonial individuals.

**Fig. 1.**
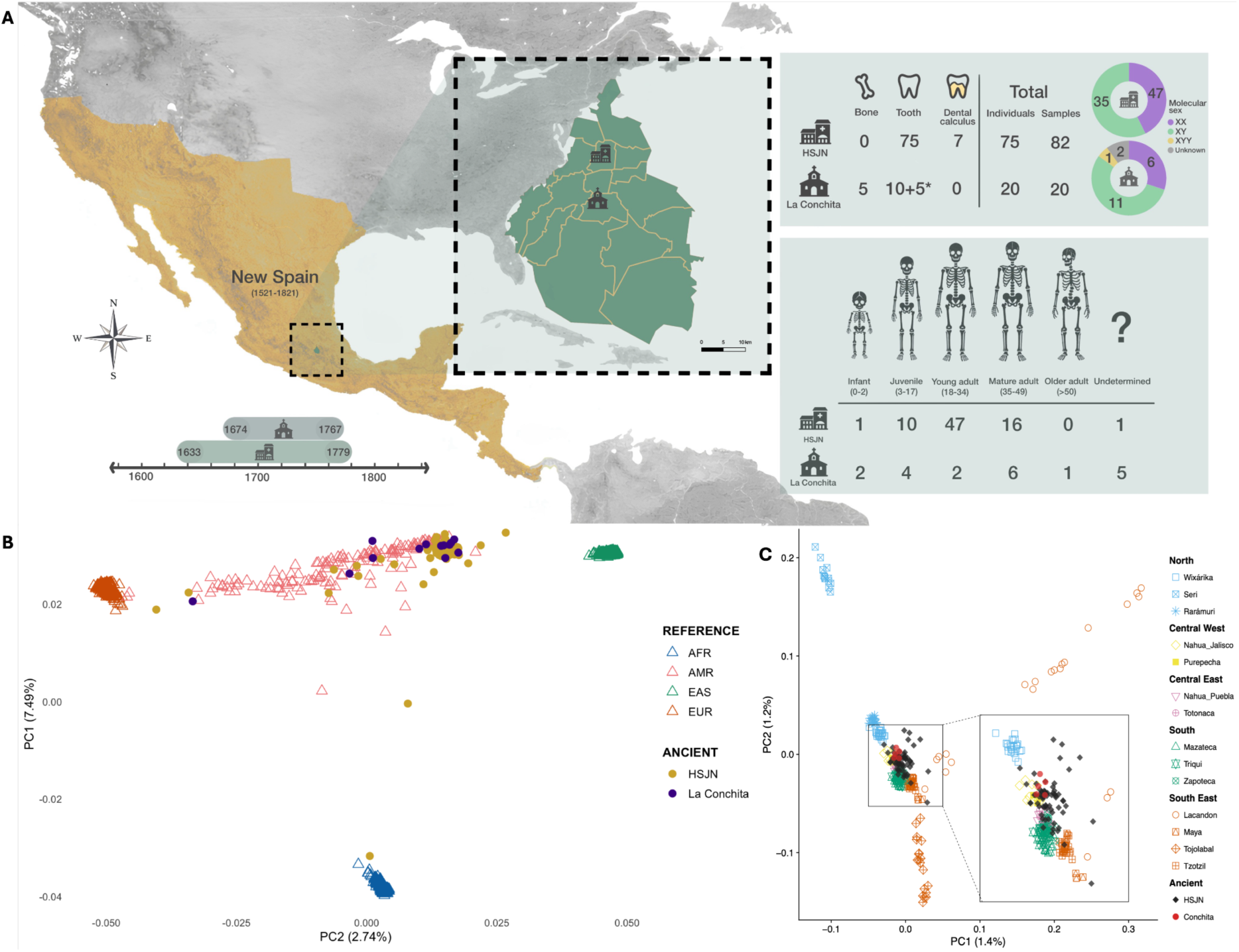
Geographic origin, sample type, and genetic affinities of ancient individuals from HSJN and *La Conchita*. **(A)** Geographic and temporal location of the archaeological sites HSJN and *La Conchita* within New Spain. The main panel displays the skeletal elements analyzed (bone, tooth, and dental calculus), the number of individuals and samples per site, molecular sex and the age distribution of the individuals. **(B)** PCA projecting ancient individuals from HSJN and *La Conchita* onto the genetic variation of present-day continental populations from the 1000 Genomes Project (AFR, AMR, EAS, EUR). **(C)** PCA projecting colonial individuals with mainly Indigenous American ancestry (n=72) onto a reference panel of present-day Native American ancestry from the Native Mexican Diversity Panel NMDP (19).

All individuals from HSJN were represented by tooth samples. Samples from *La Conchita* individuals included teeth and cranial bone fragments. Radiocarbon dating on a subset of the individuals yielded calibrated date ranges between 1633 and 1779 AD (Table S3, Fig. S1-S16). These dates overlap with the documentary evidence that places the operation of the colonial Hospital between 1531 and 1822 (6). Sampling and processing of archaeological human remains were conducted following approval by the Archaeology Council within Mexico’s Institute of Anthropology and History (INAH). The sequencing data obtained from teeth and bone yielded low-coverage nuclear genomes (Fig. S17) ranging between <0.001x and 0.31x (Table S4). Mitochondrial (mtDNA) genomes >1x were recovered for 89 individuals after targeted capture enrichment of the libraries with the lowest mtDNA coverage (Table S5). Modern human DNA contamination estimates were overall low, based on mitochondrial DNA (mtDNA) (1-3%, Table S6) and sex chromosomes (0-2%, Table S7) (Materials and Methods).

Molecular sex was determined for 93 of the 95 individuals using the method in (20) (Fig. 2B, Fig. S18, Table S8), assigning 55 individuals as XY and 37 as XX. Interestingly, in *La Conchita* we identified one XYY individual (CO-09, Table S8), though their low coverage (0.0004X, Table S4) warrants a cautious interpretation of this assignment.

**Fig. 2.**
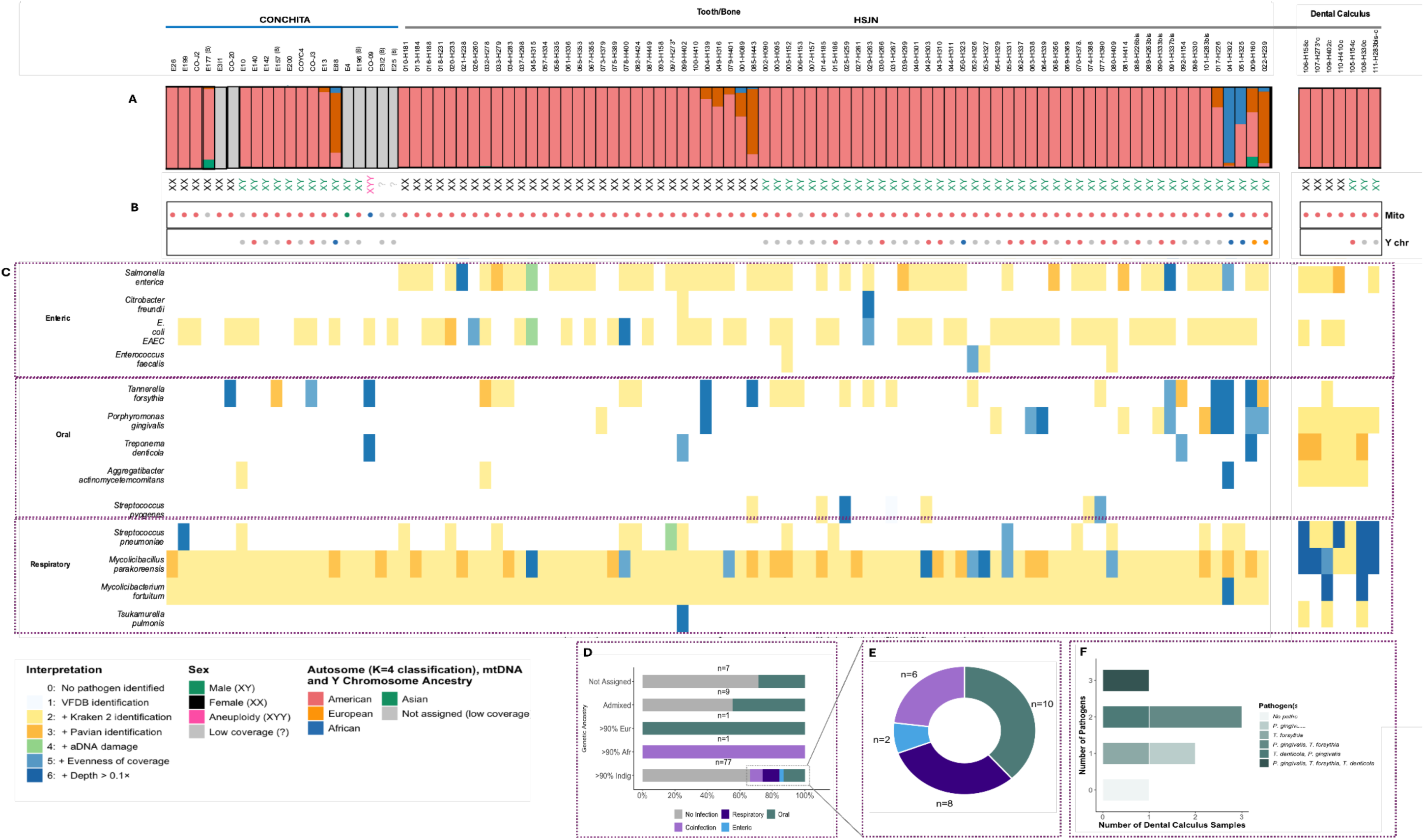
Host ancestry, molecular sex, and pathogen identification in colonial individuals from Mexico City. Individual IDs are shown above each bar, with bone samples indicated with the letter B in parentheses, while dental calculus samples have a “c” after the ID, the rest represent teeth samples. **(A)** Global ancestry proportions at K=4 estimated with ADMIXTURE. **(B)** Molecular sex, mitochondrial (mtDNA) and Y-chromosome haplogroup classification. Host ancestry shown in dental calculus was obtained from the teeth data. **(C)** Heatmap displaying the distribution of ancient pathogen scores (0–6) across individuals (x-axis) for 13 bacterial taxa (y-axis), grouped by oral, enteric, and respiratory categories. Scores are incremental: a score of n indicates that criteria 1 through n were met (see color key). Blue tones (scores 5–6) represent high-confidence pathogen identifications. **(D)** Proportion of individuals with detected pathogen categories grouped by genetic ancestry category. **(E)** Distribution of infection categories among individuals with >90% Indigenous ancestry. **(F)** Distribution of the number of detected pathogens and specific pathogen combinations in dental calculus samples.

### Genetic Ancestry in Colonial Individuals from Mexico

We explored the genetic ancestry composition of the colonial individuals in our study using uniparental markers (mtDNA and Y chromosome) and autosomal sequence data (Fig. 1B-C, 2A-B). Even though the HSJN was created to serve the Indigenous (*Naturales*) individuals, previous studies on this collection (13,15) identified several individuals of African ancestry, which warranted further exploration of genetic ancestry in the newly sampled HSJN individuals. A vast majority (93%) of colonial individuals carried subhaplogroups of the four founding Native American mtDNA haplogroups (A2, B2, C, and D1) (Fig. 2B, Table S6). One individual from *La Conchita* (CO-09) and one from HSJN (041-H302) carried African mtDNA haplogroups (L3b1a11 and L0a1b1a, respectively), while one individual (085-H443) from HSJN exhibited a European haplogroup (H11a+152) (Fig. 2B, Table S6). We were able to assign Y-chromosome haplogroups for 24 out of the 46 male individuals (Fig. 2B, Table S7), 18 (75%) of which carried Indigenous American haplogroups belonging to the Q lineage. Two individuals exhibited European haplogroups (R-Y3 and R-L23), and four exhibited African lineages (A1, B-M8357, E-PF2546, and E-L133).

To characterize the autosomal genetic ancestry of the colonial individuals, we performed ADMIXTURE (21) and Principal Component Analysis (PCA) (22). We intersected the autosomal data with the 1000 Genomes Project (1KGP) (23) and the Native Mexican Diversity Panel (19) (Materials and Methods, Table S9). When projecting the ancient genomic data (n=88) on the first two PCs built from African, European, East Asian, and Latin American populations from the 1KGP, the vast majority of individuals (n=77, 87.5%) cluster with the Indigenous American extreme of Latin Americans (Fig. 1B, Fig. 2F). The remaining 11 individuals exhibit non-Indigenous or admixed origins: 1 individual presents high European ancestry (>90%), 1 presents high African ancestry (>90%), and 9 individuals (10.2%) fall along intermediate positions of 3-way admixture clines (Fig. 2F). This is also supported by ADMIXTURE (from K=3 to K=6) analysis with continental reference populations (Fig. S19-S21), where admixed colonial individuals display varying proportions of European and African components (Fig. 2A). Furthermore, focusing on colonial individuals with unadmixed Indigenous ancestry (n=72), PCA and subcontinental ADMIXTURE analyses (from K=3 to K=12) reveal fine-scale regional affinity, clustering predominantly with present-day Central Mexican populations, specifically Totonac and Nahua (Fig. 1C, Fig. S22-S23).

### Differential pathogen burden by ancestry and infection type in colonial Individuals from Mexico

To identify pathogenic bacterial species, we performed a systematic analysis of non-human reads including taxonomic classification tools (24–26), presence of virulence factors (VFs), aDNA damage patterns, depth, and evenness of coverage (Materials and Methods). We aggregated these into a score (0-6) to evaluate the reliability of matches belonging to true ancient pathogens (Materials and Methods) (Tables S11-S21). Only species with a score ≥5 were classified as pathogens and genuinely ancient (Fig. 2C-E, Table S21).

Using this approach, we detected 13 pathogenic enteric, respiratory, and oral bacterial species with a high level of confidence (scores 5-6) in teeth and dental calculus samples from 29 individuals from the HSJN and in 4 teeth from *La Conchita*, corresponding to detection rates of 40% and 20%, respectively (Fig. 2, Tables S20-S21). Among the identified pathogens, the enteric class included *Salmonella enterica* (n=3), *Escherichia coli EAEC* (n=3), *Citrobacter freundii* (n=1) and *Enterococcus faecalis* (n=1). The respiratory bacteria included *Mycolicibacillus parakoreensis* (n=8), *Mycolicibacterium fortuitum* (n=1), *Streptococcus pneumoniae* (n=2), *Streptococcus pyogenes* (n=2), and *Tsukamurella pulmonis* (n=1) (Figure 2). Lastly, “Red Complex” bacteria *Tannerella forsythia* (in 9 teeth and 4 dental calculus), *Porphyromonas gingivalis* (in 8 teeth and 5 dental calculus), and *Treponema denticola* (in 4 teeth and 2 dental calculus), were identified along with oral pathogen *Agreggabacter actinomycetecomitans* (in one tooth). These 13 pathogens were all identified within the top 5 most abundant species across all individuals by the Kraken2 software (Fig. S24). Their colonial enrichment was statistically validated (FDR <0.05) using edgeR (27) differential abundance testing with glmQLFTest across pre-contact, and modern datasets (Materials and Methods) (Fig. S25). No pathogens were detected in any of the five bone samples, all belonging to *La Conchita* individuals, consistent with previous findings of teeth preserving better ancient pathogen DNA than bone (28,29).

We observed a differential distribution of the type of pathogens identified (i.e., enteric, respiratory or oral) between host genetic ancestry groups (Fig. 2D-E, Table S17-S18). Among the 33 individuals with high-confidence pathogen detections (score ≧5, Table S20-S21), 26 (76.5%) had >90% Indigenous genetic ancestry (Fig. 2E, Table S17-S18), involving all detected bacterial species, with the exception of oral pathogen *A. actinomycetemcomitans,* which was only identified in an individual with predominantly African genetic ancestry (041-H302). The one individual with >90% European ancestry (022-H239) only carried *P. gingivalis*, while four admixed individuals (004-H139, 009-H160, 017-H226, and 085-H443) displayed the three Red Complex bacteria (*P. gingivalis*, *T. denticola*, *T. forsythia*). Notably, the one individual with >90% African ancestry (041-H302) presented the highest number of pathogens (Fig. 2C), comprising a coinfection with enteric, respiratory, and oral bacteria (*S. enterica* Paratyphi C, *M. fortuitum*, *P. gingivalis*, *T. forsythia*, and *A. actinomycetemcomitans*) (Fig. 2A-F, Table S20-S21). Lastly, the two individuals with unassigned ancestry only presented oral pathogens (*T. forsythia* in CO-20, and *T. forsythia* alongside *T. denticola* in CO-09).

Enteric and respiratory pathogens were only found in 16 individuals with >90% Indigenous and the one >90% African genetic ancestry individual (Fig. 2). Contrastingly, European and admixed ancestry individuals showed no evidence of these infections (Fig. 2). Oral pathogens were widely distributed across all ancestry groups. This trend could suggest differential exposure or susceptibility to systemic bacterial diseases during the colonial period, potentially reflecting social inequalities in living conditions and limited access to a nutritious diet, particularly affecting the marginalized Indigenous and African individuals. However, the reduced representation of individuals with genetic ancestries other than Indigenous, with only one majorly African and one majorly European individual, limits the power to make robust inferences. Pathogen distribution across osteological age categories did not reach formal statistical significance (Table S22).

### A custom whole-genome capture-enrichment protocol yields high-coverage ancient bacterial genomes

To overcome the low endogenous bacterial DNA content and recover informative amounts of genomic data for phylogenetic analysis, we developed an in-house whole-genome in-solution capture (WISC) protocol adapted from (30,31) and optimized it for bacterial genomes (Materials and Methods). We applied this custom enrichment approach to target the genomes of *S. pyogenes*, *S. pneumoniae*, *S. enterica*, and *C. freundii* across seven libraries. These species were prioritized due to their systemic invasiveness, severe historical impact, and because their described clinical manifestations closely align with epidemic and acute illness descriptions documented in historical primary sources such as the Florentine Codex (Fig. S26-S29). The protocol yielded substantial enrichment folds ranging from 5.88× up to 163.90× (Table S23), which drastically reduced the sequencing costs needed to obtain high-coverage genomes. Subsequent deeper sequencing of captured (n=7) and shotgun (n=12) libraries for these species generated ancient genomes with up to 38.12× coverage, including *S. pyogenes* (025-H259: 8.76×, Fig. S30), *S. pneumoniae* (E199: 5.48×, Fig. S31), *C. freundii* (029-H263: 8.20×, Fig. S32), and *S. enterica* (021-H238: 7.67× and 091-H337bis: 38.12×, Fig. S33-34) (Table S24), which rendered them suitable for robust phylogeographic analyses (Table S25). Assemblies combining both pre- and post-enrichment libraries displayed features consistent with the ancient pathogen authentication criteria established in the field (32) (Figs. S30-S44) and were used for the following analyses.

### Diverse origins and pathogenic potential of colonial strains of *Salmonella enterica*

The identification of pathogens involved in enteric diseases is relevant considering a previous report linking *S. enterica* Paratyphi C to the *Cocoliztli* outbreak of 1576 in Teposcolula Yucundaá in southern Mexico (10). We identified aDNA from this pathogen in 3 individuals from the HSJN (021-H238, 041-H302, and 091-H337bis), along with other enteric bacteria, including *Citrobacter freundii* (029-H263), *E. coli* EAEC (026-H260, 029-H263, and 078-H400), and *Enterococcus faecalis* (052-H326). We selected *S. enterica* and *C. freundii* for enrichment and higher-depth sequencing to perform phylogenetic analyses, as well as to evaluate the presence and absence of *Salmonella* pathogenicity islands (SPIs) and plasmids in *S. enterica*, along with virulence and antimicrobial resistance (AMR) genes in *C. freundii*. Although we identified a complete virulence and AMR repertoire in the colonial *C. freundii* genome (Tables S26-S29, Fig. S45), its position in a Maximum-Likelihood (ML) phylogenetic tree (Fig. S46, Materials and Methods), being basal to globally distributed genomes from both commensal and pathogenic states, hinders a robust inference regarding its origin and role in disease during the colonial period.

For *S. enterica* Paratyphi C, we built a ML phylogeny with 329 genomes: 21 ancient, 306 modern, and 091-H337bis and 021-H238 (Materials and Methods, Table S25 and S30). The *S. enterica* from 021-H238, belonging to an Indigenous young adult woman from the HSJN (Table S1), is closest in the phylogeny to a genome from COY5, a previously reported individual from *La Conchita* (11) and, together with two *Teposcolula Yucundaá* (Tepos) individuals (10), form a monophyletic clade (Fig. 3A). Crucially, this topology demonstrates that this bacterial lineage was not restricted to the 16th-century *Cocoliztli* outbreak in Teposcolula, Oaxaca (∼300 km away), but was also actively circulating in the Basin of Mexico across both epidemic (HSJN) and non-outbreak urban (*La Conchita*) settings (11). An analysis of the presence of *Salmonella* Pathogenicity Island (SPI, Fig. 3B) revealed that this clade retains SPI-7, a key virulence locus and plasmid pSPCV, confirming that the Paratyphi C-like lineage circulating in colonial Mexico City maintained its full pathogenic potential (Table S31-S33). By contrast, the *S. enterica* from 091-H337bis, an Indigenous young adult male from the Hospital, forms a clade with MUR019, from a 6,500-year-old hunter-gatherer from western Russia (Fig. 3A). These belong to a clade of non-typhoidal serovars lacking both SPI-7 and plasmid pSPCV (Fig. 3B). Together, these findings indicate that *Salmonella* infections were not limited to Paratyphi C, but also included at least a non-typhoidal Eurasian lineage that co-circulated in colonial Mexico City with differing pathogenic potentials.

**Fig. 3.**
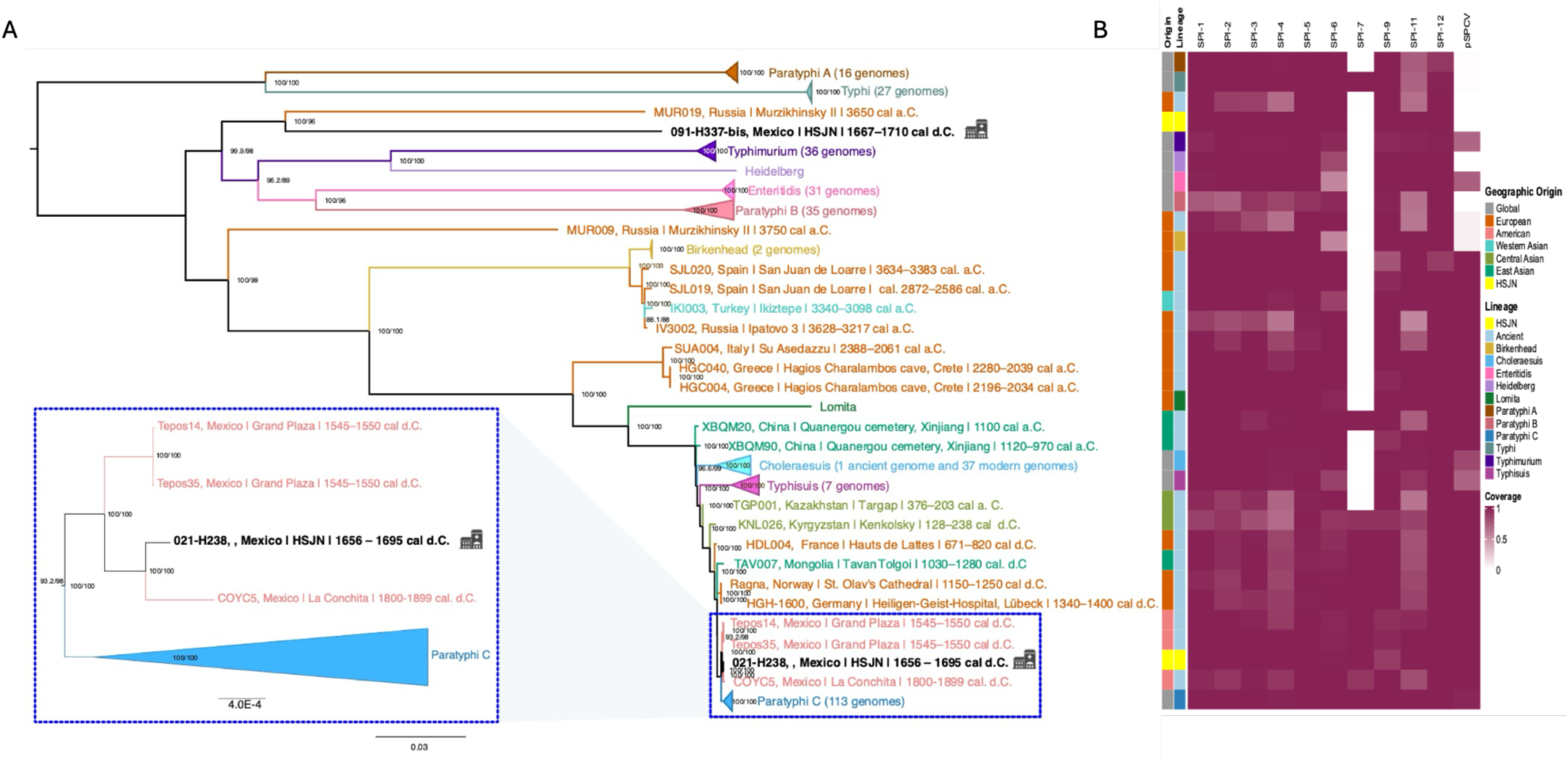
Phylogeny and gene presence/absence of *Salmonella enterica*. **(A)** Maximum-likelihood phylogenetic (ML) tree of *Salmonella enterica* genomes, highlighting the novel historical genomes recovered from the HSJN highlighted in bold. (**B) Absence and presence heatmap of *Salmonella* Pathogenicity Islands (SPIs and plasmid).** SPI-1 to SPI-7, SPI-9, SPI-11, SPI-12 and pSPCV) across the ancient and modern lineages aligned with the phylogeny in Panel A.

### Respiratory pathogens: Streptococcus pyogenes and Streptococcus pneumoniae

Respiratory disease symptoms in Indigenous peoples such as sore throat, cough, fever, and catarrh were routinely described in the accounts by local Spanish officials to the Spanish Crown (*Relaciones Geográficas)* (33–35) as well as in codices during the colonial period (5) (Fig. S26-S29). In this sense, the identification of several individuals with likely infections by respiratory pathogens warranted further investigation. We focused on *S. pyogenes* (found in 025-H259 and 077-H390) and *S. pneumoniae* (found in E199 and 055-H331) to carry out ML phylogenetic and virulence and ARM gene presence/absence analyses.

For *S. pyogenes*, we integrated modern genomes representing major global lineages based on M protein gene (*emm*) typing (Table S34). The ancient genome recovered from sample 025-H259 (a young adult male radiocarbon-dated to 1652–1693 cal AD, Table S1) branches basally to a clade comprising the modern EMM18-ST42 lineage (characteristic of Europe and North America) and the EMM18-ST1087 lineage (present in North America) (Fig. 4A). While it is not possible from this phylogeny alone to discern whether this lineage was already present in North America prior to European contact or introduced during the colonial period, inferences regarding its pathogenic potential can be drawn, as lineages EMM18-ST42 and EMM18-ST1087 are implicated in rheumatic fever and life-threatening invasive Group A Streptococcal disease (iGAS) (36) (Table S34). Although *S. pyogenes* was previously reported in pre-contact South America (37), our colonial genome (025-H259) clusters within the diversity of modern reference lineages rather than with the ancient Bolivian genome (Fig. S47). Notably, the ancient 025-H259 genome with Indigenous ancestry carries a complete repertoire of pathogenicity genes: the hyaluronic acid capsule operon (*hasABC*), exotoxins and superantigens (*slo*, *sagA*, *speB*, *smeZ*), immune evasion factors (*hylA*, *scpA/scpB*, *mac/ideS*), mitogenic factors (*mf3*, *mf/spd*), and adhesins (*fbp54*, *lmb*), all exhibiting high normalized coverage (93–100%) and sequence identity (98–99%) (Fig. 4B, Table S35-S37) (38). Additionally, we detected the macrolide resistance gene *mef(E)* (39), indicating that antimicrobial tolerance mechanisms were already present in this 17th-century strain.

**Fig. 4.**
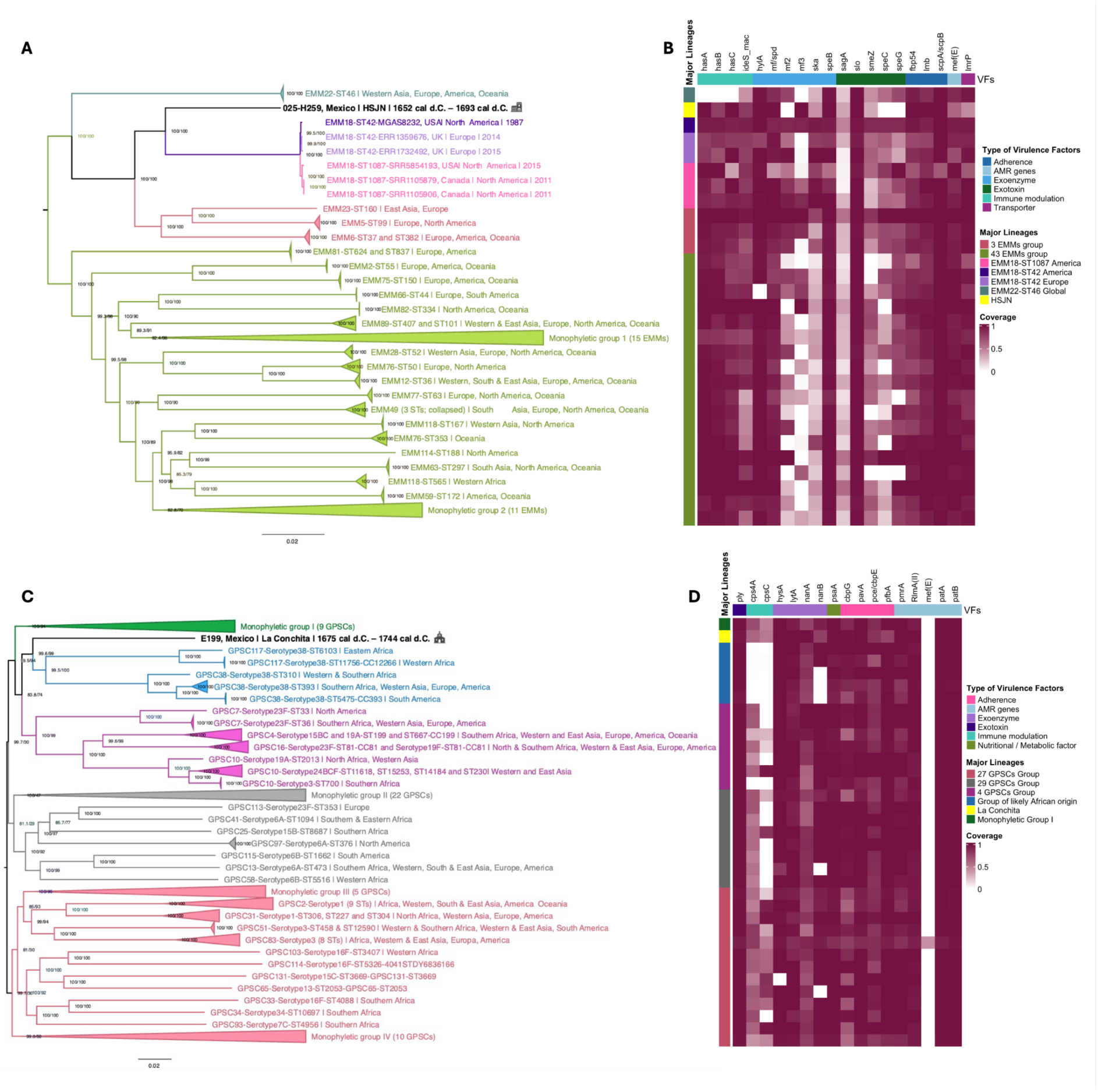
Phylogeny and gene presence/absence of respiratory pathogens. **(A)** Phylogeny of *Streptococcus pyogenes*. ML phylogenetic tree of *S. pyogenes* genomes, highlighting the ancient genome recovered from the HSJN highlighted in bold. **(B) Absence and presence heatmap of *S. pyogenes*.** Heatmap displaying the presence, absence, and normalized genomic coverage of specific virulence factors across the *S. pyogenes* isolates aligned with the phylogeny in Panel A. **(C) Phylogeny of *S. pneumoniae*.** ML phylogenetic reconstruction of *S. pneumoniae* including the ancient individual from *La Conchita* (E199, dated, highlighted in yellow) contextualized within a comprehensive dataset of modern genomes. **(D) Virulence factor profile of *S. pneumoniae*.** Heatmap displaying the presence, absence, and genomic coverage of specific virulence factors across the *S. pneumoniae* isolates aligned with the phylogeny in Panel C.

To our knowledge, the genome of *S. pneumoniae* recovered from sample E199 (radiocarbon-dated to 1675–1744 cal AD) represents the only ancient genome of this species reported to date (Fig. S48). A ML phylogeny including globally distributed strains (Table S38) shows that E199 branches as sister to a clade composed of Global Pneumococcal Sequence Clusters (GPSC) 117 and 38—two lineages comprising genomes recovered predominantly from African patients (Fig. 4C). While GPSC117 is found exclusively in Africa, GPSC38 exhibits an African basal genome from which globally distributed strains branch out, suggesting a potential African origin for GPSC38 as well, and pointing to a shared evolutionary history linked to the African continent for this broader clade. Remarkably, autosomal genetic analyses confirm that individual E199 was a female individual of exclusively Indigenous genetic ancestry, revealing a discordance between the host’s genetic ancestry and the pathogen’s evolutionary origin. This finding provides genomic evidence supporting the transoceanic introduction of pathogens via colonial trade routes and their subsequent transmission into the local Indigenous population. Our results demonstrate that these introductions were not restricted to viral agents such as HBV and B19V (13,15), but also included medically important bacterial pathogens. Furthermore, E199 displays a broad suite of virulence factors and ARM genes (Fig. 4D, Tables S39-S41), including capsular biosynthesis genes (*cps4A*, *cpsC*), core toxins (*ply*, *lytA*), neuraminidases (*nanA*, *nanB*), hyaluronidase (*hysA*), choline-binding proteins (*cbpG*, *pce/cbpE*), fibronectin-binding proteins (*pavA*, *pfbA*), and the manganese-binding adhesin *psaA* (40) (Fig. 4B, Table S39-S41). While capsular biosynthesis genes *cpsC* and *cps4A* were identified in E199 using our reference genome (Table S24), their absence in the modern GPSC117 and GPSC38 alignments could reflect sequence divergence or serotype variation within the hypervariable *cps* locus (41). This potential structural divergence could also imply that E199 carried a distinct capsular serotype with a different pathogenic or invasiveness potential relative to its modern relatives. We also detected the fluororquinolone resistance-associated genes *pmrA*, *patA*, and *patB* (Fig. 4D), suggesting these efflux transport mechanisms were already present prior to modern synthetic antibiotic deployment.

### Oral pathogens: Tannerella forsythia, Porphyromonas gingivalis and Treponema denticola

*T. forsythia* is known to act in synergy in periodontal disease with *Porphyromonas gingivalis* and *Treponema denticola* forming the “Red Complex” (42). Previous studies of *T. forsythia* in pre-Hispanic and colonial individuals from the Americas, have shown the existence of distinct phylogenetic clades for the pre-Hispanic and modern strains, proposing a possible strain replacement following European colonization (17,43,44) or even the existence of a different *Tannerella* species in pre-Hispanic individuals (45). We identified the bacteria species at different extents in both teeth (n=14) and dental calculus (n=6) samples from individuals from the two colonial sites (Fig. 2C), allowing us to evaluate the strain dynamics of the other two Red Complex species. For the three bacteria, the ML trees were built using available genomes with >3x depth of coverage, while phylogenetic placement (46) was used to place lower-depth genomes on them (Table S24) (Materials and Methods). This allowed us to include 5 partial genomes of *T. denticola*, three of *P. gingivalis*, and two of *T. forsythia* from this study (Table S42) onto phylogenetic trees (Tables S43-S45).

All species show well-supported monophyletic lineages composed exclusively of pre-Hispanic American genomes (Fig. 5A-C) consistent with the existence of endemic strains circulating in the Americas prior to European contact. For *T. forsythia*, colonial genomes from this species recovered from two hosts from the HSJN with Indigenous ancestry (106-H158c and 110-H420c) and one with African ancestry (041-H302) cluster closely with an ancient African strain Abusir1519c (47), positioned basally to a global monophyletic clade with widespread spatiotemporal distribution (Fig. 5A). In addition, colonial strains from a host without assigned ancestry (CO-20) from *La Conchita* and an admixed individual from the HSJN (017-H226) are nested further downstream in the tree and intercalating with predominantly 17th-century Oceanian strains (Fig. 5A). Similarly, for *Treponema denticola* (Fig. 5B), the phylogenetic topology reveals pronounced dispersion of colonial strains rather than a uniform replacement by a single lineage. Three colonial genomes from HSJN hosts with Indigenous ancestry (108-H330c, 110-H410c and 106-H158c) are positioned downstream of the ancient 2000-year-old African genome Abusir1519c (47), a 200-years-old European genome CS02 (48), and ANN003, a 315-years-old Oceanian genome (49). Furthermore, individual H402, of Indigenous genetic ancestry carried *T. denticola* in both teeth (099-H402) and dental calculus (109-H402c) and their respective genomes were placed nested in a more derived clade with modern USA sequences (ATCC 35405, ATCC 33521 and ATCC 35404), except for Abusir1519c from a 4000-year-old Egyptian mummy (47),(47) along with the genome CO-09, from a host of *La Conchita* with unassigned nuclear ancestry but carrying an African mtDNA (Fig. 2B, Table S6).

**Fig. 5.**
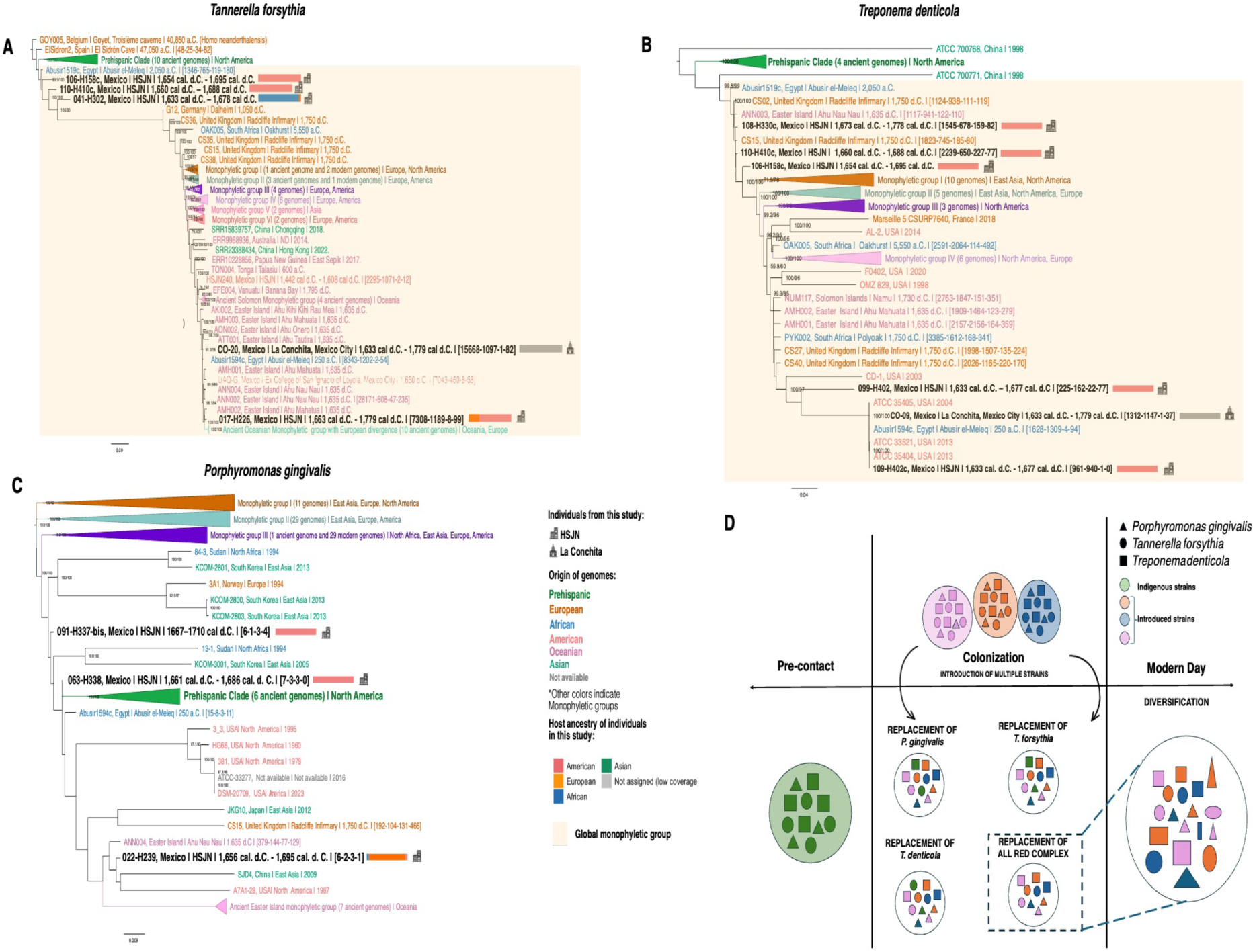
Phylogenomic analysis of oral pathogens from ancient individuals of HSJN and *La Conchita*. Maximum-likelihood (ML) phylogenies of ancient and modern genomes for three oral bacterial species: (**A**) *Tannerella forsythia*, (**B**) *Treponema denticola*, and © *Porphyromonas gingivalis*. Genomes with coverage ≥3× were used to reconstruct ML topologies, whereas lower-coverage genomes (<3×) were placed onto the phylogenies (indicated with dashed branches) using PathPhynder (46). **(D)** Schematic illustration of the inferred global strain dynamics across Pre-contact, Colonization, and Modern-Day periods for the red complex species of lineages from different origins (Indigenous and introduced).

Finally, *For P. gingivalis*, the ML tree shows a monophyletic clade composed exclusively of six pre-Hispanic *P. gingivalis* genomes (17,44), while the three colonial genomes from this study that were placed (091-H337, 063-H338 and 022-H239) show a widespread distribution across the tree (Fig. 5C, Table S45). In contrast to *T. forsythia* and *T. denticola*, that show a well-defined monophyletic group post-contact, the pre-Hispanic clade of *P. gingivalis* is positioned between several monophyletic groups without clear geographical or temporal structure, as previously described (45). Of the three colonial genomes in this phylogeny, 063-H338 is the closest genome to the pre-Hispanic clade, 091-H337 diverges earlier, and 022-H239 is nested inside a sister clade with ancient and modern genomes from Oceania, Asia, Europe, and the USA. Despite not having a clear phylogeographic structure, the *P. gingivalis* phylogeny is consistent with a scenario similar to that of *T. forsythia and T. denticola*, where there is a lack of continuity of pre-Hispanic strains into the colonial period (Fig. 5D).

## Discussion

The colonial period transformed the epidemiological landscape of the Americas through one of the largest demographic and ecological disruptions recent in human history. European colonization, the forced transatlantic movement of millions of Africans, and the displacement of Indigenous populations created unprecedented conditions for the exchange of both human and microbial diversity. While historical documents describe devastating epidemics throughout the sixteenth to eighteenth centuries, direct genomic evidence connecting host ancestry, pathogen diversity, and microbial evolution has remained scarce. By jointly reconstructing human and bacterial genomes from two contemporaneous colonial contexts in Mexico City, we show a diverse array of circulating bacterial pathogens stratified by host genetic ancestry. Moreover, we identified with confidence new instances of pathogen introductions from outside the Americas in this period, namely for *S. pneumoniae*, *T. denticola*, and *P. gingivalis.* Our data also support previous hypotheses that *S. enterica* Paratyphi C and *T. forsythia* were introduced during colonization (10,11,17) and reveal co-circulation of typhoidal and non-typhoidal *S. enterica*.

Our host genomic analyses reveal the emergence of a genetically diverse colonial population, reflecting the demographic complexity already documented historically for New Spain (50). The impact of infectious diseases, however, was not randomly distributed across ancestry groups, with reports highlighting the disproportionate impact on Indigenous peoples (51). Our findings align with these reports and show that individuals with predominantly Indigenous American ancestry carried enteric, respiratory and oral bacterial pathogens, whereas for individuals of European or admixed ancestry only oral pathogens were detected. Moreover, the only individual with predominately African genetic ancestry (>90% in ADMIXTURE analysis) in our study displayed the highest burden of detected pathogens. It is important to note that genetic ancestry should not be interpreted as a direct indicator of social identity, socioeconomic status, or biological susceptibility. Rather, integrating genetic ancestry with archaeological context and historical evidence allows us to explore how colonial systems of social differentiation relate to vulnerability and mortality (52).

Although our study design does not allow us to establish the biological susceptibility to pathogens, these observations are consistent with documentary evidence describing profound inequalities in nutrition, housing and sanitation, as well as exploitation imposed by colonial powers with the Indigenous and enslaved Africans being the most marginalized and oppressed (50). Ancient DNA therefore provides genetic evidence that structural inequalities are manifested in the differential burden of infectious diseases that disproportionately affect marginalized communities.

A limitation of our study is that the sample size remains constrained for capturing the full spectrum of genetic ancestries in colonial Mexico. This largely reflects our targeted sampling of sites strongly linked to Indigenous populations. Expanding cohorts with non-admixed European or African ancestries remains challenging due to differential burial practices, preservation limits, and historical gaps in cemetery records. Future work incorporating broader skeletal collections will be critical to further test the ancestry-stratified patterns observed here.

To further explore the potential impact on health and origin of the identified pathogens, we obtained partial and complete ancient genomes. This was facilitated by the implementation of a custom in-house whole-genome in-solution capture (WISC) protocol, which yielded substantial enrichment folds (up to 163.90×) across targeted bacterial pathogens. The phylogenetic and gene content analyses of the retrieved genomes from enteric, respiratory and oral pathogens allowed us to shed light onto diverse aspects of their origin and pathogenic potential.

The analysis of the identified *S. enterica* genomes revealed the co-circulation of typhoidal (individual 021-H239) and non-typhoidal (individual 091-H337bis) *S. enterica* lineages during the colonial period (Fig. 3). Genomic profiling confirmed that 021-H239 retained the full suite of Paratyphi C-associated pathogenicity islands and the specific virulence plasmid, whereas 091-H337bis lacked this plasmid, consistent with its placement within the non-typhoidal clade. This co-occurrence extends previous evidence focused solely on the Paratyphi C lineage associated with the sixteenth-century *Cocoliztli* epidemic (10), and suggests that the colonial environment allowed distinct serovars with different mobile genetic element profiles to co-exist, creating potential opportunities for horizontal gene exchange and virulence evolution and antimicrobial resistance (53). Within the Paratyphi C lineage, the grouping of the non-epidemic genome COY5 (11) and the non-*Cocoliztli* epidemic genome 021-H238 from the HSJN in the same monophyletic clade as the *Cocoliztli*-associated genome expands the temporal, geographical, and archaeological coverage of this lineage.

Regarding respiratory pathogens, the colonial *S. pneumoniae* genome (in individual E199) is closest in a phylogenetic tree to lineages currently distributed in Africa, specifically basal to GPSC117 and GPSC38 (Fig. 5A), which contrasts with the host having Indigenous autosomal genetic ancestry (Fig. 2F, Table S17). While present-day geographic distributions must be interpreted cautiously when inferring historic phylogeography, our findings add paleogenomic evidence for the introduction of this respiratory pathogen from Africa into New Spain, likely mediated by the transatlantic slave trade, and their subsequent distribution into local Indigenous populations, as previously documented for viral pathogens (13,15). We could not assign a possible continental origin for *S. pyogenes* due to the cosmopolitan and heterogeneous distribution of modern lineages in its phylogenetic tree. Nonetheless, the gene content analysis of the colonial genome (individual 025-H259) (Supplementary table S37) and its phylogenetic proximity to the EMM18-ST42 and EMM18-ST1087 clades (Fig. 4A), are consistent with this colonial genome having the genetic potential to cause life-threatening infections with symptoms resembling those recorded in colonial archival documents and codices (38,54). Further work identifying more ancient genomes would help a better understanding of its possible origins.

The oral pathogen genomes recovered here expand on a previous hypothesis that *T. forsythia* pre-Hispanic genomes were replaced following European colonization (17,44), demonstrating a similar displacement pattern across all three members of the Red Complex (*T. forsythia*, *T. denticola*, and *P. gingivalis*). Specifically, while *T. forsythia* and *T. denticola* form distinct non-pre-Hispanic spatiotemporally diverse monophyletic groups (highlighted in yellow Fig. 5A-5B), *P. gingivalis* exhibits a more heterogeneous pattern (Fig. 5C), lacking a single non-pre-Hispanic clade and instead displaying multiple lineages distributed across the phylogeny alongside the endemic pre-Hispanic clade. These trajectories suggest that members of the same microbial complex, although acting synergistically during periodontal disease (55), likely underwent distinct replacement dynamics following colonization (Fig. 5D). This suggests that host admixture and pathogen introductions could have displaced endemic pre-contact strains with introduced global variants across the oral microbiome. A recent study suggests that the pre-Hispanic *T. forsythia* could be, in fact, a different species, c. *T. abscondita* (45). This plausible scenario does not preclude our observation of a clear replacement following European contact; it would imply an interesting case of pathogen species replacement in the formation of the Red Complex following colonization worthy of further exploration. Additional characterization of pre-Hispanic and colonial individuals harboring the three bacteria will yield valuable insights into how admixture shaped the evolutionary trajectories, pathogenicity, and synergistic interactions of these pathogens.

Finally, our study illustrates the value of integrating host genomics with metagenomic reconstruction of multiple pathogens from the same archaeological individuals. Rather than focusing on a single epidemic agent, this approach captures the complexity of historical infectious diseases and provides insights into how migration, ancestry, social inequality imposed by colonial rule, and microbial evolution interacted during one of the most consequential demographic transitions in human history. The colonial exchange reshaped not only human genetic diversity but also microbial populations, producing a mosaic of pathogen introductions, persistence, and lineage replacement. Overall, our findings offer an evolutionary framework for assessing the biological impact of colonization and suggest that large-scale human migrations and the adverse conditions imposed by colonial structural violence shaped the evolution of infectious diseases and contributed to the emergence of health disparities that persist today.

## Acknowledgments

We greatly acknowledge the IT support of L. A. Aguilar Bautista, and A. de León Cuevas, A. Ávalos Fernández from Laboratorio Nacional de Visualización Científica Avanzada (LAVIS UNAM). We thank J. S. García Sotelo, C. U. Díaz, C. Molina and José Luis Téllez from LIIGH-UNAM for technical support during the project and L. Hernández from ENAH for assistance during sampling and teeth replica construction. We thank the Consejo de Arqueología of the Instituto Nacional de Antropología e Historia (INAH) for granting the permits and authorization to sample and analyze the archaeological human remains. We acknowledge Sergio Martínez, Arcadio Huerta and Carlos Valencia for the technical support with the Radiocarbon dating.

We thank constructive feedback from S. Herrera Paredes during the initial steps of the project. DeepSeek was used for language and text flow refinement: authors take full responsibility for the content of the manuscript.

## Author contributions

M.C.A.-A. and L.C.-O. conceived and designed the study with input from E.H.S and F.J. M.C.A.-A, E.H.S, and F.J supervised and directed most experimental and analytical aspects of the research. L.C.-O. carried out all experimental work with advice from M.B.-L., V.V.-I., and M.S.-V and help from E.G.-M. and A.C. L.C.O. carried out most bioinformatics analysis with input from I.D.P., X.R.-R., M.J.-S, M. E.-B, M.A.F.-V, and W.N.-O. J.K.W. J.G.-V, and L.M.-M. provided bioarcheological and historical context of the HSJN collection and helped with interpretation of results from that site. J.G.-V., M.M.-C., and A.M-M. provided the bioarcheological and historical context of the “La Conchita” collection and helped with interpretation of results from that site. C.S. and M.R.-C. carried out the Radiocarbon dating at LEMA-UNAM. M.C.A.-A. E.H.S and F.J. M.C.A.-A, E.H.S and F.J. secured funding for the study. D.B.-M., provided additional funding for sequencing and reagents needed for this project and gave feedback on analyses. L.C.O. and M.C.A.-A wrote and edited the manuscript with input from all authors.

## Data, code, and materials availability

Data are available from the European Nucleotide Archive under project accession PRJEB128668.

## Supplementary Materials

Materials and Methods

Supplementary Text

