## Supplementary Text and Figures for "Paleogenomic evidence of bacterial pathogen infections in Mexico following European Colonization": Copia de Paleogenomic evidence of the diversity of enteric, respiratory, and oral pathogen introductions to Mexico following European Conquest - for modified(3).pdf

*Correspondence to: ehuertas@tcd.ie, fjay@lisn.fr and mavila@liigh.unam.mx

#### The PDF file includes:

Materials and Methods
Supplementary Text
Figs. S1 to S48
Tables S1 to S45
References

### Materials and Methods

#### Sample provenance and archaeological context

Sampling and processing of archaeological human remains in this study were conducted following approval by the Archaeology Council of Mexico’s *Instituto Nacional de Antropología e Historia* (INAH) under permit numbers 401.1S.3-2025/1955 and 401.1S.3-2026/2217.

##### a. *Hospital San José de los Naturales*

Seventy five dental pieces and seven dental calculus were sampled from the skeletal collection of the *Hospital Real San José de los Naturales* (HSJN). This colonial hospital was established in 1531 in present-day historic downtown Mexico City and was the first royally-sponsored hospital in the Americas specifically designated to care for the Indigenous (“*Naturales*”) population. Between 1991 and 1994, during the archaeological salvage operations during Mexico City’s line 8 subway construction, archaeologists uncovered the architectural remains of the hospital alongside an extensive burial context (1,2). This site contained over 600 individuals, including articulated skeletons and isolated crania, many of whom were deposited in mass graves likely associated with 16th-century colonial epidemics (3). The skeletal collection is currently housed at the Postgraduate Osteology Laboratory of the Escuela Nacional de Antropología e Historia (ENAH) in Mexico City. Some individuals from the collection have been previously studied using ancient DNA (4–6). The 75 individuals sampled for this study have not been reported previously in a paleogenomics study.

##### b. *Templo de la Inmaculada Concepción “La Conchita”*

In this study, we included a total of 20 individuals from *La Conchita*: 15 newly sequenced individuals and 5 previously published individuals from (4). The site of *La Conchita* is located in the Coyoacán district, south of Mexico City—a region with continuous human occupation spanning from the Preclassic period to the present (7). In the 16th century, Hernán Cortés ordered the construction of a chapel in the Indigenous neighborhood of the Immaculate Conception, establishing one of the earliest centers for evangelization in the Basin of Mexico.

As was common practice, pre-Hispanic structures served as foundations for early colonial buildings; the Temple of the Immaculate Conception, locally known as "*La Conchita*", was erected directly over the remains of a Late Postclassic Tepanec settlement (1350–1521 AD) (7). Initially constructed using perishable materials such as wood, adobe, and mud, the temple was rebuilt in 1755 in a Baroque style, adding buttresses, towers, a vaulted dome, and a choir (7). In 2010, the temple was closed due to severe structural instability and differential sinking. During the 2012 subsoil underpinning and restoration efforts, an archaeological inspection revealed that engineering works threatened stratified subterranean remains (7). The skeletal collection of this site is currently housed at the Postgraduate Osteology Laboratory of the Escuela Nacional de Antropología e Historia (ENAH) in Mexico City.

#### Sampling criteria

A total of 90 skeletal elements, primarily molars and premolars, were selected for this study from archaeological collections curated by the National School of Anthropology and History (ENAH), Mexico City, Mexico. Sampling of dental pieces was documented following strict criteria to preserve the integrity of the archaeological remains: 1) the selected tooth required the presence of the corresponding contralateral piece; 2) the tooth should exhibit no or minimal fractures; and 3) the extraction procedure should not compromise the integrity of the maxilla or mandible. Preference was given to well-preserved molars without fissures. When this criterion could not be met, an intact premolar was selected; if all premolars presented fissures, the molar with the least fissuring was chosen (**Table S1**). For individuals from the *La Conchita* site, when tooth sampling was not feasible, other bone elements with good macroscopic preservation were collected (**Table S1**). All samples were weighted and photographed. For the HSJN site, replicas of the dental pieces were made using molding putty, while for *La Conchita*, plaster replicas were produced.

#### Ancient DNA Extraction, Library Construction and Sequencing

DNA extraction and library construction (prior to amplification) were performed under strict ancient DNA protocols in the Paleogenomics Laboratory at the International Laboratory for Human Genome Research, National Autonomous University of Mexico (LIIGH-UNAM), Mexico. This laboratory is a controlled-access clean facility spatially separated from areas where modern DNA is handled to prevent contamination.

The surface of each tooth or bone piece was cleaned with a 10% sodium hypochlorite solution, followed by 70% ethanol, and then UV irradiated (256 nm) for 1.5 min on each side using a UVP CL-1000 crosslinker. For dental pieces, a Dremel tool was used to perform a transverse cut between the crown and the root at the cementoenamel junction. Approximately 100-200 mg of inner tissue was collected for DNA extraction. To obtain bone powder, the roots were covered with aluminum foil and manually fractured with a hammer. DNA extraction was performed for both powder and dental calculus samples following the protocols in (8,9), with slight modifications described in (4,10). A negative extraction control was included in each batch of extractions to monitor for potential modern DNA contamination.

Double-stranded DNA (dsDNA) Illumina libraries were prepared using a blunt-end ligation method (11) with the following modifications: DNA was blunt-ended in a 50 μL reaction containing 25 μL of DNA extract. For the purification step, centrifugation speeds were lowered to 500 × g for the PB binding buffer/sample mixture and 3,000 × g for the PE wash step. DNA was eluted in 25 μL of the EB buffer. Ligation was carried out in a 50 μL reaction with the Quick Ligation Kit (NEB, M2200) and incubated at 25 °C for 15 min. After ligation, purification was carried out using the same columns as described by (12), along with the fill-in step.

The number of amplification cycles for library amplification and indexing was determined based on the cycle threshold (Ct) value obtained for each library by quantitative real-time PCR (qPCR), with two additional cycles added to the corresponding Ct value. qPCR was performed on a StepOnePlus Real-Time PCR System (Applied Biosystems) using KAPA SYBR FAST qPCR Master Mix, following the manufacturer’s instructions. Each reaction contained 1 μL of library template. An additional extension step at 72 °C for 20 s was incorporated into the qPCR amplification program. The resulting number of cycles provided sufficient library yield while minimizing the risk of overamplification and associated amplification biases.

Libraries were then amplified and indexed in a 30 μL PCR reaction composed of 12 μL of DNA library, 15 μL of Phusion U Hot Start Master Mix (F533, Thermo Scientific™), and 1.5 μL of each indexing forward and reverse primer (10 μM). PCR amplification was conducted under the following conditions: initial denaturation and enzyme activation at 98 °C for 1 min, followed by the number of cycles determined by qPCR of denaturation at 98 °C for 10 s, primer annealing at 63 °C for 20 s, and extension at 72 °C for 40 s, with a final extension at 72 °C for 5 min.

After amplification, PCR products were purified with 1.2× SPRIselect beads (Beckman Coulter), following the manufacturer's instructions. Libraries were eluted in 32 μL of EB buffer.

Library concentrations were measured with the Qubit dsDNA High Sensitivity Assay (Invitrogen™), and fragment size distributions were evaluated on an Agilent 2100 Bioanalyzer using a High Sensitivity DNA chip.

Libraries were indexed with double 7 nucleotides (nt) barcodes. For *La Conchita*, we generated additional sequence data from five libraries built with single-end 6 nt barcodes generated as part of previous studies (4). Negative controls were included during library construction, as well as during the indexing PCR step. Library quantification and quality assessment were performed using a Bioanalyzer 2100 instrument. Sequencing was performed in paired-end mode on Illumina platforms across three different sequencing facilities. Libraries from the *La Conchita* site were sequenced at the *Instituto Nacional de Medicina Genómica* (INMEGEN, Mexico City, Mexico) on an Illumina NextSeq2000, and at Neurobiology Institute (INB-UNAM, Querétaro, Mexico) using an Illumina NextSeq550 platform. The HSJN’s libraries were sequenced at INMEGEN and a second sequencing round for the same individuals was carried out at the Fred Hutchinson Cancer Center (Seattle, USA) on an Illumina NovaSeq6000 platform.

#### Sequence Data Processing

Demultiplexed FASTQ raw reads were first processed using AdapterRemoval (13) for trimming Illumina adapter sequences and collapsing paired-end reads with an overlap of at least 11 base pairs (bp) (–trimns –trimqualities –qualitybase 33 –minlength 30 –collapse). Collapsed reads longer than 30 bp and with base quality above 33 were retained for downstream processing.

The retained reads were mapped to the human reference genome hg38. Mapping was performed using bwa 0.7.13 (14) with the *aln* algorithm, the seed disabled (-l 500) and keeping reads with mapping quality >30. Clonal duplicates were removed using SAMtools rmdup (15), and reads mapping to multiple locations in the genome (labels 'XT:A:R' and 'XA:Z') were eliminated. Reads were then realigned using GATK with RealignerTargetCreator and IndelRealigner (16).

To authenticate aDNA sequence data, mapDamage2 (17) was used to assess damage patterns and read length distributions using default parameters (Fig. S17). We also calculated endogenous DNA proportions after mapping, filtering and deduplication (**Table S4**). To filter out potential modern DNA contamination from some molecular sex and mtDNA haplogroups, we applied a filtering strategy based on post-mortem damage (PMD) patterns, which are characteristic of authentic ancient DNA. We used PMDtools (18) with variable stringency across analyses (**Tables S6, S8**), retaining reads at different PMD score thresholds for mitochondrial haplogroup assignment and molecular sex determination.

To mitigate the effects of post-mortem damage (deamination-derived mismatches) in downstream analyses, read ends were additionally trimmed using bamUtil (19). The number of bases to be trimmed were 9 each extreme based on the deamination patterns. This trimming was applied to all datasets used for population genetics analyses (PCA, ADMIXTURE).

#### Modern Human DNA Contamination Estimation

To estimate the level of present-day human contamination in the mitochondrial genome, we used the program Schmutzi (20), following the approach described in (10).

Nuclear contamination was estimated using hapCon (21), which infers contamination levels on the X chromosome in male individuals. BAM files aligned to the GRCh38 reference genome were lifted over to hg19 using CrossMap (22) to ensure compatibility with the hapCon reference panels, which are based on hg19. Subsequently, BAM files were converted to mpileup format with samtools mpileup (23). Contaminant allele frequencies were specified using the MXL population and target sites on the X chromosome for whole-genome sequencing were selected based on diversity from the 1000 Genomes Project. We additionally set the parameter --exclude None, overriding the default behavior in hapCon that excludes African haplotypes from the reference panel. Male individuals with contamination estimates exceeding

3% were excluded from downstream population genetic analyses (**Table S7**). These nuclear contamination estimates were compared with mitochondrial contamination estimates (**Table S6**) and female individuals were evaluated based on the latter.

#### Chromosomal Sex Assignment

Chromosomal sex was determined using *karyo_RxRy* (24), a tool designed for karyotypic sex inference and detection of sex chromosomal aneuploidies from ancient DNA data. This approach computes the proportion of reads mapping to the X chromosome (Rx) and the Y chromosome (Ry) relative to the sum of reads mapping to autosomes. Following the thresholds defined in the method, samples with Ry between 0.0019–0.0032 and Rx between 0.020–0.037 were assigned as XY, while those with Ry $\leq$ 0.0005 and Rx between 0.047–0.063 were assigned as XX. Aneuploidies were identified when Rx and Ry values deviated from these ranges; for example, Ry $\geq$ 0.0032 indicates XYY (**Table S8**). Samples with low coverage ($\leq$1000 reads on chromosome 1) were not assigned, and those with discordant patterns were classified as 'Contamination' or 'Consistent_with' following the standard error-based approach described in the script (24). For comparative purposes, we report sex chromosome karyotypes both before and after PMD-based filtering (**Table S8**), allowing us to evaluate the robustness of our sex assignments and identify potential cases where modern contamination might have influenced the results.

#### Mitochondrial haplogroups

For mitochondrial genome analysis, alignments to the rCRS were extracted into separate bam files using SAMtools (15). Mitochondrial haplogroups were assigned using HaploGrep3 (25) based on the consensus sequences generated with Schmutzi (20) from the trimmed and mapped mtDNA reads in sequences filtered with PMD tools (**Table S6**).

#### Y chromosome haplogroups

Y-chromosome haplogroups in male individuals were assigned using Yleaf (26) with the parameters -r 1 -q 30 -dh -p on the processed BAM files using the ISOGG 2019 nomenclature (**Table S7**).

#### Ancient Microbial DNA Screening

We carried out screening for ancient microbial DNA using a multi-step computational workflow combining taxonomic classification, virulence factor screening, competitive read mapping, and ancient DNA authentication. All analyses were performed at the individual level, meaning that each sample was processed independently through the entire pipeline.

Additionally, the genomes described in **Table S10** were downloaded and subjected to the same processing steps to remove adapters and human reads. To standardize the analysis, we performed subsampling of the non-human fraction for all individuals from HSJN and *La*

*Conchita*, as well as for the genomes in **Table S10**, downsampling them to match the non-human read count of individual with less reads (**Table S4**) using the program seqtk (27).

First, we extracted the non-human read fraction from each sample using SAMtools (15). Taxonomic classification was performed using Kraken2 (28,29) with the minimizer option against the PlusPFP 2023 database, (--minimum-hit-groups 3 --confidence 0.15) for taxonomic assignments (**Table S11**). Kraken2 reports were visualized and explored using Pavian (30) to obtain robust z-scores based on relative abundance for each taxonomic assignment (**Table S16**). Both DNA extraction and library indexing negative controls were included in the analysis (**Table S4**) to identify contaminant species (**Tables S12-S15**) using the R package decontam (31).

To prioritize the identification of human pathogens over environmental bacteria, we performed an additional analysis using the Virulence Factor Database (VFDB) (32). Non-human reads were mapped using bwa 0.7.13 with the aln algorithm (14), with a seed length of 16 (-l 16) and a maximum fraction of mismatches per read of 0.01 (-n 0.01). Post-mapping processing, including duplicate removal and filtering of multi-mapping reads, was performed following the same procedures described for the human genome analysis. Only reads with mapping quality > 37 were retained with SAMtools (15) against the VFDB2022 (fasta B) to detect species with virulence-associated genes. Species that were not human pathogens, environmental species previously reported as such in the literature, and contaminant species identified by decontam (31) (as described previously) were excluded from further analysis (**Table S12-S15**).

#### Bacterial pathogens identification

For each individual, candidate bacterial pathogens were defined as species that met three independent criteria: (i) presence in Kraken2 taxonomic assignments, (ii) detection in VFDB mapping, and (iii) identification as the species with the highest z-score within its genus in Pavian. If a species did not meet all of these criteria, it was discarded from further consideration. Species fulfilling all three conditions were considered potential pathogens and their analysis proceeded to the competitive mapping step.

For each individual and for each candidate pathogen, we performed competitive mapping against a multi-fasta reference containing all available whole genome data from species within the genus. The species and RefSeq assemblies included in each multi-fasta reference are listed in **Tables S17-S19**. Reads were mapped with bwa 0.7.13 with the aln algorithm (14) using the same alignment parameters described above. Post-mapping processing followed the identical pipeline used for the human genome analysis, retaining only reads with mapping quality > 37. For each candidate pathogen, we then verified whether the majority of mapped reads corresponded to the species initially detected. Only candidates for which the highest number of reads mapped to the originally identified species were retained for downstream analyses.

For the top candidate species, reads were mapped with bwa 0.7.13 with the aln algorithm (14) against the corresponding reference genome using the same alignment parameters described above. Authenticity of ancient DNA was validated using mapDamage2.0 (17) to assess characteristic deamination patterns and fragment length distributions on the filtered alignments. To further corroborate authenticity (Fig. S30-S44), we evaluated edit distance (number of mismatches per read) distributions and read evenness across the genome (33). Edit distance was extracted from the BAM files using the NM tag with the Rsamtools package in R (34), and visualized as bar plots. To assess evenness of coverage, the reference genome was divided into 500 tiles, and for each tile we computed the mean depth of coverage based on output from the samtools depth command. The resulting depth profile was plotted across the genome position. Additionally, we calculated the overall breadth of coverage as the proportion of the genome covered by at least one read.

Based on the combined evidence from taxonomic classification, virulence factor screening, competitive mapping, and ancient DNA authentication, we developed an integrative scoring system ranging from 0 to 6 to evaluate the confidence of pathogen identification for each individual. Scores were assigned as follows: 0, non-pathogen present; 1, pathogen identified by VFDB2022 mapping; 2, pathogen identified by VFDB and Kraken2; 3, pathogen identified by VFDB, Kraken2, and Pavian; 4, pathogen with ancient authentication; 5, genuine ancient pathogen with evenness; and 6, genuine ancient pathogen with high depth. Pathogens with a score of 5 or higher were classified as authentically ancient. The complete results of this multi-step screening, including final classifications and the scoring matrix for all candidate pathogens and individuals, are presented in **Table S20**.

#### Differential abundance of ancient pathogen detected across pre-contact, colonial, and modern periods

To determine whether specific pathogens identified as genuine ancient pathogens (based on our scoring criteria) differed in abundance across the pre-contact, colonial, and modern periods, we used the abundance estimates derived from the Kraken2 reports to compare these periods. First, the count matrix (taxa per sample) was extracted, and samples were verified to be correctly filtered, retaining only those with library sizes greater than zero. The filtered count matrix was used to create a DGEList object, which was then normalized using the edgeR package (35). To adjust for the experimental design, a design matrix was constructed based on the different historical periods, and contrasts were applied to compare specific groups, such as Pre-Hispanic versus colonial "HSJN", or colonial "HSJN" versus Modern. Statistical tests were performed using the glmQLFTest function to identify significant differences between groups. OTUs (operational taxonomic units) not considered pathogenic were discarded. The filtered results were used to identify species enriched in the colonial period. Finally, a presence-absence matrix was constructed for the selected OTUs, and a heatmap was generated showing pathogenic species enriched in the colonial period.

#### Ancient DNA capture-enrichment and sequencing

Mitochondrial genome capture was performed using the MyBaits kit by Daicel Arbor Biosciences following the manufacturer's instructions in version 5 (high sensitivity protocol) for 9 libraries (**Table S5**).

To enrich the pathogen DNA we performed the whole-genome in-solution capture (WISC) following (36,37) with some modifications. We built the probes (baits) in house and performed WISC for *S. pyogenes*, *S. enterica*, *C. freundii* and *S. pneumoniae* as described below.

##### Baits construction: Bacterial DNA fragmentation

Genomic DNA from modern *S. pyogenes* (700294D-5), *S. enterica* (BAA-1715D-5), *C. freundii* (8090D) and *S. pneumoniae* (BAA-334D-5) was acquired from ATCC. Lyophilized DNA samples were resuspended in 1× TE buffer or ultrapure molecular-grade water, and DNA concentration was measured with a Qubit fluorometer. Bacterial DNA concentrations were adjusted to a final volume of 100 μL at 77–114 ng/μL. DNA was fragmented on a Covaris M220 system to generate fragments of 60–150 bp for bait preparation. First, the Covaris water bath was filled with ~16 mL of AFA-grade water. Because the microTUBE-50 AFA Fiber Screw-Cap (Covaris 520166) has a maximum working volume of 55 μL, the 100 μL sample was split into two equal aliquots of ~50–55 μL, each transferred to a microTUBE-50. Tubes were loaded following the manufacturer's instructions using the settings for Target Base Pair Peak 150 with the exception of the treatment time, which was set to 1,200 s (20 min). Fragmentation was repeated for the second aliquot under identical conditions, and the two fragmented aliquots were pooled.

##### Baits construction: Adapter oligonucleotide annealing

To generate RNA baits via *in vitro* transcription, a T7 promoter sequence was attached to fragmented genomic DNA (gDNA). This was achieved by annealing T7 adapter oligonucleotides to form a functional double-stranded T7 promoter structure, enabling recognition and transcription by T7 RNA Polymerase. Briefly, T7 adapter oligonucleotides were designed for *Salmonella enterica, Citrobacter freundii, Streptococcus pyogenes,* and *Streptococcus pneumoniae* as follows: Oligo 1 (200 μM, 21 nt), 5′-TAATACGACTCACTATAGGG*T-3′; Oligo 2 (200 μM, 20 nt), 5′-P-CCCTATAGTGAGTCGTATTA-3′, where P denotes 5′ phosphorylation and T a phosphorothioate bond. After ligation to genomic DNA (gDNA), the expected product is *5′-TAATACGACTCACTATAGGG*T–gDNA–CCCTATAGTGAGTCGTATTA-3′ (41 bp + insert length); after in vitro transcription, the RNA product is 5′-GGGT–gDNA–CCCTATAGTGAGTCGTATTA-3′ (24 bp + insert length).

Annealing reactions were prepared per sample in a PCR tube containing 2.5 μL Oligo 1 (200 μM), 2.5 μL Oligo 2 (200 μM), 1 μL NEBuffer2 (NEB-B7002S) and 4 μL nuclease-free $H_2O$ (10 μL total), scaled proportionally to the number of reactions. Reactions were incubated at 95 °C for 5 min and allowed to cool gradually to room temperature over 1 h to facilitate proper annealing.

##### Baits construction: End repair, A-tailing and adapter ligation

End repair, A-tailing, and ligation were performed with the NEBNext Ultra II End Repair/dA-Tailing Module (NEB E7546) and the NEBNext Ultra II Ligation Module (NEB E7595). Two independent reactions were prepared for each fragmented DNA sample to increase library complexity for downstream bait generation. Each end-repair/A-tailing reaction contained 7.0 μL NEBNext Ultra II End Prep Reaction Buffer, 3.0 μL NEBNext Ultra II End Prep Enzyme Mix and 50.0 μL fragmented gDNA (60 μL total). Because the enzyme mix is highly viscous, it was pipetted slowly to ensure accuracy. Reactions were mixed thoroughly by pipetting, spun down and incubated at 20 °C for 30 min followed by 65 °C for 30 min.

Ligation was carried out immediately after end repair without purification. The following components were added directly to each reaction tube: 30.0 μL NEBNext Ultra II Ligation Master Mix, 1.0 μL NEBNext Ligation Enhancer, 4.0 μL nuclease-free $H_2O$, 60.0 μL end-repaired DNA and 5.0 μL annealed adapters (100 μL total). Reactions were mixed thoroughly by pipetting and incubated at 20 °C for 15 min.

##### Baits construction: Size selection using SPRIselect beads

The contents of both ligation reactions were combined into a single 1.5 mL tube, and 1.2× volumes of SPRIselect bead suspension (Beckman Coulter B23318) were added (for example, 200 μL sample × 1.2 = 240 μL beads). Samples were mixed thoroughly by pipetting and incubated at room temperature for 5 min with brief intermittent vortexing to prevent bead settling. After a brief spin, tubes were placed on a magnetic rack (Thermo Scientific 12321D) until the beads were fully separated, and the supernatant was carefully removed and discarded. Beads were washed twice with 200 μL freshly prepared 85% ethanol, with a 30 s incubation per wash, and the ethanol was discarded each time. Tubes were removed from the magnetic rack, and DNA was eluted in 12 μL of 10 mM Tris buffer with a 1 min incubation at room temperature. Tubes were returned to the magnetic rack, and the supernatant (eluted DNA) was transferred to a new labelled 1.5 mL tube. DNA concentration was measured with a Qubit fluorometer (Qubit 1X dsDNA HS Assay Kit Q33231), and fragment size distribution was assessed on a Bioanalyzer or equivalent system (expected size 200–300 bp).

##### Baits construction: *In vitro* transcription of baits

*In vitro* transcription was performed with the Thermo Scientific TranscriptAid T7 High Yield Transcription Kit (K0441) following the manufacturer's recommendations, with minor modifications. Reactions were assembled at room temperature with modified proportions to accommodate the concentration of the Biotin-UTP reagent: 6.0 μL 5× TranscriptAid Reaction Buffer (1× final), 2.4 μL ATP (100 mM, Tris-buffered; 8 mM final), 2.4 μL CTP (100 mM, Tris-buffered; 8 mM final), 2.4 μL GTP (100 mM, Tris-buffered; 8 mM final), 1.65 μL UTP (100 mM, Tris-buffered; 5.5 mM final), 7.5 μL Biotin-UTP (10 mM) (Roche 11388908910; 2.5 mM final), 2.15 μL TranscriptAid Enzyme Mix and 5.5 μL purified DNA (Section 4). Reactions were incubated at 37 °C for at least 10 h (overnight recommended), as longer incubation times may increase RNA yield. The reactions that were not immediately used after this step were stored at 4 °C. To remove DNA, 1 μL DNase I (Thermo Scientific K0441) was added directly to the reaction, followed by incubation at 37 °C for 15 min.

##### Bait construction: RNA purification

RNA was purified with the RNeasy MinElute Kit (74104). All steps were performed under RNase-free conditions, in a dedicated RNA workspace separate from DNA processing areas. Work surfaces were cleaned with bleach, followed by 70% ethanol and RNase decontamination solution (e.g., Invitrogen RNaseZap AM9780); RNase-free reagents, consumables and filter tips were used; gloves were changed frequently and decontaminated with RNaseZap; and designated pre-PCR pipettes were used for RNA work. Buffer RPE was supplemented with 4 volumes of ethanol (96–100%) before first use, and Buffer RLT was warmed to dissolve any precipitate and equilibrated to room temperature before use. Fresh 250 μL ethanol (96–100%) and 500 μL 80% ethanol were prepared per sample.

The transcription reaction was transferred to a new 1.5 mL tube and adjusted to a final volume of 100 μL if necessary. Then, 350 μL Buffer RLT was added and mixed thoroughly by pipetting, followed by 250 μL ethanol (96–100%) with mixing by pipetting (no centrifugation). The entire sample (~700 μL) was transferred to an RNeasy MinElute spin column and centrifuged at 8,000 × g for 15 s, and the flow-through was discarded. The column was washed with 500 μL Buffer RPE (centrifugation at 8,000 × g for 15 s, flow-through discarded) and with 500 μL freshly prepared 80% ethanol (centrifugation at 8,000 × g for 2 min), after which the column was transferred to a new collection tube. The column lid was opened and the column was centrifuged at 17,000 × g for 5 min to allow complete removal of residual ethanol. The column was transferred to a new labelled 1.5 mL tube, and RNA was eluted by adding 14 μL RNase-free water directly to the centre of the membrane, centrifuging at 17,000 × g for 1 min, and repeating this step with an additional 14 μL RNase-free water, collecting the eluate in the same tube. The column was then discarded, and 1 μL RNase inhibitor SUPERase-In (Invitrogen AM2696) was added to the purified RNA.

The final RNA volume was approximately 28 μL plus 1 μL SUPERase-In (29 μL total). Serial dilutions were prepared for quantification: a 1:10 dilution (1 μL RNA into 9 μL RNase-free water) and a 1:100 dilution (1 μL of the 1:10 dilution into 9 μL RNase-free water). The original RNA stock was not used directly for quantification, as its concentration may exceed the detection range of the instruments. RNA concentration was measured with a Qubit fluorometer (Qubit RNA HS Assay Kit Q32855), and fragment size distribution was assessed on a Bioanalyzer or equivalent system with Agilent RNA 6000 Pico Reagents. The expected fragment size distribution is 100–200 bp, consistent with that obtained after DNA fragmentation.

#### Library pooling before hybridization

Pooling multiple aDNA libraries from the same individual increases the total amount of endogenous DNA available for capture, thereby improving hybridization efficiency. For example, three independent libraries prepared from individual X may be pooled into a single tube and concentrated with a CentriVac (Labconco 7970010) to a final volume of ≤27 μL before hybridization. Consequently, before the hybridization reaction, two or more indexed and purified libraries derived from the same individual were combined into a single tube (technical replicates or independent library preparations). The total pooled volume should not exceed 27 μL; if it did, the volume was reduced by controlled evaporation with a CentriVac (Labconco 7970010), avoiding overheating or complete drying of the sample.

#### Hybridization reaction

Hybridization buffer was prepared per library in a PCR tube: 13.24 μL 20× SSPE (Sigma-Aldrich S2015-1L), 6.35 μL nuclease-free $ddH_2O$, 5.30 μL 50× Denhardt's Solution (Invitrogen 750018), 0.53 μL 10% SDS (Invitrogen 15525017), 0.53 μL 0.5 M EDTA (Sigma-Aldrich E7889) and 0.053 μL 10% Tween-20 (Sigma-Aldrich P9416) (26 μL total). A master mix was prepared according to the number of libraries (for example, ×10 reactions), mixed thoroughly by pipetting and preheated at 65 °C in a thermocycler.

For each hybridization reaction, the DNA pool was prepared in a PCR tube containing up to 27.0 μL pooled DNA library, 2.5 μL human Cot-1 DNA (1 mg/mL) (Invitrogen 15279-011), 2.5 μL salmon sperm DNA (1 mg/mL) (Invitrogen 15632-011) and nuclease-free $ddH_2O$ to 32 μL. Human Cot-1 DNA and salmon sperm DNA were used as blocking agents to reduce non-specific hybridization to biotinylated baits. The tube was briefly spun down.

For each hybridization reaction, the RNA bait mix was prepared with 1–5 μL biotinylated RNA baits (500 ng–1 μg), 1.0 μL SUPERase-In RNase Inhibitor (Invitrogen AM2696), 1.0 μL P5 LNA Adapter Blocker, 1.0 μL P7 LNA Adapter Blocker (P5/P7 LNA Adapter Blocker Gen Universal Blocking Oligo, IDT) and nuclease-free $ddH_2O$ to 8 μL.

The thermocycler was programmed to 95 °C for 5 min followed by a 60 °C hold (infinite). The DNA pool was placed in the thermocycler and the program was started to denature the DNA. After 2.5 min at 60 °C, the RNA bait mix was placed in the thermocycler to equilibrate at the same temperature. After an additional 2.5 min (a total of 5 min at 60 °C for the DNA pool), the reaction proceeded immediately to hybridization setup. Without removing the DNA pool from the thermocycler, 26 μL preheated hybridization buffer (65 °C) was added to each sample, followed by 8 μL RNA bait mix, and mixed gently by pipetting. Hybridization reactions were incubated at 60 °C for ~66 h or more.

#### Capture reaction: Streptavidin magnetic bead binding and washing

Wash buffer (736 μL per reaction) was prepared with 579.50 μL nuclease-free $ddH_2O$, 147.08 μL 5 M NaCl, 7.35 μL 1 M Tris-Cl, 1.47 μL 0.5 M EDTA (Sigma-Aldrich E7889) and 0.59 μL 10% Tween-20 (Sigma-Aldrich P9416). For each reaction, 50 μL Dynabeads MyOne C1 Streptavidin beads (Invitrogen 65002) were added to a 1.5 mL tube with 200 μL wash buffer, vortexed for 30 s, placed on a magnetic rack and the supernatant discarded. Beads were washed three times by removing the tube from the magnet, adding 134 μL wash buffer per reaction, vortexing for 30 s, placing on the magnet and discarding the supernatant. Beads were finally resuspended in 134 μL wash buffer per reaction, and 134 μL washed beads per reaction were aliquoted into new labelled 1.5 mL tubes.

Hybridization reactions were removed from the thermocycler and transferred to tubes containing washed beads, vortexed for 10 s and incubated at room temperature for 30 min with occasional vortexing to prevent bead settling.

Low Stringency Buffer (LSB; 165 μL total) was prepared with 154.95 μL nuclease-free dd$H_2O$, 8.24 μL 20× SSC (Invitrogen 15557-044), 1.65 μL 10% SDS (Invitrogen 1552501) and 0.17 μL 10% Tween-20 (Sigma-Aldrich P9416). High Stringency Buffer (HSB; 330 μL total) was prepared with 324.76 μL nuclease-free dd$H_2O$, 1.65 μL 20× SSC (Invitrogen 15557-044), 3.30 μL 10% SDS (Invitrogen 1552501) and 0.33 μL 10% Tween-20 (Sigma-Aldrich P9416), and preheated to 65 °C before use.

After capture, tubes were placed on a magnetic rack for ~2 min and the supernatant was transferred to a new tube and stored at −20 °C as the non-captured fraction, which may be reused for capture of other targets. Beads were washed with 165 μL LSB by vortexing and incubation at room temperature for 15 min, then placed on the magnet and the supernatant discarded. Beads were then washed twice with 165 μL HSB by incubation at 65 °C for 10 min, placing on the magnet and discarding the supernatant.

Captured DNA was eluted by adding 100 μL of freshly prepared 0.1 M NaOH, vortexing and incubating at room temperature for 10 min, placing it on a magnetic rack for ~5 min and transferring the supernatant (eluted DNA) to a new tube. For neutralization and RNA removal, 100 μL of 1 M Tris was added, incubated at room temperature for 10 min, followed by 0.5 μL of RNase A (Thermo Scientific EN0531) and incubation at 37 °C for 15 min. At this optional pause point, samples may be kept at 4 °C for short-term interruptions (for example, a break of a few hours) or at −20 °C for long-term storage (for example, overnight); this pause point was not found to affect downstream results.

##### Capture purification

Capture purification was performed with the MinElute PCR Purification Kit (28004, QIAGEN). In our laboratory, multiple purification strategies were evaluated, including bead-based methods at different ratios and column-based purification. Column purification consistently yielded approximately fourfold higher DNA recovery than bead-based methods and was therefore selected for this protocol. PE buffer was prepared by supplementing with ethanol (96–100%) before first use according to the manufacturer's instructions. The PB buffer was supplemented with a pH indicator (1:250 volume); a yellow colour indicates pH $< 7.5$, and DNA binding to the column membrane is efficient only at pH $\leq 7.5$. 500 μL of PB buffer with pH indicator were added to each capture reaction in a 1.5mL tube and mixed thoroughly by pipetting and the solution was verified to be yellow.

The entire volume (approx. 537.5 μL) was transferred to a spin column and centrifuged at 500 × g for 2 min, and the flow-through was discarded. The column was washed with 720 μL of prepared PE buffer by centrifugation at 3,000 × g for 1 min, the flow-through was discarded, and the column was centrifuged again at 13,300 rpm for 1 min to remove residual ethanol. The column was transferred to a new labelled 1.5 mL tube, and DNA was eluted by adding 32 μL preheated TET buffer (65 °C) directly to the membrane, incubating at room temperature for 2 min and centrifuging at 13,300 rpm for 1 min. DNA concentration was measured with a Qubit fluorometer.

##### qPCR-based cycle determination for library amplification

The optimal number of amplification cycles was determined by quantitative real-time PCR (qPCR) using primers IS5_reamp.P5 (5′-AATGATACGGCGACCACCGA-3′) and IS6_reamp.P7 (5′-CAAGCAGAAGACGGCATACGA-3′). Each reaction contained 7.8 μL nuclease-free $H_2O$, 10.0 μL KAPA SYBR FAST (KK4601), 0.4 μL IS5_reamp.P5 (10 μM), 0.4 μL IS6_reamp.P7 (10 μM), 0.4 μL ROX High (50×) and 1.0 μL DNA (20 μL total). Cycling conditions were 95 °C for 3 min, followed by 40 cycles of 95 °C for 5 s and 60 °C for 20 s. The number of amplification cycles was selected using the same approach as for library construction.

Libraries were then amplified in a 37.5 μL reaction containing 18.75 μL 2× Phusion U Hot Start Master Mix (Thermo Scientific F-533), 1.88 μL IS5_reamp.P5 (10 μM), 1.88 μL IS6_reamp.P7 (10 μM) and 15.0 μL DNA template. Cycling conditions were 98 °C for 1 min; n cycles of 98 °C for 10 s, 63 °C for 15 s and 72 °C for 40 s; and a final extension at 72 °C for 5 min, followed by a 4 °C hold.

##### Post-amplification quantification and sequencing

Amplified libraries were quantified with a Qubit fluorometer (Qubit 1X dsDNA HS Assay Kit Q33231) according to the manufacturer's instructions and purified by column-based purification as described above. Purified libraries were quantified again with a Qubit fluorometer (Qubit 1X dsDNA HS Assay Kit Q33231). Fragment size distribution was assessed on a Bioanalyzer 2100 (High Sensitivity DNA Kit 5067-4626, Agilent).

Captured libraries were sequenced at the Neurobiology Institute (INB-UNAM, Querétaro, Mexico) using an Illumina NextSeq550 platform. Fold enrichment was calculated as the ratio of the post-capture % endogenous (pathogen-mapped) reads to the pre-capture % endogenous reads. To make endogenous values comparable, first the number of reads in the numerator to estimate it was equalized as follows: the amount of reads in the library with the largest number of sequenced reads per pair (pre- and post-capture) was downsampled to the number of reads of the library with the least number of reads. Enrichment folds and coverage statistics are reported in **Table S24**.

#### Detection of Virulence factor and antimicrobial resistance genes in ancient pathogen genomes

For each detected ancient pathogen, a consensus FASTA sequence was generated from the enriched BAM alignment using SAMtools consensus with default parameters (15). The resulting consensus genome was subsequently screened for antimicrobial resistance genes and virulence factors using the tool ABRicate (38), with the CARD (39), ResFinder (40) and VFDB (41) databases, respectively.

#### Phylogenomic analyses

For each pathogen, we downloaded modern and previously-published ancient genomes >3× from public databases to include in phylogenetic trees (**Tables S27, S30, S34, S38, S43-S45**). Modern genomes were artificially fragmented into 100 bp reads using pyfasta (42). Both ancient and modern reads including modern FASTQ files were mapped using the same alignment parameters to the respective reference genome with BWA (14). They were further processed with SAMtools (15), GATK UnifiedGenotyper (16) for SNP calling, and MultiVCFanalyzer (43) for identification of homozygous SNPs. The resulting multifasta with the SNPs were aligned with MAFFT (44) and trimmed with trimAl (45). Maximum likelihood (ML) phylogenetic trees were reconstructed from these alignments using IQ-TREE v3.01 (46) with the parameters described in **Table S25**. Branch support was assessed with 1,000 ultrafast bootstrap replicates and 1,000 SH-aLRT replicates.

#### Presence/absence and coverage of virulence factor genes

Salmonella pathogenicity island (SPI) coordinates and functional annotations for the *Salmonella enterica* serovar Paratyphi C reference genome (NC_012125.1) were obtained from the Pathogenicity Island Database (47). For the other pathogens, virulence factors and antimicrobial resistance genes were retrieved from the Virulence Factor Database VFDB2022 (32). Gene coordinates and sequences were extracted from the GFF annotations of the respective reference genomes, *Citrobacter freundii* MSB1_1H (NZ_LR890181.1), *Streptococcus pneumoniae* A66 (NZ_LN847353.1) and *Streptococcus pyogenes* MGAS8232 (NC_003485.1), and reads were mapped against these gene sequences using the same parameters described for the human genome mapping, with the exception that the minimum mapping quality threshold was set to 0 instead of 37. Per-gene coverage was then computed with bedtools (48). To yield a normalized coverage estimate ($C_{norm}$) per gene per pathogen, coverage values were normalized by the mean depth of the corresponding genome and capped at 1 according to Formula 1:

$$C_{norm} = min\left(1, \frac{\bar{d}_{gene}}{\bar{d}_{genome}}\right) \qquad | \ (1)$$

where $\bar{d}_{gene}$ is the mean sequencing depth across the specific gene region, and $\bar{d}_{genome}$ is the overall mean sequencing depth of the pathogen reference genome in that sample. This normalization accounts for differences in sequencing depth between samples and allows direct comparison of gene presence and relative coverage across the three pathogens.

#### **Phylogenetic Placement**

In order to incorporate the ancient oral pathogen genomes with less than 3× coverage into the phylogenetic framework, we performed phylogenetic placement (**Table S42**) using pathPhynder v1.3.1 (49). SNPs mapping onto specific branches of the reference backbone tree (previously generated with IQ-TREE v3.01 using a multi-sample VCF generated with GATK v3.5 (10)) were identified by pathPhynder through comparison of the multi-sample VCF against the branch structure of the tree, allowing each ancient sample to be placed according to the pattern of alleles it carried at these positions. Given the low depth (0.006-1.57×) of the ancient genomes, we increased the maximum tolerance threshold (*-t* 700) from the software’s default of 3 to 700 as recommended in (49) for ancient genomes, to accommodate the increased rate of spurious derived-allele calls from post-mortem DNA damage. All other pathPhynder parameters were kept at their default values.

The values displayed in brackets next to the tip labels of the newly incorporated samples correspond to the placement support metrics generated for each individual sample. Each support score consists of four hyphen-separated values indicating the number of (1) supporting SNPs above the branch, (2) conflicting SNPs above the branch, (3) supporting SNPs on the branch, and (4) conflicting SNPs on the branch. We only retained placements where supporting SNPs outnumbered conflicting SNPs above the branch (first metric > second metric), as this primary metric provides a straightforward criterion for prioritizing placements with stronger relative support; on-branch support values were reported but not used as filtering criteria.

### 2. Radiocarbon dating

All radiocarbon analyses were performed by the Laboratorio Nacional de Espectrometría de Masas con Aceleradores (LEMA), Instituto de Física, Universidad Nacional Autónoma de México (UNAM).

#### 1.1 Sample preparation

Bone and tooth samples were cleaned with ultrapure water to remove salts and other adhered contaminants. After drying, the samples were pulverized. They were then subjected to a chemical pretreatment with 0.5 M HCl at room temperature to dissolve the mineral phase and eliminate carbonates. For most samples, an additional alkaline wash was performed with 0.1 M NaOH at room temperature to remove humic acids and other base-soluble contaminants. One sample (COYC4) was processed without this NaOH step. Following the acid treatment, the residue was gelatinized in 0.001 M HCl at high temperature. The dissolved collagen was filtered using an ultrafilter to retain fibers larger than 30 kDa, yielding the ultrafiltered collagen fraction.

#### 1.2 Graphitization

The purified collagen samples were processed in an Automated Graphitization Equipment AGE 3 (Ion Plus) to convert the sample carbon content into $CO_2$, which was subsequently reduced to graphite.

#### 1.3 Accelerator Mass Spectrometry (AMS) analysis

The analysis of $^{14}C$, $^{13}C$, and $^{12}C$ was performed on the graphite obtained by Accelerator Mass Spectrometry (AMS). A Tandetron accelerator from High Voltage Engineering Europa (HVEE) was used, with an energy of 1 MV. From the values obtained, the Radiocarbon or Conventional Age ($^{14}C$) was calculated, given in years before present (BP), i.e., before 1950. The Radiocarbon Age was corrected for fractionation by $\delta^{13}C$ from the $^{13}C/^{12}C$ ratio in the sample. $\delta^{13}C$ is a value measured in graphite and could have undergone additional fractionation.

#### 1.4 Calibration

The conventional radiocarbon ages ($^{14}C$ years BP) were calibrated to calendar years using the OxCal v4.2.4 software [Bronk Ramsey, 2013; https://c14.arch.ox.ac.uk/oxcal/OxCal.html]. Values were calibrated using the IntCal20 atmospheric calibration curve [Reimer et al., 2020].

| Name<br>Show all<br>Show structure | | Unmodelled (BC/AD) | | | | | | Select<br>All<br>Visible | Page break |
|---|---|---|---|---|---|---|---|---|---|
| | | from | to | % | from | to | % | | |
| R_Date LEMA 1670.1.1 | | 1684 | 1929 | 68.3 | 1674 | 1943 | 95.4 | ☑ 2 | ☐ |
| | | Warning! Date may extend out of range - 130+/-35BP<br>Warning! Date probably out of range - 130+/-35BP | | | | | | | |

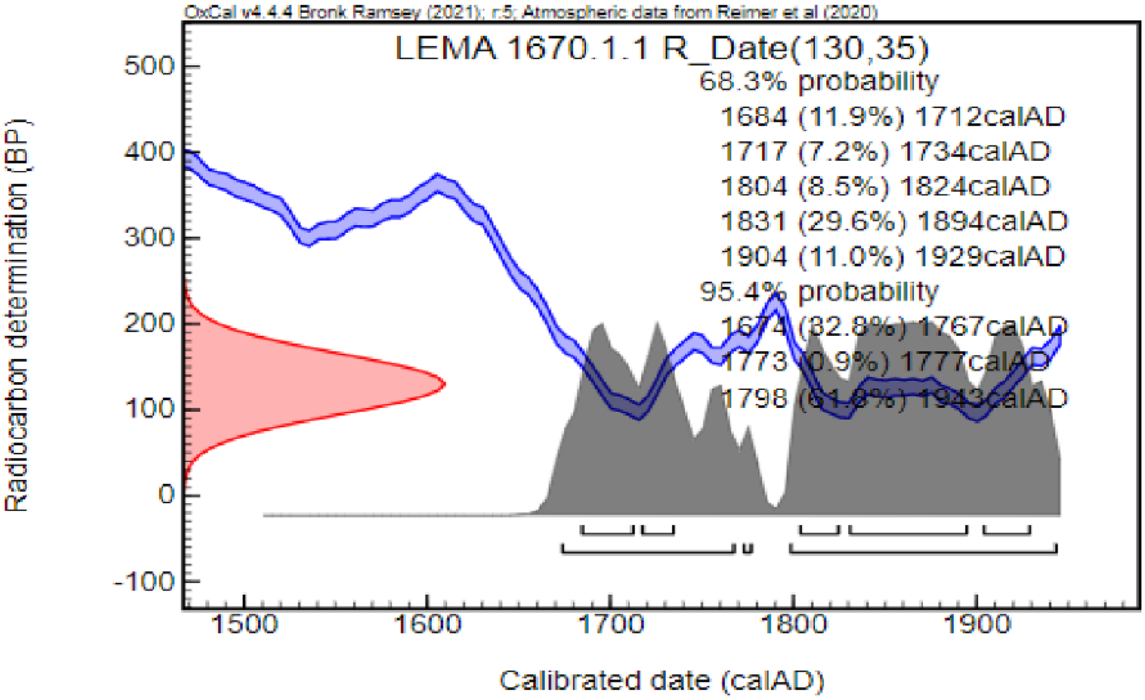



**Figure S1. Radiocarbon date for Individual COY4.** The date for this individual, from the right parietal fragment, is 130 ± 35 $^{14}C$ years BP (OxCal v4.2.4), which calibrates to 1674 - 1767 cal AD (95 % probability, IntCal20).

| Name | | Unmodelled (BC/AD) | | | | Controls | | |
|---|---|---|---|---|---|---|---|---|
| | | from_68.3 | to_68.3 | from_95.4 | to_95.4 | Select | Page | Edit |
| R_Date LEMA 2619.1.1 | | 1685 | 1928 | 1675 | 1942 | ☑ 2 | ☐ | |
| | | Warning! Date may extend out of range - 132+/-25BP<br>Warning! Date probably out of range - 132+/-25BP | | | | | | |

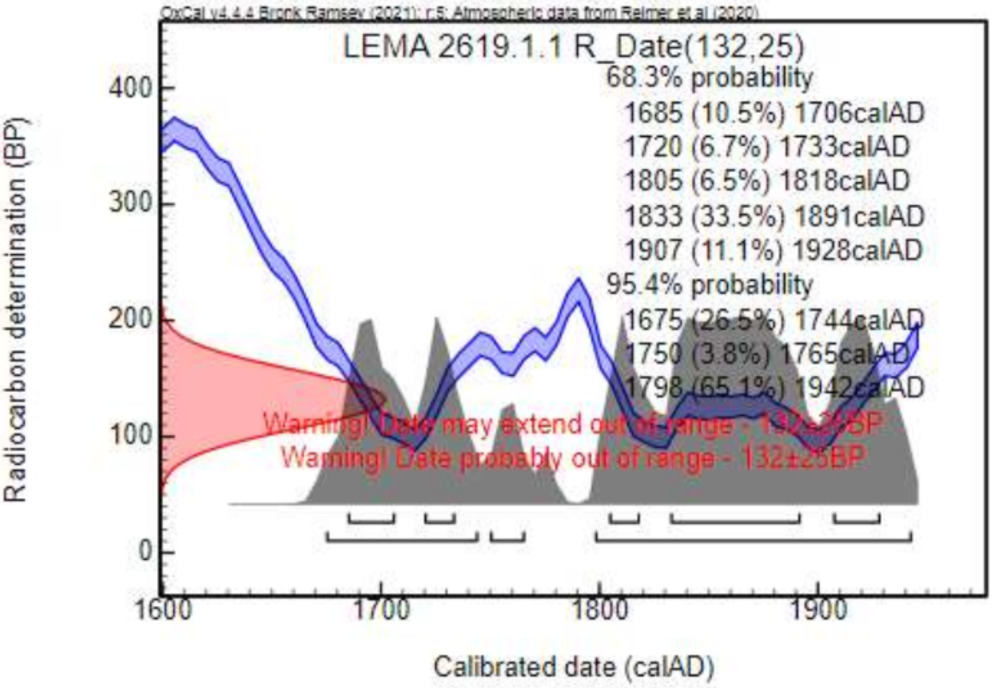


**Figure S2. Radiocarbon date for Individual E199.** The date for this individual, from the lower right 1st molar, is 132 ± 25 $^{14}C$ years BP (OxCal v4.2.4), which calibrates to 1675 cal AD – 1744 cal AD (95 % probability, IntCal20).

CALIBRACIÓN cal a.C.- d.C.

| Name | | Unmodelled (BC/AD) | | | | Controls | | |
|---|---|---|---|---|---|---|---|---|
| | | from_68.3 | to_68.3 | from_95.4 | to_95.4 | Select | Page | Edit |
| R_Date LEMA 2620.1.1 | | 1665 | ... | 1654 | ... | ☑ 2 | ☐ | |
| | | Warning! Date may extend out of range - 186+/-25BP<br>Warning! Date probably out of range - 186+/-25BP | | | | | | |

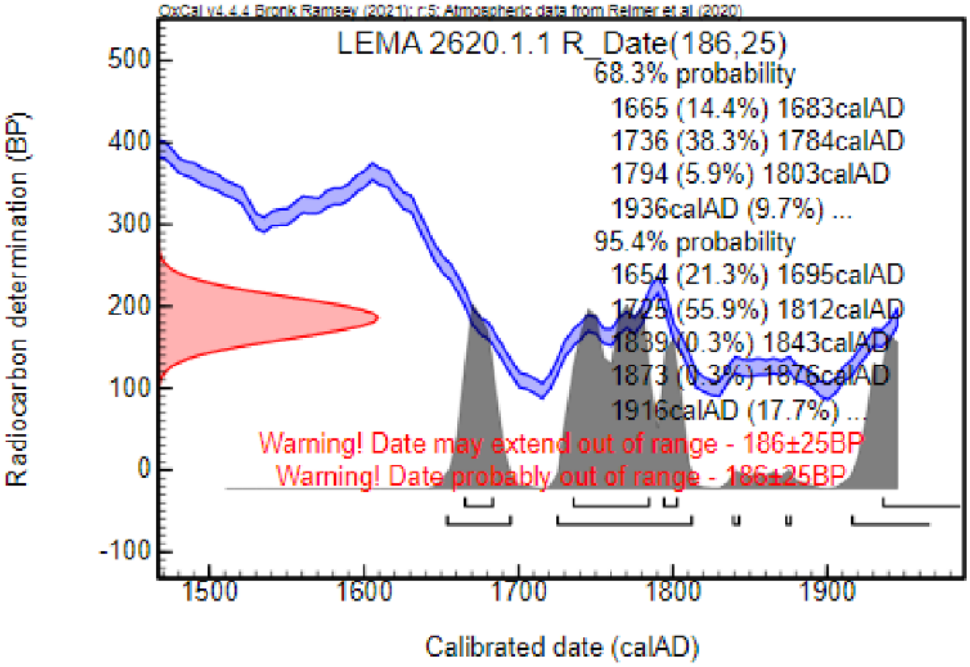


**Figure S3. Radiocarbon date for Individual H158.** The date for this individual, from the lower left 1st molar is 186 ± 25 $^{14}C$ years BP (OxCal v4.2.4), which calibrates to 1654 cal AD – 1695 cal AD (95 % probability, IntCal20).

| Name | | Unmodelled (BC/AD) | | | | Controls | | |
|---|---|---|---|---|---|---|---|---|
| | | from_68.3 | to_68.3 | from_95.4 | to_95.4 | Select | Page | Edit |
| R_Date LEMA 2621.1.1 | | 1663 | ... | 1652 | ... | ☑ 2 | ☐ | |
| | | Warning! Date may extend out of range - 191+/-25BP | | | | | | |

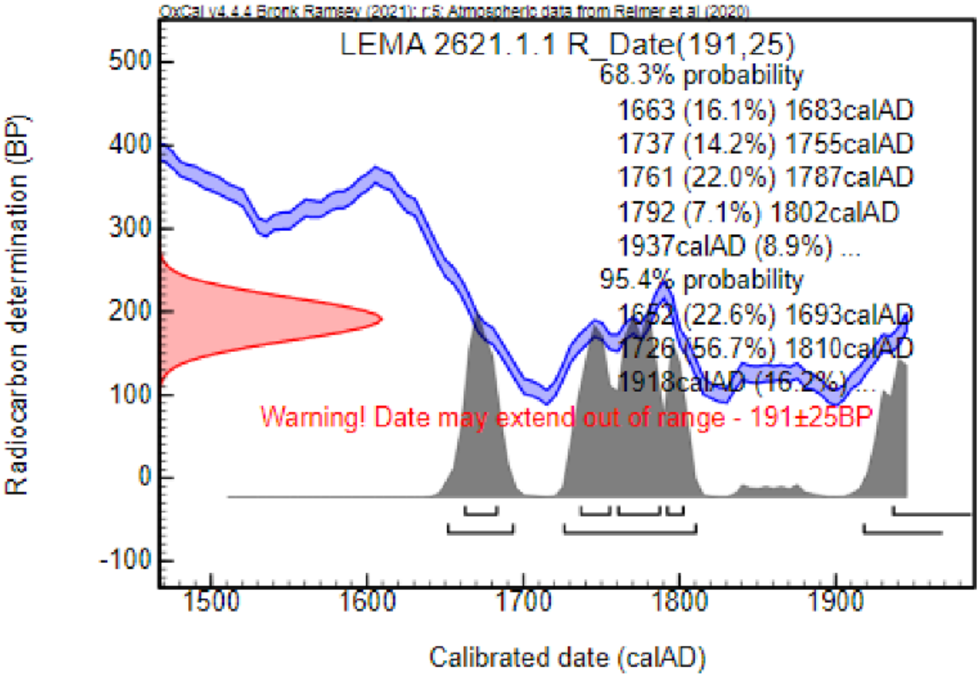


**Figure S4. Radiocarbon date for Individual H259.** The date for this individual, from the upper left 2nd molar is 191 ± 25 $^{14}C$ years BP (OxCal v4.2.4), which calibrates to 1652 cal AD – 1693 cal AD (95 % probability, IntCal20).

| Name | | Unmodelled (BC/AD) | | | | Controls | | |
|---|---|---|---|---|---|---|---|---|
| | | from_68.3 | to_68.3 | from_95.4 | to_95.4 | Select | Page | Edit |
| R_Date LEMA 2622.1.1 | | 1667 | ... | 1656 | ... | ☑ 2 | ☐ | |
| | | Warning! Date may extend out of range - 183+/-25BP<br>Warning! Date probably out of range - 183+/-25BP | | | | | | |

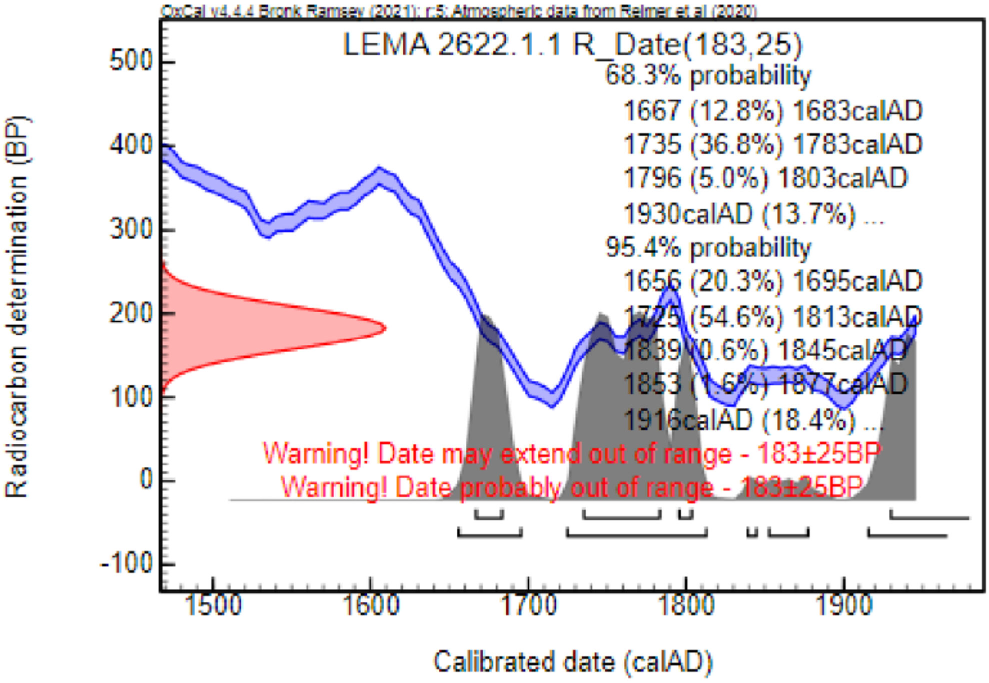



**Figure S5. Radiocarbon date for Individual H238.** The date for this individual, from the lower right 1st premolar is 183 ± 25 $^{14}C$ years BP (OxCal v4.2.4), which calibrates to 1656 cal AD – 1695 cal AD (95 % probability, IntCal20).

| Name | | Unmodelled (BC/AD) | | | | Controls | | |
|---|---|---|---|---|---|---|---|---|
| | | from_68.3 | to_68.3 | from_95.4 | to_95.4 | Select | Page | Edit |
| R_Date LEMA 2623.1.1 | | 1698 | 1910 | 1693 | 1918 | ☑ 2 | ☐ | |
| | | Warning! Date probably out of range - 84+/-25BP | | | | | | |

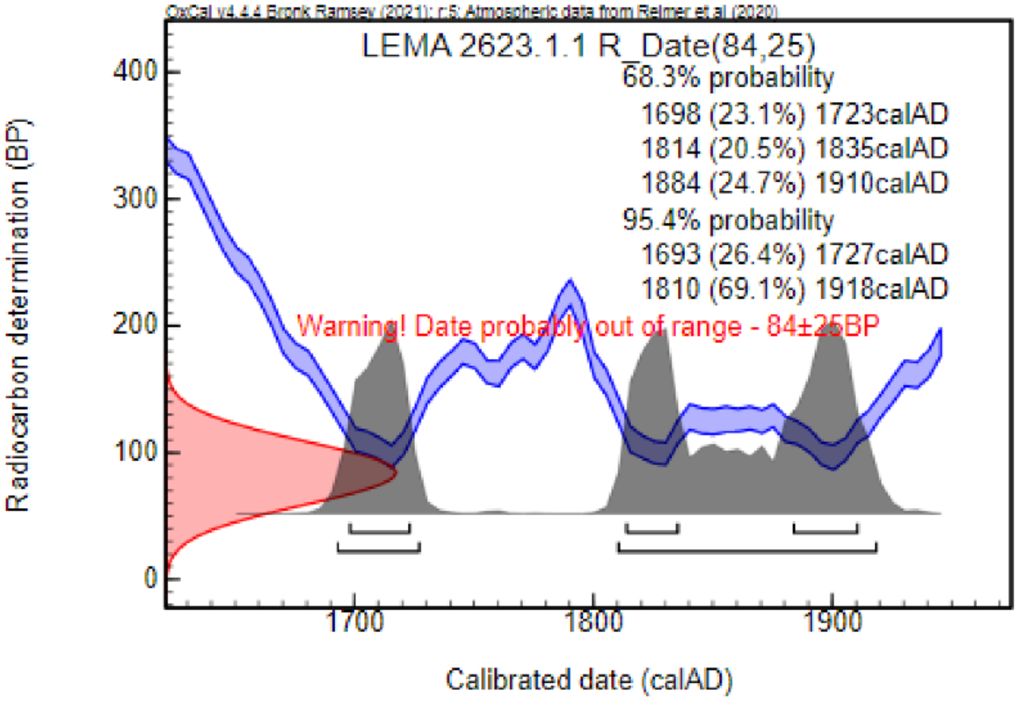


**Figure S6. Radiocarbon date for Individual H263.** The date for this individual, from the lower left 2nd premolar is 84 ± 25 $^{14}C$ years BP (OxCal v4.2.4), which calibrates to 1693 cal AD – 1727 cal AD (95 % probability, IntCal20).

| Name | | Unmodelled (BC/AD) | | | | Controls | | |
|---|---|---|---|---|---|---|---|---|
| | | from_68.3 | to_68.3 | from_95.4 | to_95.4 | Select | Page | Edit |
| R_Date LEMA 2624.1.1 | | 1643 | 1795 | 1527 | 1800 | ☑ 2 | ☐ | |
| | | Warning! Date may extend out of range - 242+/-25BP | | | | | | |

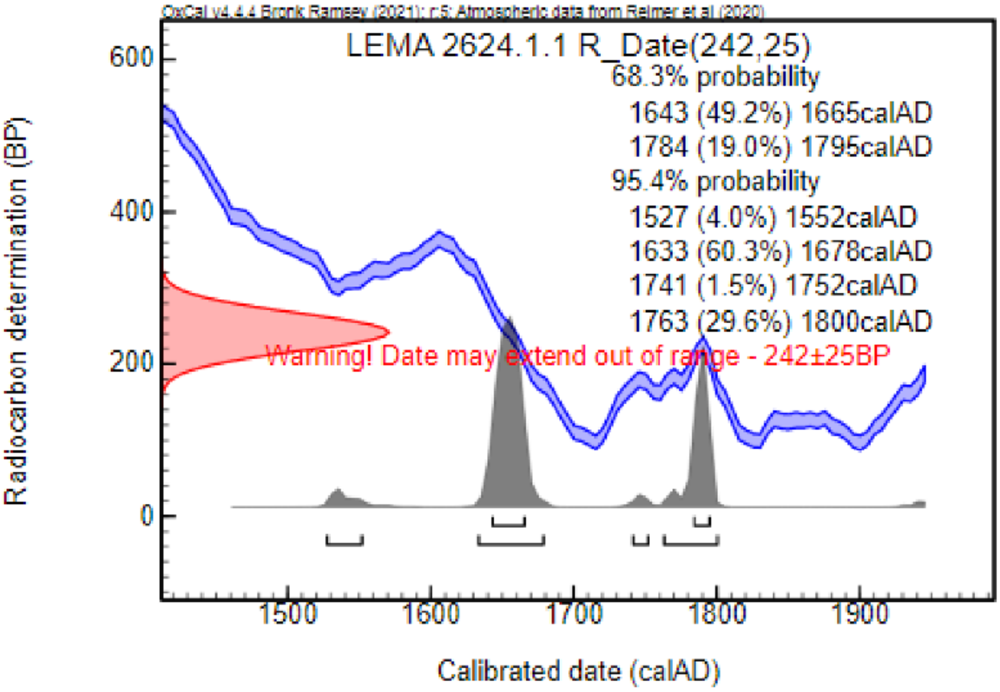


**Figure S7. Radiocarbon date for Individual H302.** The date for this individual, from the upper right 1st molar is 242 ± 25 $^{14}C$ years BP (OxCal v4.2.4), which calibrates to 1633 cal AD – 1678 cal AD (95 % probability, IntCal20).

| Name | | Unmodelled (BC/AD) | | | | Controls | | |
|---|---|---|---|---|---|---|---|---|
| | | from_68.3 | to_68.3 | from_95.4 | to_95.4 | Select | Page | Edit |
| R_Date LEMA 2625.1.1 | | 1682 | 1938 | 1673 | 1944 | ☑ 2 | ☐ | |
| | | Warning! Date may extend out of range - 139+/-25BP<br>Warning! Date probably out of range - 139+/-25BP | | | | | | |

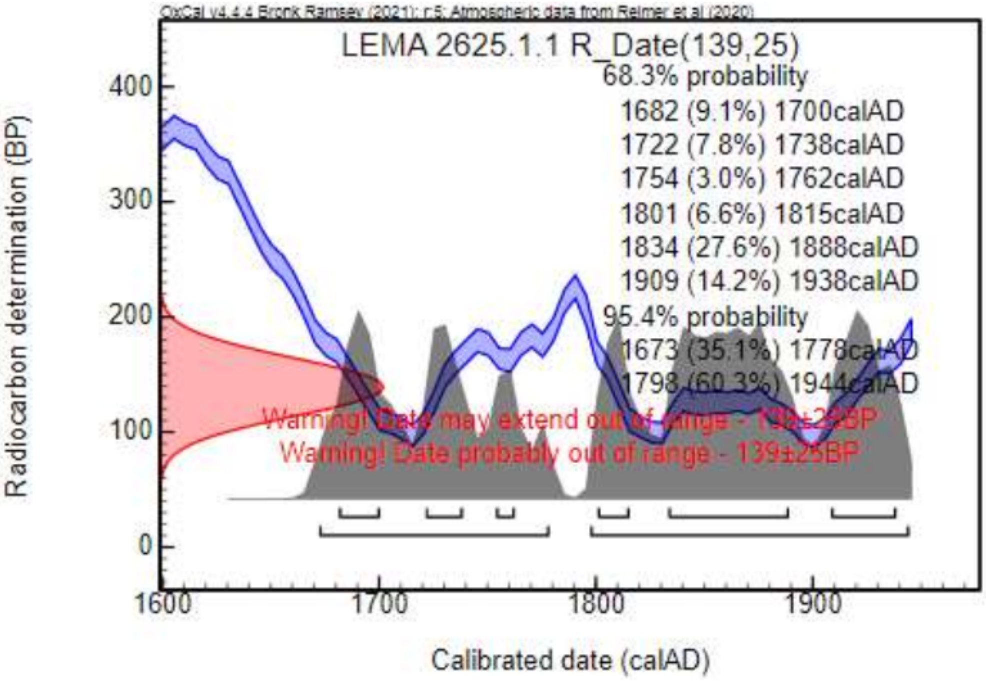


**Figure S8. Radiocarbon date for Individual H330.** The date for this individual, from the Lower right 2nd premolar is 139 ± 25 $^{14}C$ years BP (OxCal v4.2.4), which calibrates to 1673 cal AD – 1778 cal AD (95 % probability, IntCal20).

| Name | | Unmodelled (BC/AD) | | | | Controls | | |
|---|---|---|---|---|---|---|---|---|
| | | from_68.3 | to_68.3 | from_95.4 | to_95.4 | Select | Page | Edit |
| R_Date LEMA 2626.1.1 | | 1681 | 1939 | 1672 | 1944 | ☑ 2 | ☐ | |
| | | Warning! Date may extend out of range - 141+/-25BP<br>Warning! Date probably out of range - 141+/-25BP | | | | | | |

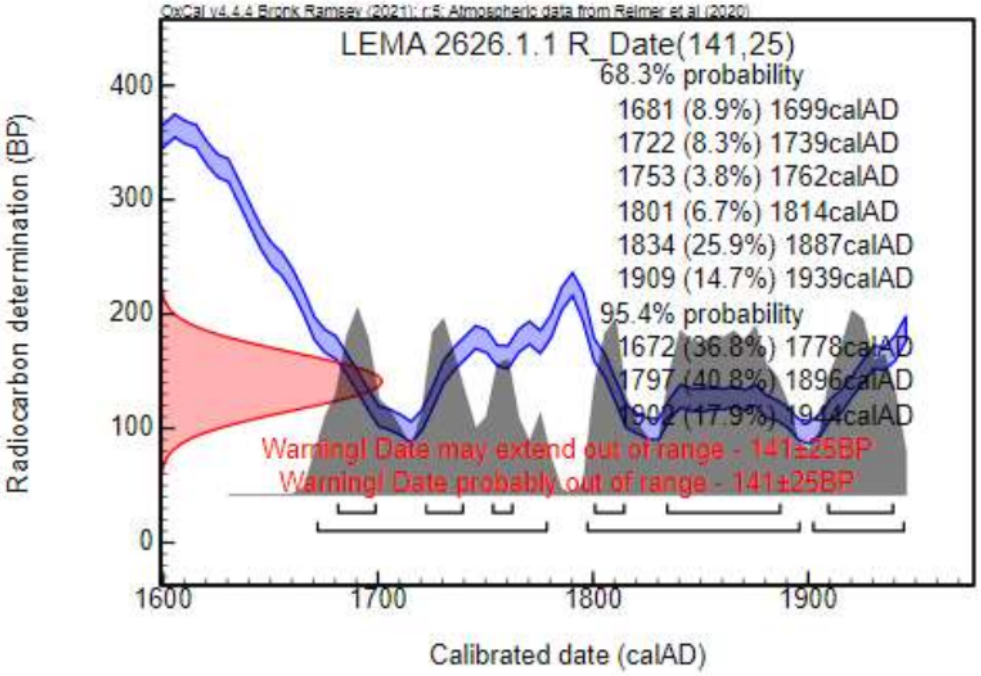


**Figure S9. Radiocarbon date for Individual H331.** The date for this individual, from the lower left 1st premolar is 141 ± 25 $^{14}C$ years BP (OxCal v4.2.4), which calibrates to 1672 cal AD – 1778 cal AD (95 % probability, IntCal20).

| Name | | Unmodelled (BC/AD) | | | | Controls | | |
|---|---|---|---|---|---|---|---|---|
| | | from_68.3 | to_68.3 | from_95.4 | to_95.4 | Select | Page | Edit |
| R_Date LEMA 2627.1.1 | | 1676 | 1942 | 1667 | ... | ☑ 2 | ☐ | |
| | | Warning! Date may extend out of range - 150+/-25BP<br>Warning! Date probably out of range - 150+/-25BP | | | | | | |

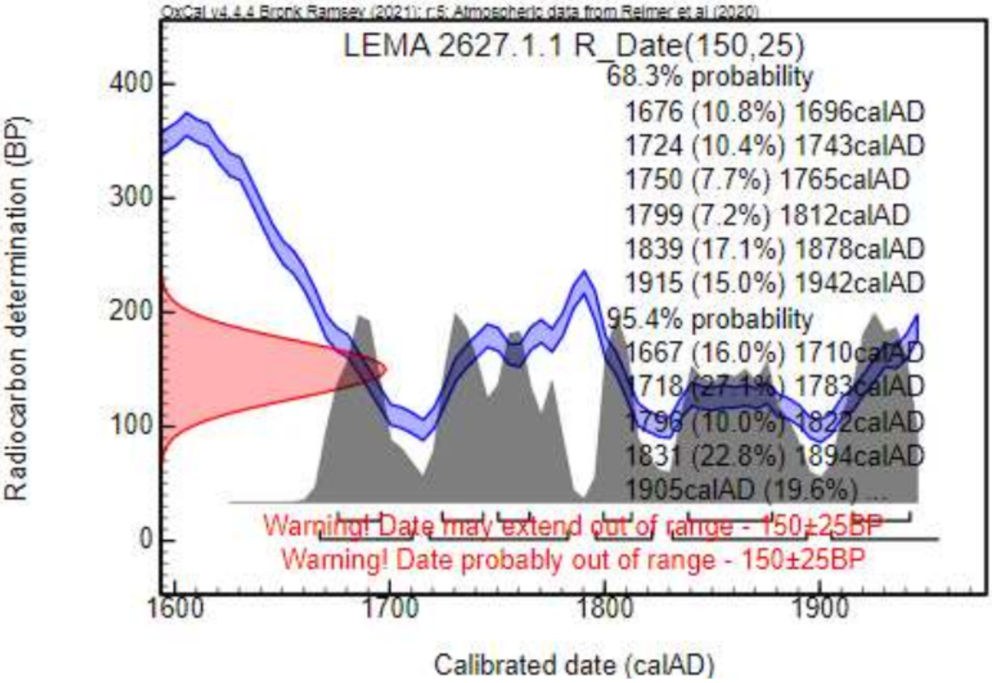


**Figure S10. Radiocarbon date for Individual H337bis.** The date for this individual, from the Upper left 2nd molar is 150 ± 25 $^{14}C$ years BP (OxCal v4.2.4), which calibrates to 1667 cal AD – 1710 cal AD (95 % probability, IntCal20).

| Name | | Unmodelled (BC/AD) | | | | Controls | | |
|---|---|---|---|---|---|---|---|---|
| | | from_68.3 | to_68.3 | from_95.4 | to_95.4 | Select | Page | Edit |
| R_Date LEMA 2628.1.1 | | 1670 | ... | 1661 | ... | ☑ 2 | ☐ | |
| | | Warning! Date may extend out of range - 172+/-25BP<br>Warning! Date probably out of range - 172+/-25BP | | | | | | |

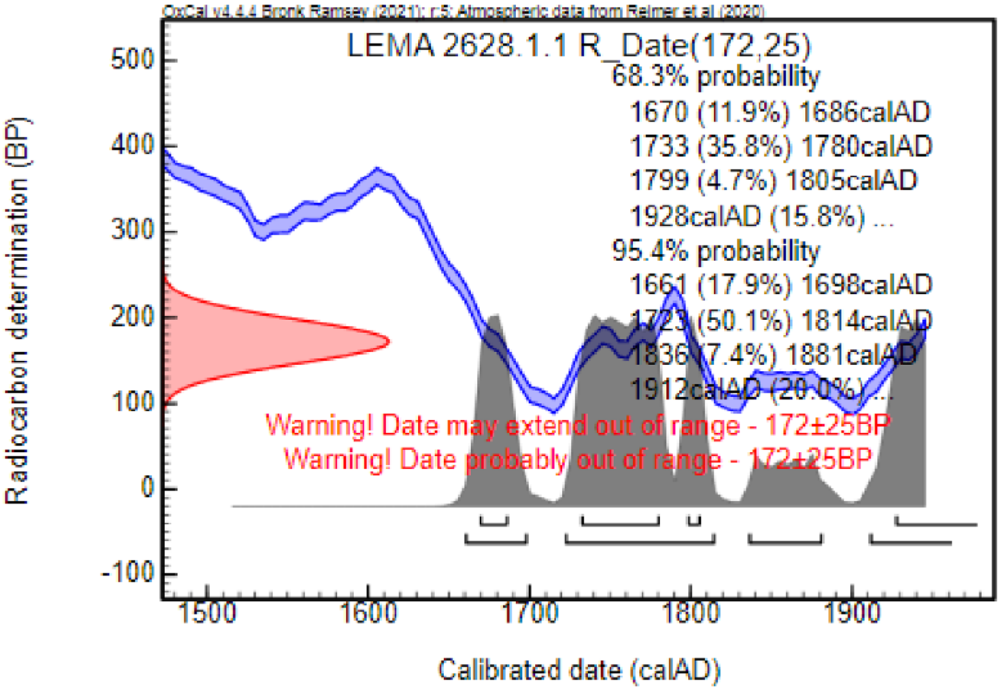


**Figure S11. Radiocarbon date for Individual H339.** The date for this individual, from the lower left 1st molar is 172 ± 25 $^{14}C$ years BP (OxCal v4.2.4), which calibrates to 1661 cal AD – 1686 cal AD (95 % probability, IntCal20).

| Name | | Unmodelled (BC/AD) | | | | Controls | | |
|---|---|---|---|---|---|---|---|---|
| | | from_68.3 | to_68.3 | from_95.4 | to_95.4 | Select | Page | Edit |
| R_Date LEMA 2629.1.1 | | 1646 | 1798 | 1640 | ... | ☑ 2 | ☐ | |
| | | Warning! Date may extend out of range - 224+/-25BP | | | | | | |

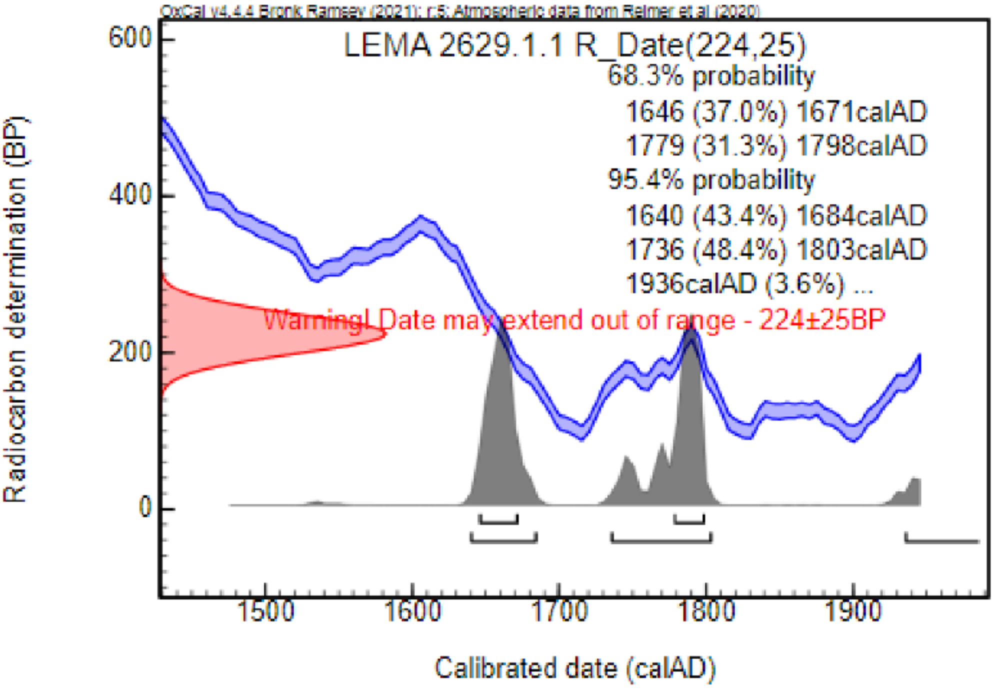


**Figure S12. Radiocarbon date for Individual H390.** The date for this individual, from the lower right 2nd premolar is 224 ± 25 $^{14}C$ years BP (OxCal v4.2.4), which calibrates to 1640 cal AD – 1684 cal AD (95 % probability, IntCal20).

| Name | | Unmodelled (BC/AD) | | | | Controls | | |
|---|---|---|---|---|---|---|---|---|
| | | from_68.3 | to_68.3 | from_95.4 | to_95.4 | Select | Page | Edit |
| R_Date LEMA 2630.1.1 | | 1643 | 1795 | 1527 | 1800 | ☑ 2 | ☐ | |
| | | Warning! Date may extend out of range - 243+/-25BP | | | | | | |

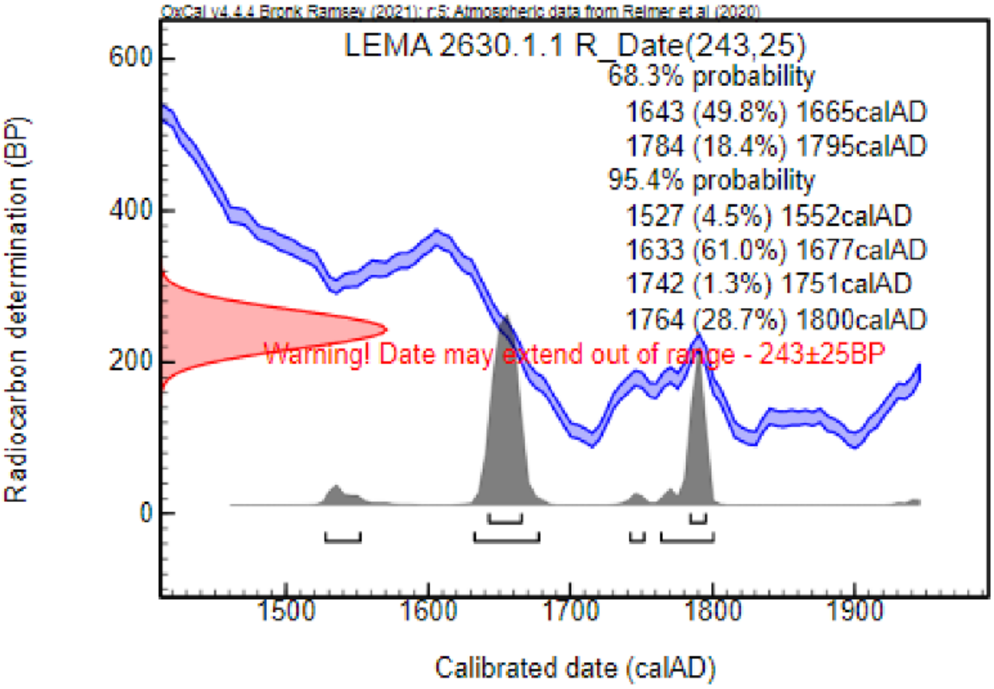



**Figure S13. Radiocarbon date for Individual H402.** The date for this individual, from the lower right 2nd molar is 243 ± 25 $^{14}C$ years BP (OxCal v4.2.4), which calibrates to 1633 cal AD – 1677 cal AD (95 % probability, IntCal20).

| Name | | Unmodelled (BC/AD) | | | | Controls | | |
|---|---|---|---|---|---|---|---|---|
| | | from_68.3 | to_68.3 | from_95.4 | to_95.4 | Select | Page | Edit |
| R_Date LEMA 2631.1.1 | | 1665 | ... | 1660 | ... | ☑ 2 | ☐ | |
| | | Warning! Date may extend out of range - 188+/-20BP | | | | | | |

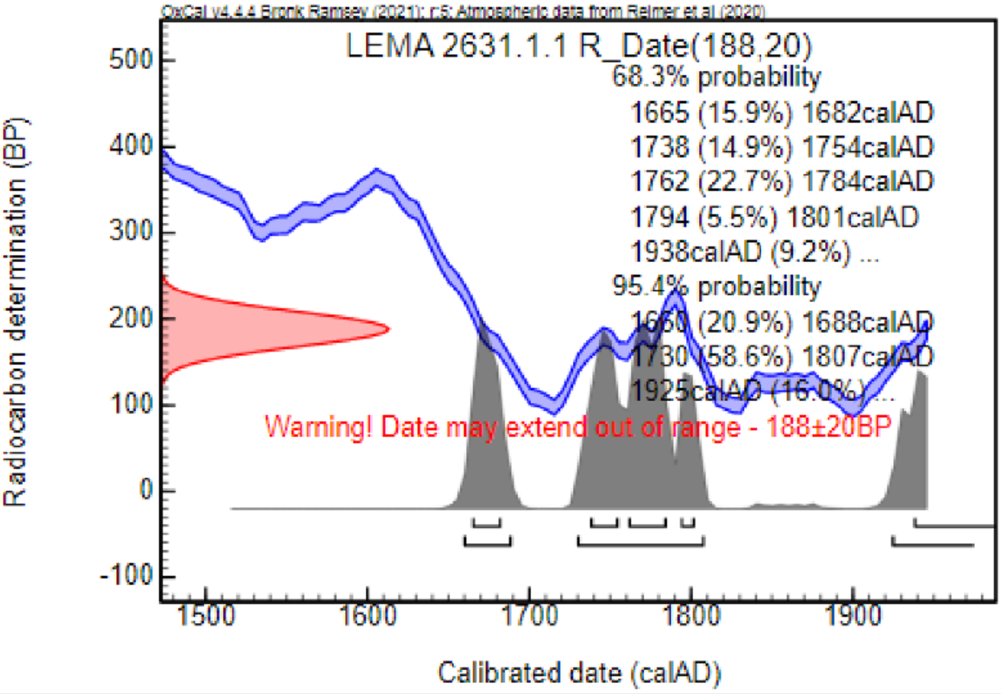


**Figure S14. Radiocarbon date for Individual H410.** The date for this individual, from the upper left 1st molar is 188 ± 25 $^{14}C$ years BP (OxCal v4.2.4), which calibrates to 1660 cal AD – 1688 cal AD (95 % probability, IntCal20).

| Name | | Unmodelled (BC/AD) | | | | Controls | | |
|---|---|---|---|---|---|---|---|---|
| | | from_68.3 | to_68.3 | from_95.4 | to_95.4 | Select | Page | Edit |
| R_Date LEMA 2632.1.1 | | 1691 | 1921 | 1681 | 1940 | ☑ 2 | ☐ | |
| | | Warning! Date may extend out of range - 121+/-25BP<br>Warning! Date probably out of range - 121+/-25BP | | | | | | |

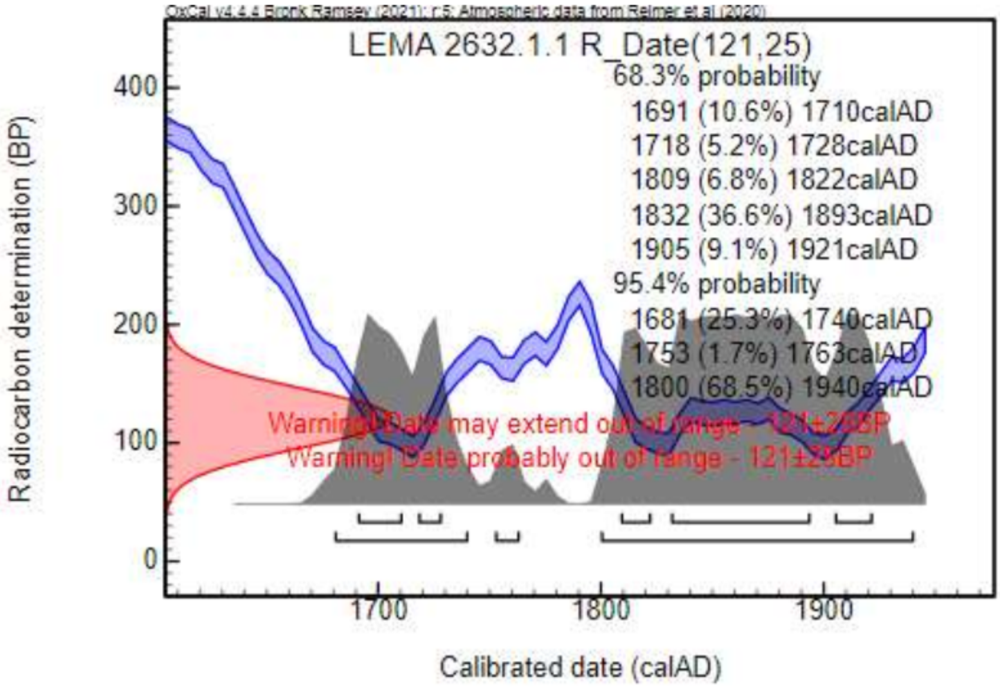


**Figure S15. Radiocarbon date for Individual H443.** The date for this individual, from the upper left 2nd molar is $121 \pm 25$ $^{14}C$ years BP (OxCal v4.2.4), which calibrates to 1681 cal AD – 1740 cal AD (95 % probability, IntCal20).

| Name | | Unmodelled (BC/AD) | | | | Controls | | |
|---|---|---|---|---|---|---|---|---|
| | | from_68.3 | to_68.3 | from_95.4 | to_95.4 | Select | Page | Edit |
| R_Date LEMA 2633.1.1 | | 1681 | 1939 | 1671 | 1945 | ☑ 2 | ☐ | |
| | | Warning! Date may extend out of range - 142+/-25BP<br>Warning! Date probably out of range - 142+/-25BP | | | | | | |

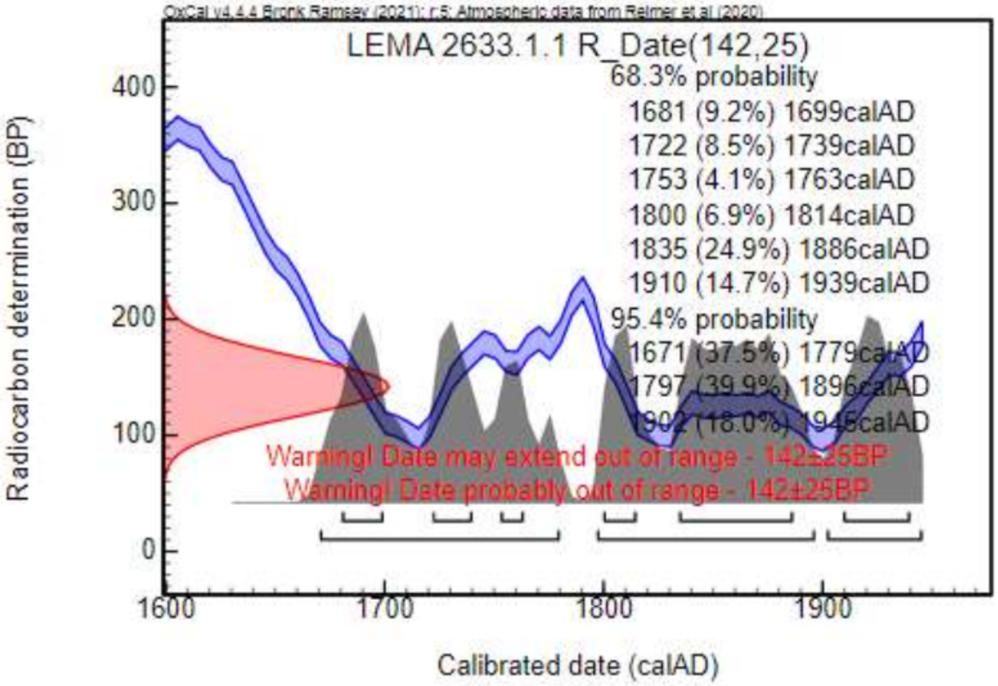


**Figure S16. Radiocarbon date for Individual H283bis.** The date for this individual, from the upper left 1st molar is 142 ± 25 $^{14}C$ years BP (OxCal v4.2.4), which calibrates to 1671 cal AD – 1779 cal AD (95 % probability, IntCal20).

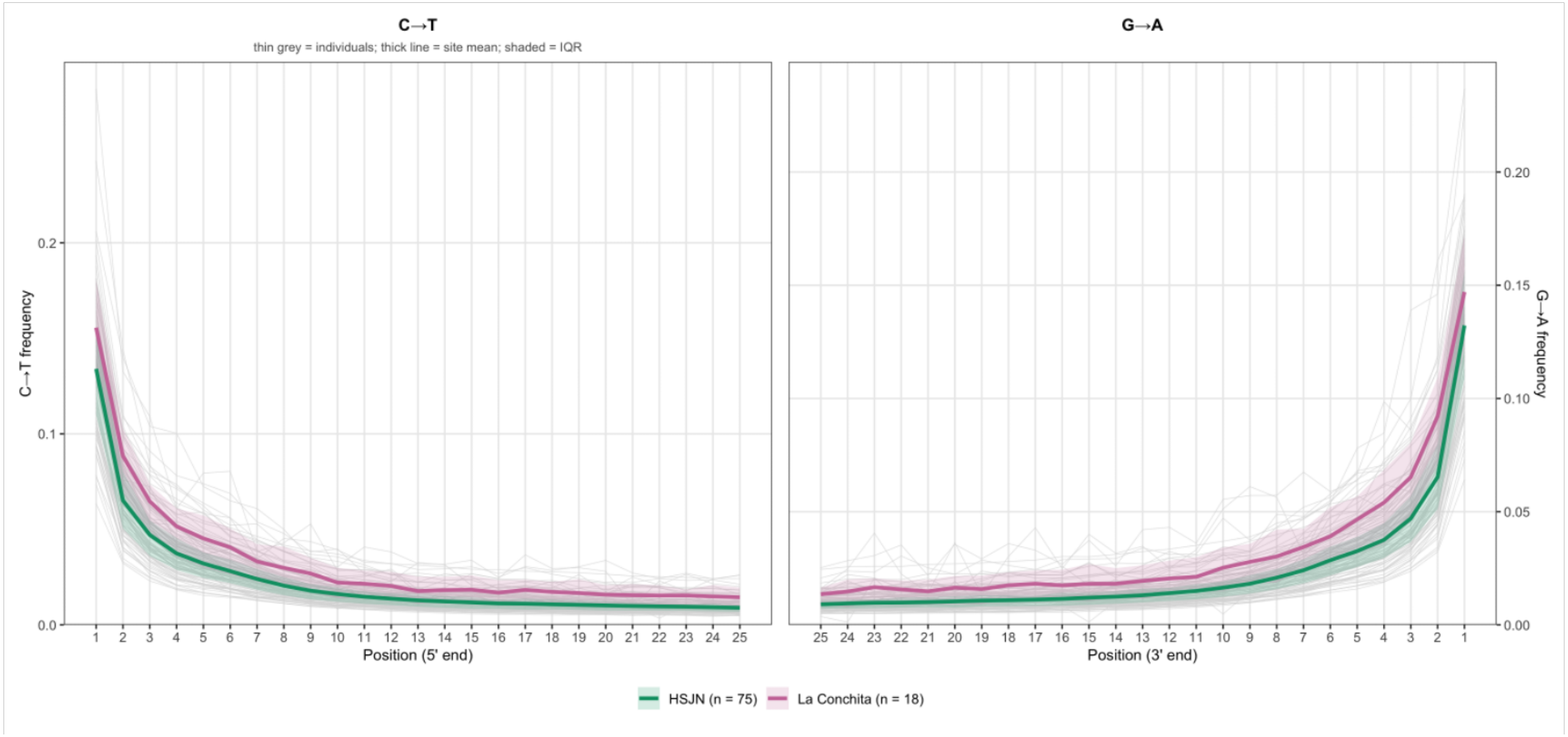


**Figure S17. Damage patterns for C→T (left) and G→A (right) substitutions in both sites**. Thin grey lines represent individual libraries; thick colored lines represent the mean per site; shaded bands denote the interquartile range. HSJN (green, n = 75) shows reduced deamination compared to La Conchita (pink, n = 18)

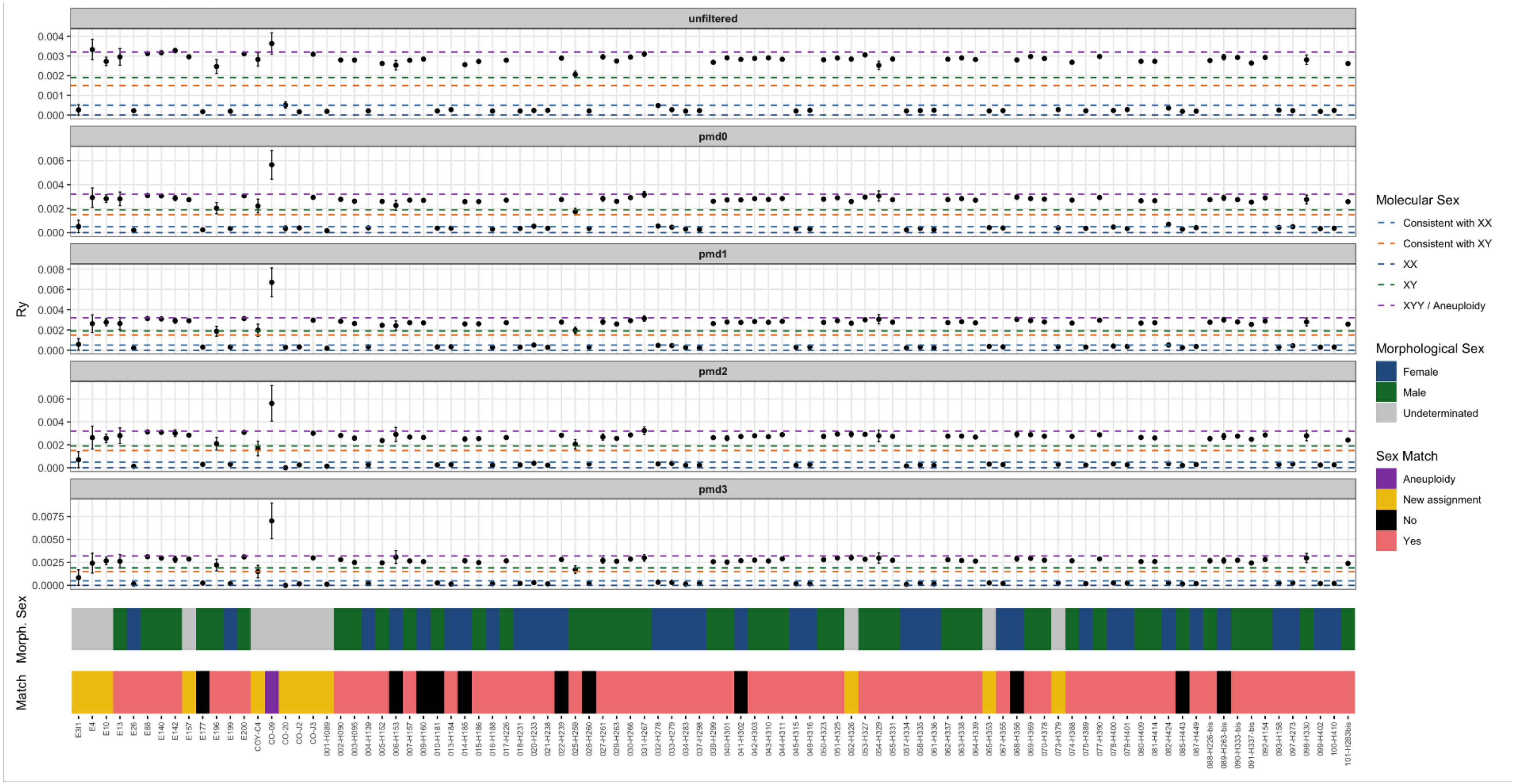


**Fig. S18. Molecular sex determination and evaluation across PMD filtering levels.** Scatter plots show the normalized Y-to-autosome read depth ratio ($R_y$) along with standard error bars for each library across five post-mortem damage (PMD) stringency levels (unfiltered, pmd0, pmd1, pmd2, and pmd3). Horizontal dashed lines indicate molecular sex classification thresholds (See methods), color-coded as shown in the legend.

Bottom heatmap tracks indicate the morphological sex and the concordance status between molecular and morphological assignments (Sex Match) for each library. Low-coverage libraries lacking reliable molecular assignment were excluded.

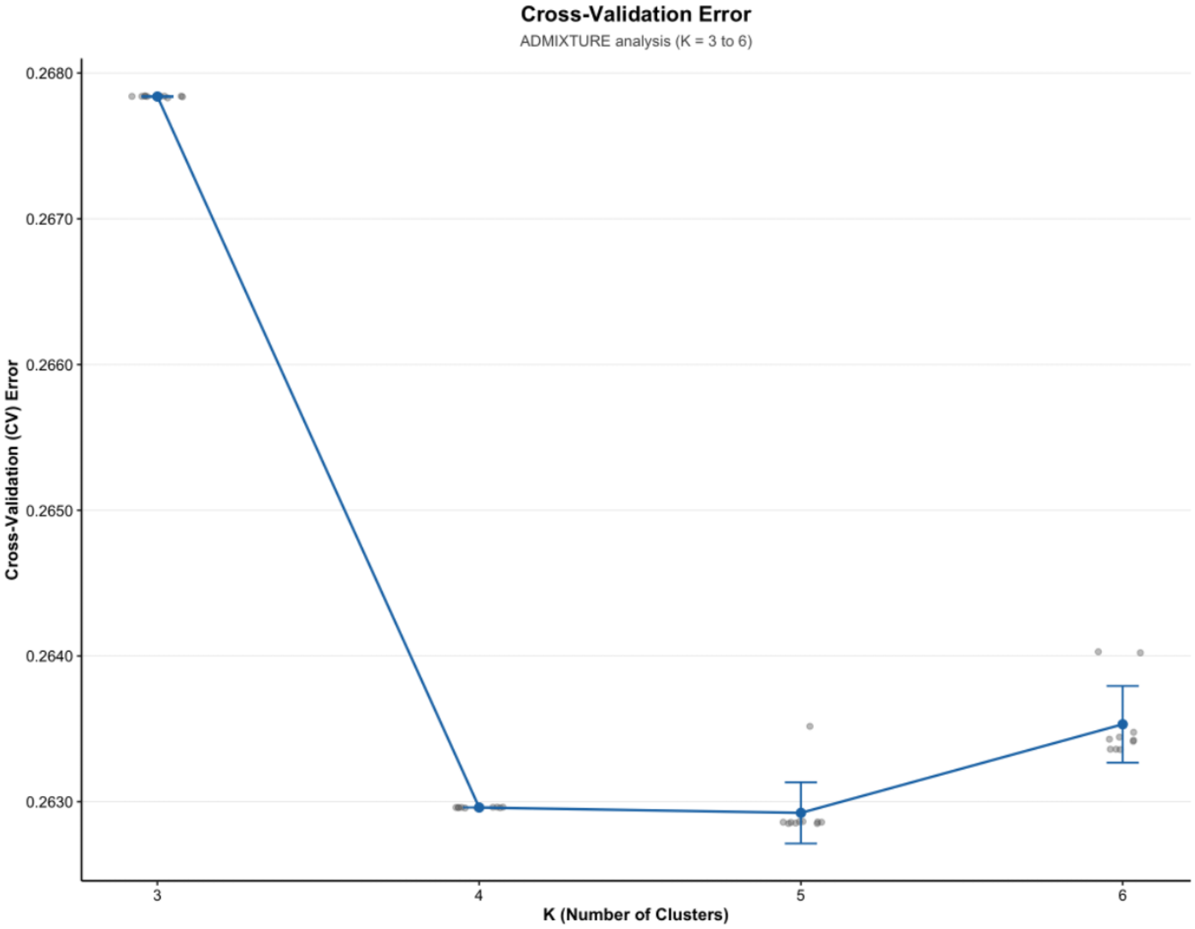


**Figure S19. Cross-validation (CV) error plot for ADMIXTURE analysis.** CV errors are plotted for each K value evaluated (K = 3 to 6). The lowest CV error was observed at K = **5**, which was selected as the optimal number of ancestral components for the main ADMIXTURE analysis.

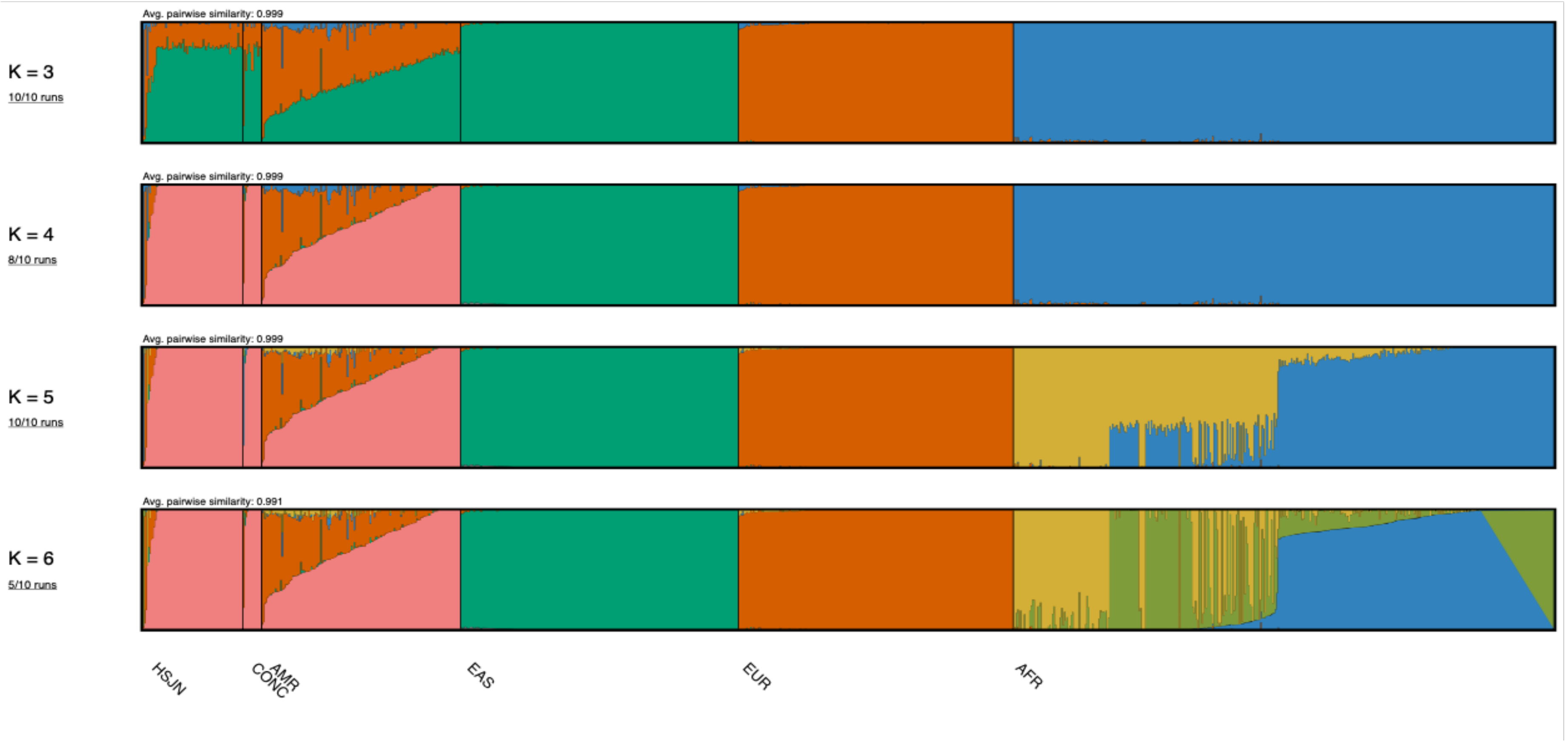


**Figure S20. Genetic structure for ancient individuals from HSJN and *La Conchita* and a global panel from the 1000 genomes project (K = 3 to K = 6).** Each vertical bar represents a single individual, with colored segments indicating the estimated proportion of ancestry from each inferred ancestral cluster. Modern reference populations from the 1000 Genomes Project are shown for comparison: AMR (Admixed Americans), EAS (East Asians), EUR (Europeans), and AFR (Africans). Colors represent ancestral components as follows: pink = AMR (Americans), green = EAS (East Asian), orange = EUR (European), yellow and blue = AFR (African).

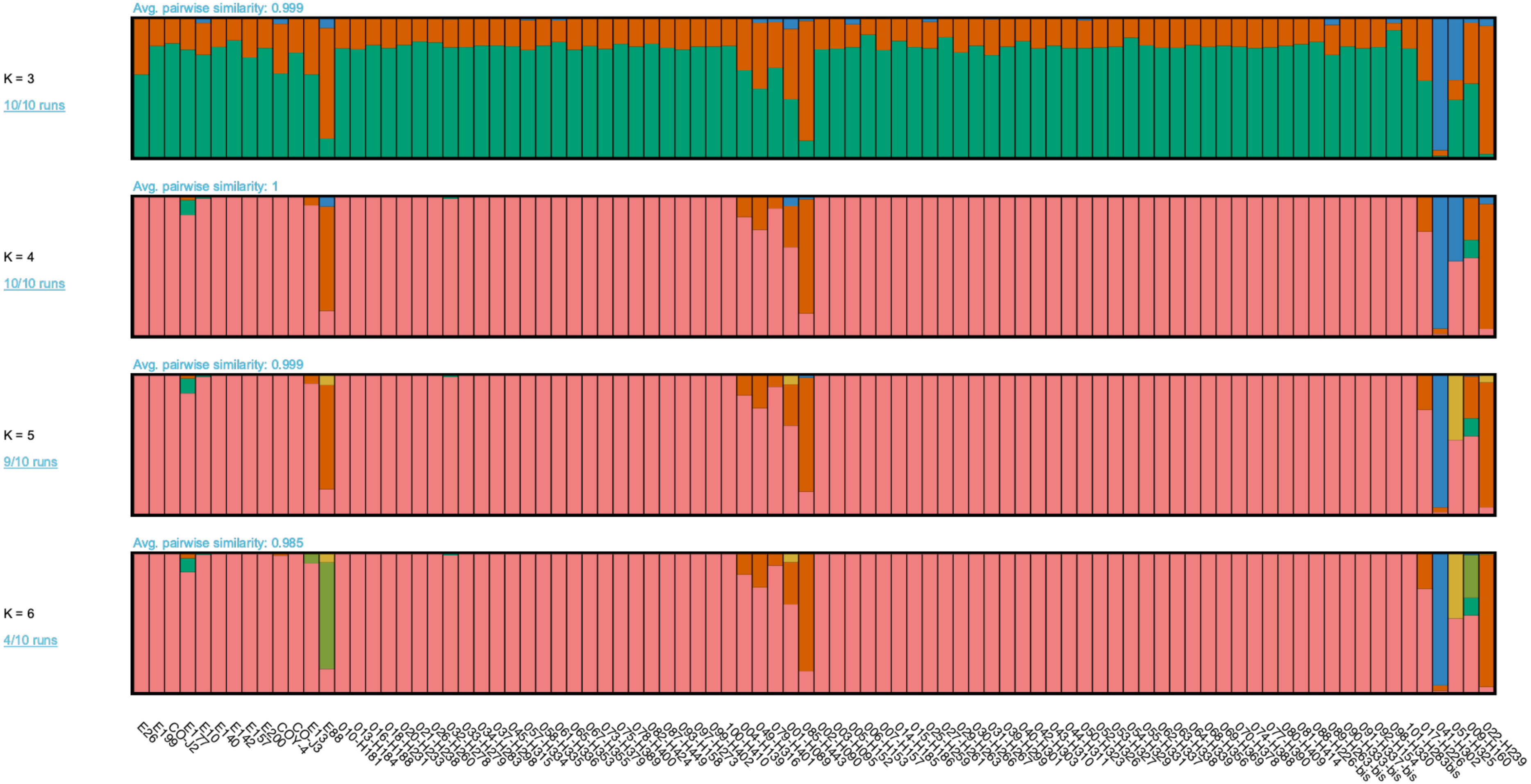


**Figure S21. Genetic structure for ancient individuals from HSJN and *La Conchita* by individual (K = 3 to K = 6).** ADMIXTURE plot showing only the ancient individuals from this study extracted from Figure S18. Each vertical bar represents a single individual, with colored segments indicating the estimated proportion of ancestry from each inferred ancestral cluster. Modern reference populations from the 1000

Genomes Project are shown for comparison: AMR (Admixed Americans), EAS (East Asians), EUR (Europeans), and AFR (Africans). Colors represent ancestral components as follows: pink = AMR (Americans), green = EAS (East Asian), orange = EUR (European), yellow and blue = AFR (African).

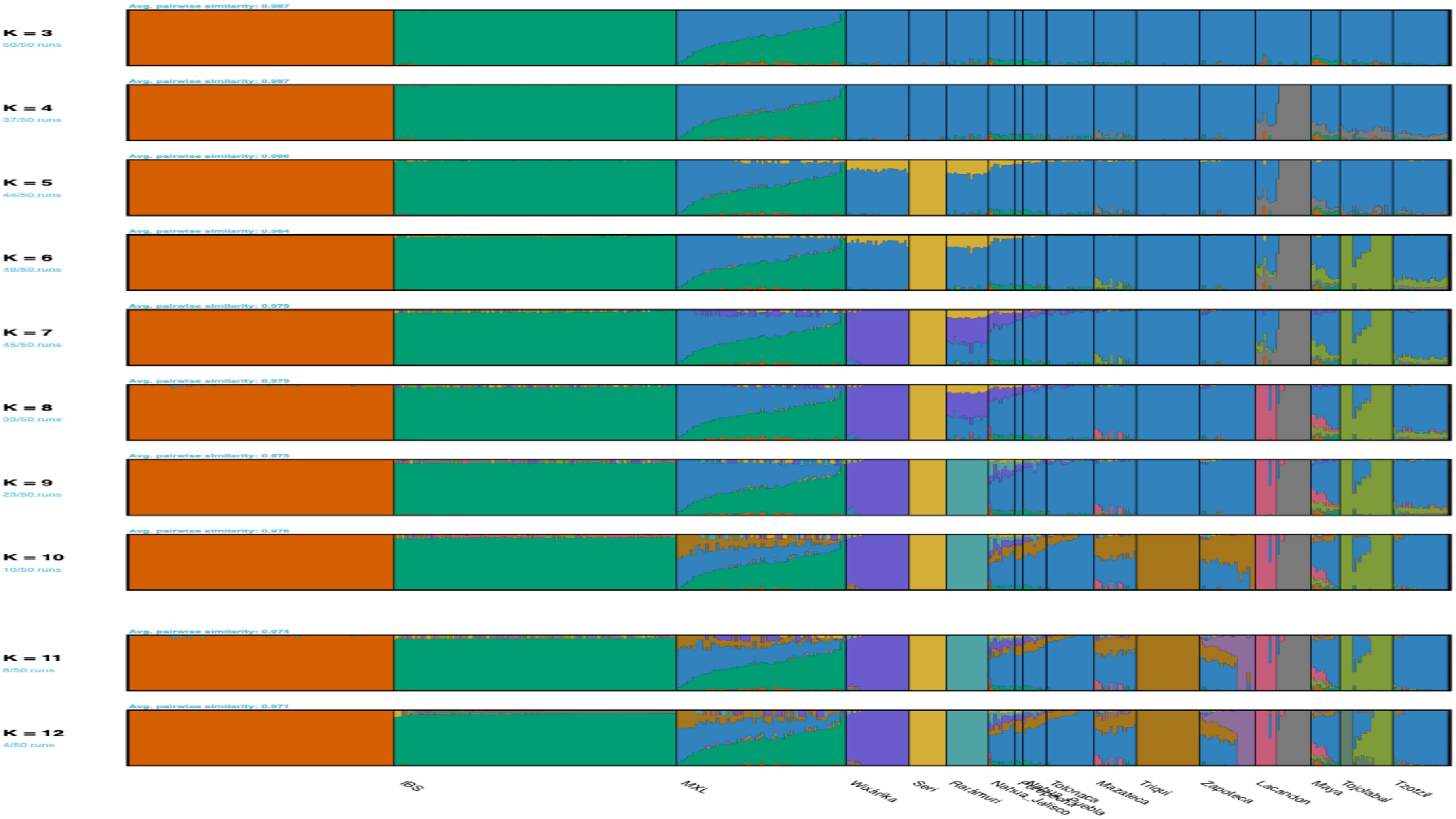


**Figure S22. Genetic structure for ancient individuals from** Native Mexican Diversity Panel **(K = 3 to K = 12).** Each vertical bar represents a single individual, with colored segments indicating the estimated proportion of ancestry from each inferred ancestral cluster. Modern reference populations from the Native Mexican Diversity Panel are shown for comparison.

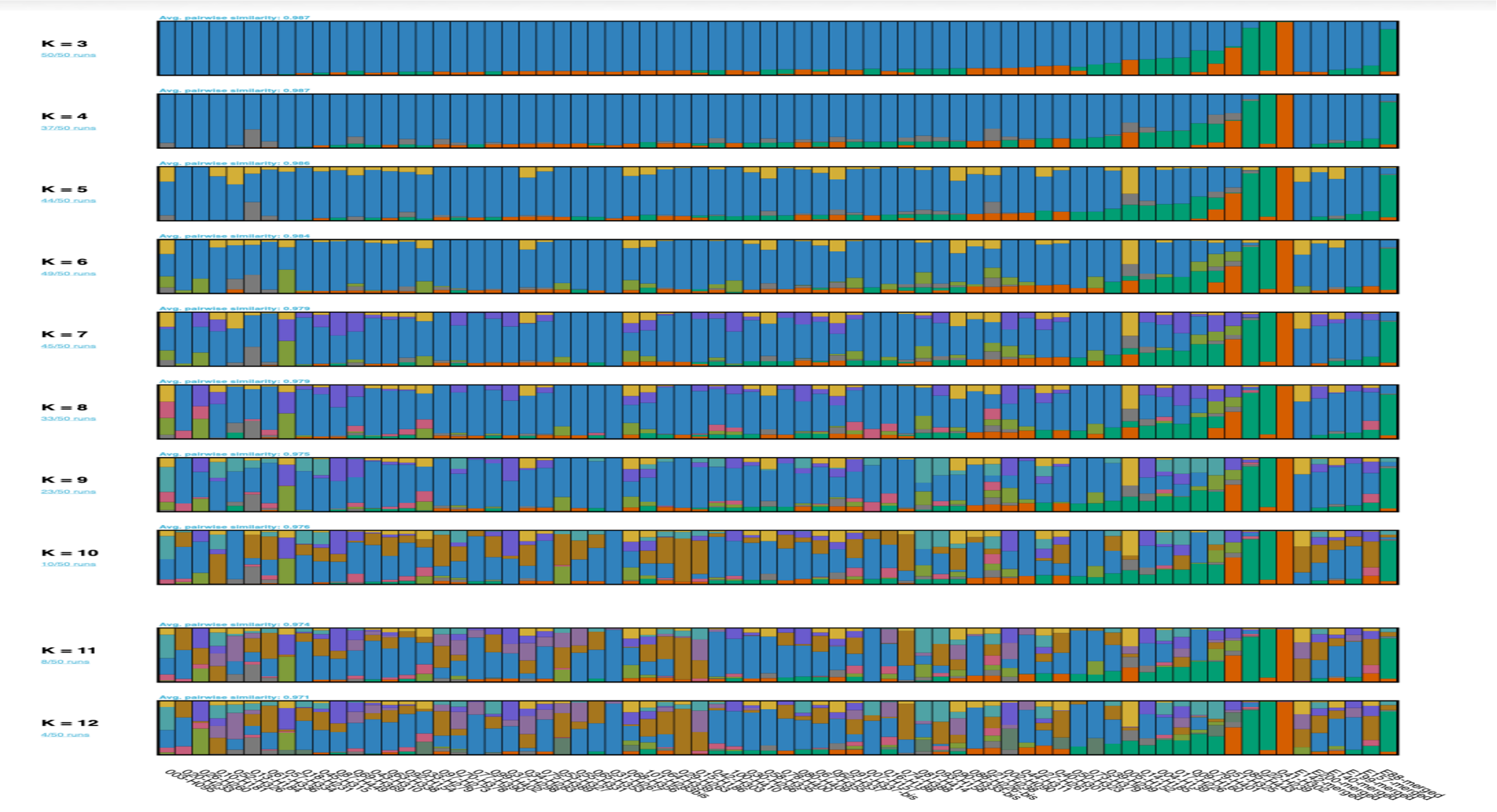


**Figure S23. Genetic structure for ancient individuals from** *La Conchita* and HSJN **(K = 3 to K = 12).** Each vertical bar represents a single individual, with colored segments indicating the estimated proportion of ancestry from each inferred ancestral cluster. Modern reference populations from the Native Mexican Diversity Panel are shown for comparison.

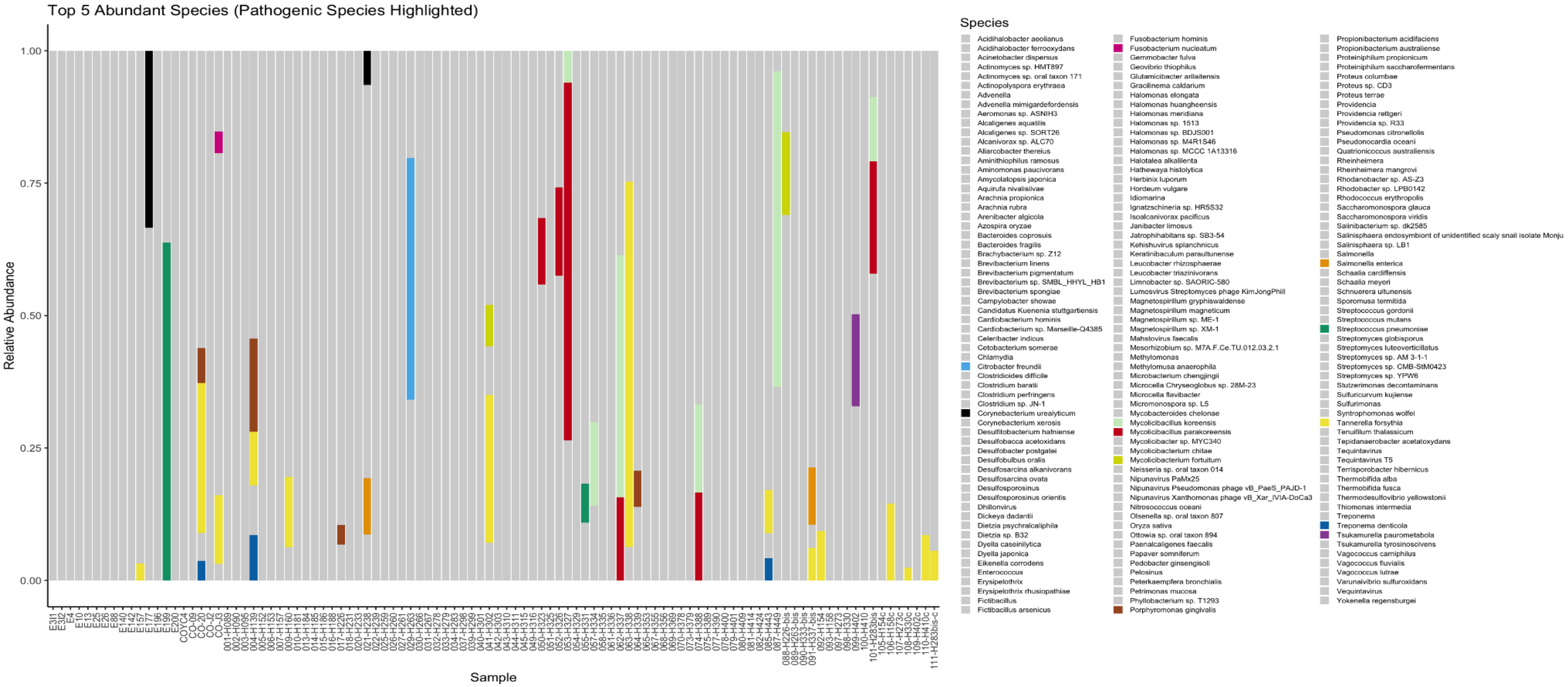



**Figure S24. Top 5 most abundant species in individuals from *La Conchita* and HSJN.** Stacked bar plot showing the relative abundance of the five most abundant species across individuals from *La Conchita* and HSJN. Each bar represents a single individual, and species are color-coded: pathogenic species are shown in color, while non-pathogenic species are shown in gray. The x-axis lists the individual samples, and the y-axis represents relative abundance.

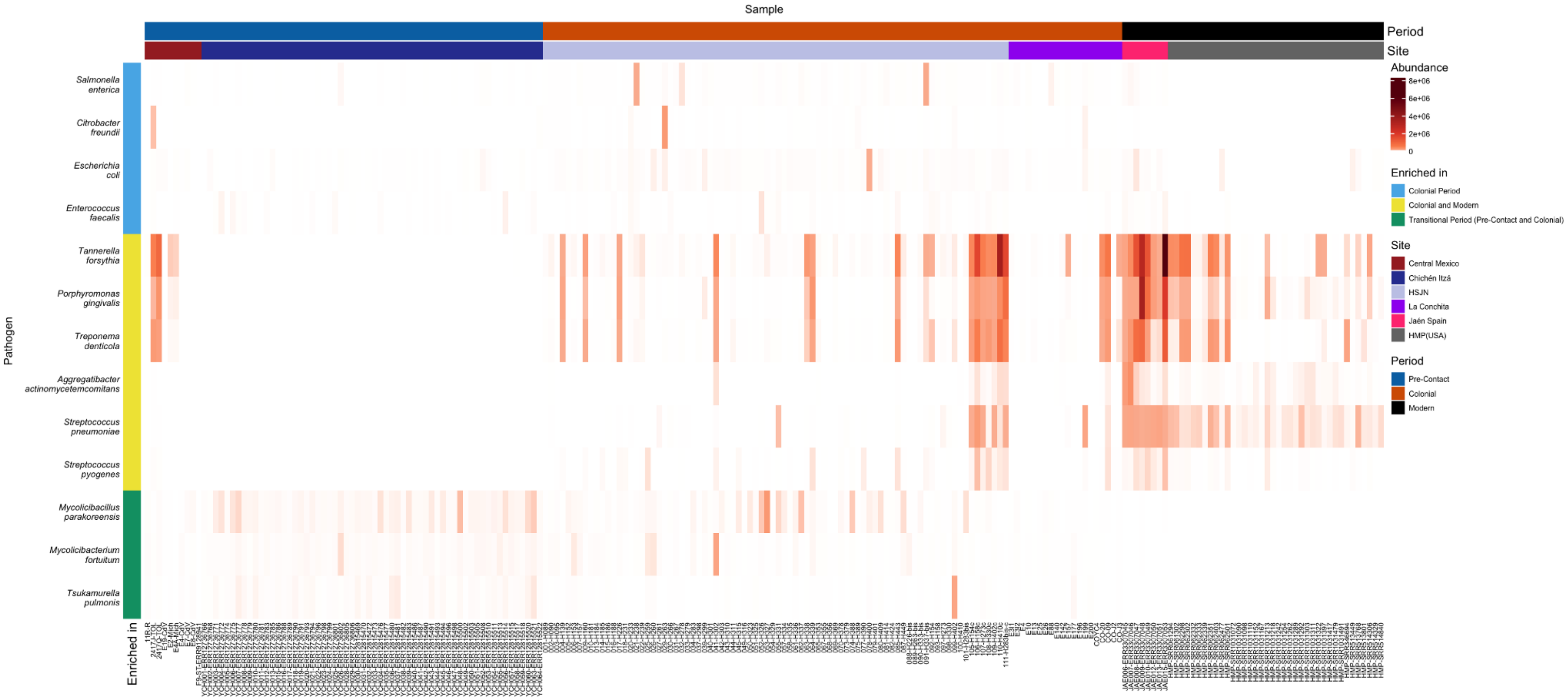


**Figure S25. Heatmap of normalized abundance of 13 differentially enriched pathogen species across individuals from different historical periods and sites.** The heatmap shows the normalized abundance (counts per million, CPM) of 13 pathogen species identified as differentially enriched between Pre-Hispanic, colonial (HSJN and *La Conchita*), and Modern periods using edgeR (glmQLFTest, FDR $< 0.05$). Each column represents an individual sample, grouped by historical period (Pre-Contact, colonial, and Modern) and archaeological site (Central Mexico, Chichén Itzá, HSJN, *La Conchita*, Jaén-Spain, and HMP-USA). Color intensity reflects abundance, ranging from white (low abundance) to dark red (high abundance), as indicated by the scale bar. Pathogens are organized on the y-axis according to their enrichment patterns based on differential abundance analysis: species enriched in the colonial period (*Salmonella enterica, Citrobacter freundii, Escherichia coli, Enterococcus faecalis*); species enriched in both colonial and Modern periods (*Streptococcus pneumoniae, Streptococcus pyogenes, Tannerella forsythia, Porphyromonas gingivalis, Treponema denticola, Aggregatibacter actinomycetemcomitans*); and species enriched in the Transitional period (Pre-Contact and colonial) (*Mycolicibacterium fortuitum, Mycolicibacillus parakoreensis, Tsukamurella pulmonis*). Samples are ordered by period and site as indicated in the top annotations.

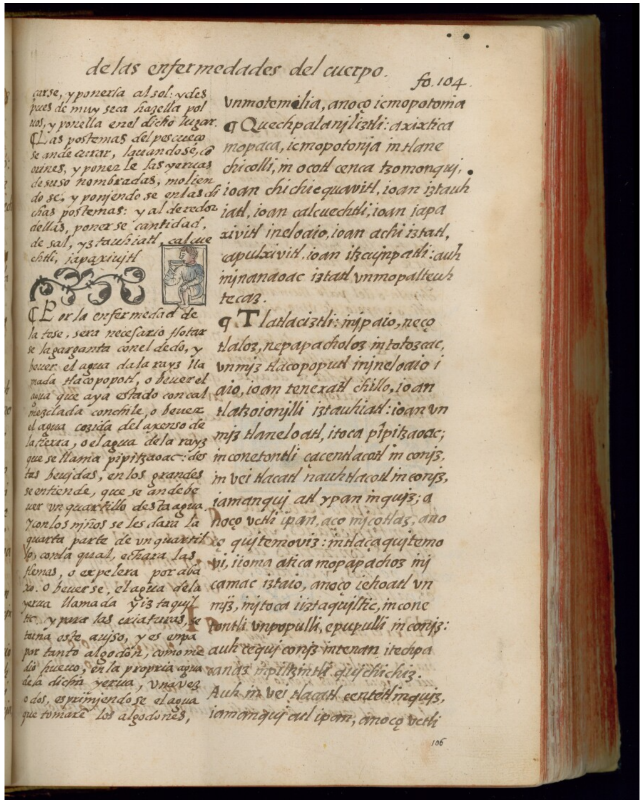

de las enfermedades del cuerpo.

fo. 104.

çarse, y ponerla al sol: y des
pues de muy seca hazella pol
uos, y ponella en el dicho lugar.
¶ Las postemas del pescueço
se an de curar, lauandose, cõ
orines, y poner le las yeruas
de suso nombradas, molien
do se, y ponjendo se en las di
chas postemas: y al derredor
dellas, poner se cantidad,
de sal, yztauhiatl, calcue
chtli, iapaxiujtl

¶ Por la enfermedad de
la tose, sera necesario flotar
se la garganta con el dedo, y
beuer el agua da la rayz lla
mada tlacopopotl, o beuer el
agua que aya estado con cal
mezclada con chile, o beuer
el agua cozida del axenso de
la tierra, o el agua de la rayz
que se llama pipitzaoac: des
tas beujdas, en los grandes
se entiende, que se an de be
uer vn quartillo desta agua.
Y con los njños se les dara la
quarta parte de vn quartil
lo, con la qual, echara las
flemas, o expelera por aba
xo. O beuer se, el agua de la
yerua llamada yiztaqujl
tic. y para las criaturas, se
terna este aujso, y es empa
par tanto algodón, como me
dio hueuo, en la propria agua
de la dicha yerua, vna vez
o dos, esprimjendo se el agua
que tomarẽ los algodones,

vnmotemilia, anoço ic mopotonia
¶ Quechpalanjliztli: axixtica
mopaca, ic mopotonja in tlane
chicolli, in ocotl cenca tzomonquj,
ioan chichicquavitl, ioan iztauh
iatl, ioan calcuechtli, ioan iapa
xivitl ineloaio, ioan achi iztatl,
capulxivitl, ioan itzcujnpatli: auh
injnanaoac iztatl vnmopalteuh
tecaz.

¶ Tlatlaciztli: injpaio, neço
tlaloz, nepapacholoz in totozcac,
vnmjz tlacopoputl injneloaio i
aio, ioan tenexatl chillo, ioan
tlatzoionjlli iztauhiatl: ioan vn
mjz tlaneloatl, itoca pîpitzaoac;
in conetontli çacentlacotl in conjz,
in vei tlacatl nauhtlacotl in conjz,
iamanquj atl ypan in qujz; a
noço vctli ipan, aço mjçotlaz, ano
ço qujtemoviz: in tlaça qujtemo
vi, iioma atica mopapachoz inj
camac iztaio, anoço iehoatl vn
mjz, injtoca iiztaqujltic, in cone
tontli vnpopulli, epupulli in conjz:
auh cequj conjz in tenan itechpa
canaz in piltzintli qujchichiz.
Auh in vei tlacatl centetl in qujz,
iamanquj atl ipan, anoço vctli

106

and set it in the sun; and once it has become very dry, make it into a powder it and apply it on the [infected] spot.

<u>Abscesses on the neck </u>should be healed by washing them with urine and applying the herbs mentioned above on them: grinding [the herbs], putting them on these abscesses, and placing an amount of salt around [the abscesses], [as well as] *iztauhyatl, calcuechtli, [and] yapaxihuitl*.[1]

<u>For the illness of coughing</u>, it will be necessary to rub the throat with one’s finger and drink the water [infusion] of the root called *tlacopopotl*, to drink water steeped with quicklime and mixed with chile, or to drink water boiled with native wormwood or the water [infusion] of the root called *pitzahuac*. Regarding these infusions, it is understood that adults should drink one pint of this water, while children should be given one-fourth of a pint; and this will help them cough out the phlegm or expel it from below. Or [one should] drink the water [infusion] of the herb called *iztaquiltic*. And for babies, one should heed this advice: that is, soak a piece of cotton—the size of half an egg—in the same water [infusion] of this herb, once or twice, squeezing out the water that has been absorbed by the pieces of cotton

1. *iztauhyatl*, *calcuechtli*, [and] *yapaxihuitl*: respectively, wormwood, soot, and (perhaps) a variety of amaranth root. See A&D, bk. 10, 149n9. The Spanish text fails to include the *capulxihuitl* (*capulxivitl*) plant, which appears in the Nahuatl column as *capulxivitl*.↩

**Fig. S26. Description of illness of coughing in Florentine Codex.** Sahagún, Bernardino de, Antonio Valeriano, Alonso Vegerano, Martín Jacobita, Pedro de San Buenaventura, Diego de Grado, Bonifacio Maximiliano, Mateo Severino, et al. *General History of the Things of New Spain: Books 1–11.* Translated from Spanish to English by León García Garagarza. Available at Digital Florentine Codex/Códice Florentino Digital, edited by Kim N. Richter, Alicia Maria Houtrouw, Kevin Terraciano, Jeanette Peterson, Diana Magaloni, and Lisa Sousa, bk. 10, fol. 104r. Los Angeles: Getty Research Institute, 2023. https://florentinecodex.getty.edu/en/book/10/folio/104r?spTexts=&nhTexts= . Accessed 2 January 2024.

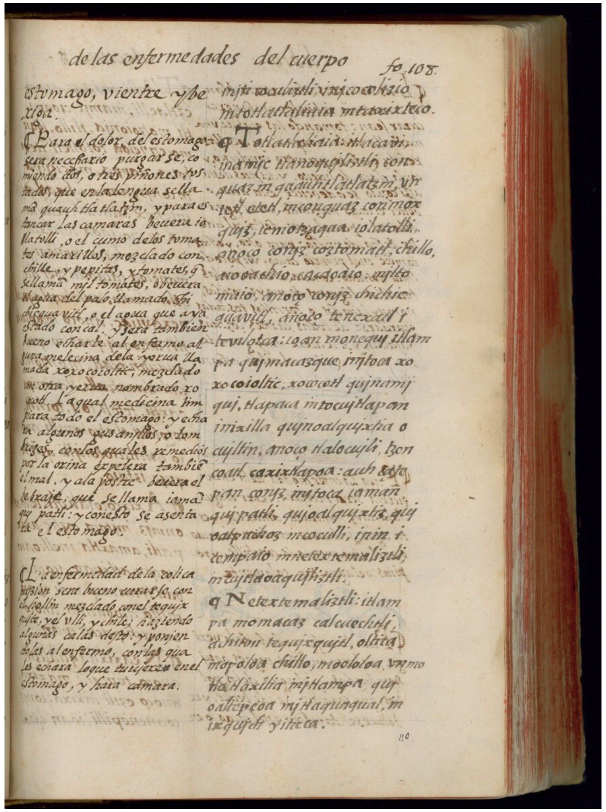

de las enfermedades del cuerpo fo. 108.

estomago, vientre y be
xiga.

¶ Para el dolor, del estomago:
sera necessario purgarse, co
mjendo dos, o tres piñones tos
tados, que en la lengua se lla
mã quauhtlatlatzin, y para es
tancar las camaras beuera io
llatolli, o el cumo de los toma
tes amarillos, mezclado con
chille, y pepitas, y tomates, q̃
se llamã mjltomates, o beuera
el agua del palo llamado chi
chicquavitl, o el agua que aya
estado con cal. y sera tambien
bueno echarle al enfermo al
guna melecina de la yerua lla
mada xoxocoioltic, mezclado
con otra yerua nombrado xo
cocotl. La qual medicina lim
piara todo el estomago: y echa
ra algunos gusanjllos, o lom
brizes, con los quales remedios
por la orina expelera tambiẽ
el mal. y a la postre beuera el
bebraje, que se llama iamã
quj patli: y con esto se asenta
ra el estomago.

¶ La enfermedad de la colica
passion sera bueno curarse con
el hollin mezclado con el tequjx
qujte, y el vlli, y chile; haziendo
algunas calas desto: y ponjen
dolas al enfermo, con las qua
les echara lo que tuujere en el
estomago, y hara camara.

injti cocoliztli, injcocolizio
in totlatlaliaia in taxixteco.

¶ Totlatlaliaia: itlacavi,
inamjc tlanoqujliztli, con
quaz in quauhtlatlatzin, vn
tetl, etetl, in conquaz conmox
qujz, ic motzaqua iolatolli,
anoço conjz coztomatl, chillo,
aioachio, cacaoaio, mjlto
maio, anoço conjz chichic
quavitl, anoço tenexatl i
tevilotca: ioan monequj itlam
pa qujmacazque, injtoca xo
xocoioltic, xococotl qujnamj
quj, tlapaca in tocujtlapan
injxilla qujnoalqujxtia o
cujltin, anoço tlalocujli, tzon
coatl, caxixtlapoa: auh çate
pan conjz, injtoca iaman
quj patli, qujoalqujxtiz, quj
oalpachoz in cocolli, inin i
cempaio in netextemaliztli,
in cujtlaoaqujliztli.

¶ Netextemaliztli: itlam
pa momacaz calcuechtli,
achiton tequjxqujtl, oltica
mopoloa chillo, moololoa, vnmo
tlatlaxilia injtlampa quj
oaltepeoa injtlaquaqual, in
ixqujch yiticca.

110

**the stomach, abdomen, and bladder**

For a <u>stomach ache</u>, it will be necessary to purge oneself by eating two or three toasted pine nuts, which are called in the [Mexican] language *cuauhtlatlatzin*. And to stop <u>diarrhea</u>, [the patient] will drink *yollatolli* or the juice of yellow tomatoes mixed with chile, gourd seeds, and tomatoes called *miltomates*; or [the sick person] will drink the water [infusion] of the wood called *chichiccuahuitl* or water that has been mixed with quicklime. And it will also be good to give the sick person some medicine made from the herb called *xoxocoyoltic*, mixed with another herb called *xococotl*; and this medicine will clean out the whole stomach and will expel some little worms or tapeworms. And [this person] will also expel the sickness through his or her urine with these remedies. And after all this, [the sick person] will drink the concoction called *yamanqui pahtli*, and the stomach will settle down with this.

For the <u>illness of colic</u>, it will be good to heal oneself by mixing soot with *tequixquite*, *olli*, and chile, making some suppositories out of these [ingredients], and administering them to the patient, which will cause [this person] to expel what he might have in his stomach and to have a bowel movement.

**Figure S27. Description of enteric diseases in Florentine Codex.** Sahagún, Bernardino de, Antonio Valeriano, Alonso Vegerano, Martín Jacobita, Pedro de San Buenaventura, Diego de Grado, Bonifacio Maximiliano, Mateo Severino, et al. *General History of the Things of New Spain:*

*Books 1–11.* Translated from Spanish to English by León García Garagarza. Available at Digital Florentine Codex/Códice Florentino Digital, edited by Kim N. Richter, Alicia Maria Houtrouw, Kevin Terraciano, Jeanette Peterson, Diana Magaloni, and Lisa Sousa, bk. 10, fol. 108r. Los Angeles: Getty Research Institute, 2023. https://florentinecodex.getty.edu/en/book/10/folio/108r?spTexts=&nhTexts= . Accessed 2 January 2024.

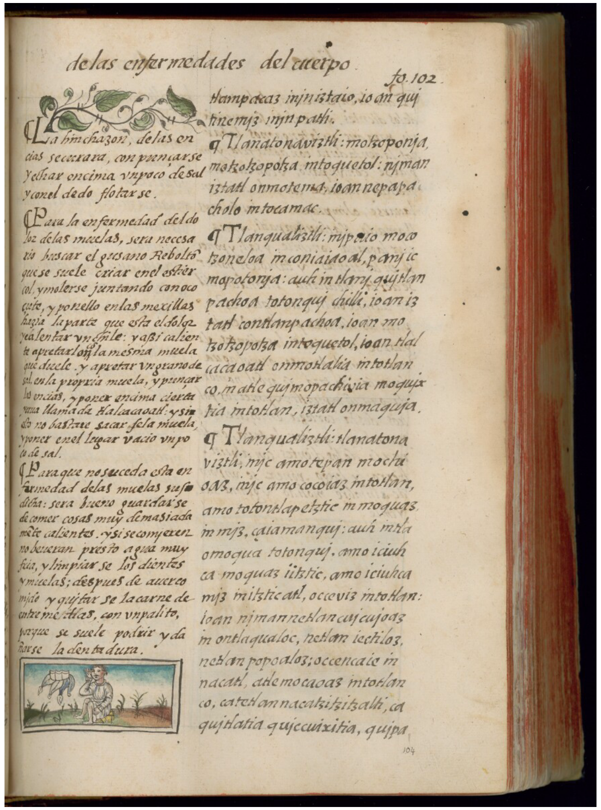

de las enfermedades del cuerpo.

fo. 102.

¶ La hinchazon, delas en
cias securara, con punçarse
y echar encima vn poco de sal
y conel dedo flotarse.

¶ Para la enfermedad del do
lor delas muelas, sera necesa
rio buscar el gusano Rebolto
que se suele criar enel estier
col, y molerse juntando con oco
çute, y ponello enlas mexillas
hazia la parte que esta el dolor
y calentar vn chile: y aßi calien
te apretarlo cō la mesma muela
que duele. y apretar vn grano de
sal. en la propria muela, y punçar
las encias, y poner encima cierta
yerua llamada tlalcacaoatl: y si
esto no bastare sacar se la muela,
y poner enel lugar vacio vn po
co de sal.

¶ Para que no suceda esta en
fermedad delas muelas suso
dicha: sera bueno guardarse
de comer cosas muy demasiada
mēte calientes. y si se comjeren
no beueran presto agua muy
fria, y limpiar se los dientes
y muelas; despues de auer co
mjdo y qujtar se la carne de
entremedias, con vn palito,
porque se suele podrir y da
ñarse la dentadura.

tlampacaz injn iztaio, ioan quj
tinemjz injn patli.

¶ Tlanatonaviztli: motzoponja,
motzotzopotza intoquetol: njman
iztatl onmotema, ioan nepapa
cholo intocamac.

¶ Tlanqualiztli: injpaio moco
tzoneloa in coniaiaoal, panj ic
mopotonja: auh in tlanj qujtlan
pachoa totonquj chilli, ioan iz
tatl contlanpachoa, ioan mo
tzotzopotza intoquetol, ioan tlal
cacaoatl onmotlalia intotlan
co, in atle qujmopachivia moqujx
tia intotlan, iztatl onmaquja.

¶ Tlanqualiztli: tlanatona
viztli, injc amo tepan mochi
oaz, injc amo cocoiaz intotlan,
amo totontlapetztic in moquaz,
in mjz, çaiamanquj: auh intla
omoqua totonquj. amo iciuh
ca moquaz iitztic, amo iciuhca
mjz in itztic atl, occeviz intotlan:
ioan njman netlancujcujoaz
in ontlaqualoc, netlan iectiloz,
netlanpopoaloz; occencaie in
nacatl, atle mocaoaz intotlan
co, ca tetlannacatzitzitzalti, ca
qujtlatia qujccuixitia, qujpa

104

Swelling of the gums will be cured by piercing them, putting a little bit of salt on them, and rubbing them with one’s finger.

For the ailment of a <u>toothache</u>, it will be necessary to seek out the swirling worm that usually breeds in manure, grind it up, mix it with *ocotzote*, and put it on the cheeks around the aching area; and heat up a chile, and when it is hot, press it on the very tooth that is hurting, press a grain of salt on the tooth itself, pierce the gums, and put a certain herb called *tlalcacahuatl* on them. And if this is not enough, the tooth should be extracted, and a little bit of salt should be put in the empty cavity.

To prevent this illness of the teeth described above, it will be good to abstain from eating things that are too hot; and if they are eaten, one should not immediately drink water that is very cold. And teeth and molars should be cleaned after having a meal, and meat should be removed from in between [the teeth] with a little stick, because it often rots and damages the teeth.

**Figure S28. Description of an oral disease in Florentine Codex.** Sahagún, Bernardino de, Antonio Valeriano, Alonso Vegerano, Martín Jacobita, Pedro de San Buenaventura, Diego de Grado, Bonifacio Maximiliano, Mateo Severino, et al. *General History of the Things of New Spain: Books 1–11.* Translated from Spanish to English by León García Garagarza. Available at Digital Florentine Codex/Códice Florentino Digital, edited by

Kim N. Richter, Alicia Maria Houtrouw, Kevin Terraciano, Jeanette Peterson, Diana Magaloni, and Lisa Sousa, bk. 10, fol. 102r. Los Angeles: Getty Research Institute, 2023. https://florentinecodex.getty.edu/en/book/10/folio/102r?spTexts=&nhTexts= . Accessed 2 January 2024.

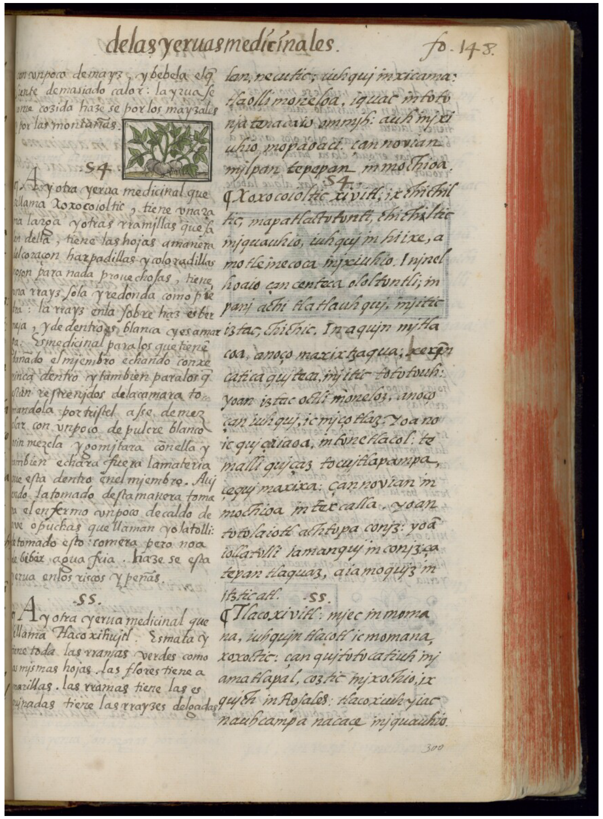

delas yeruas medícínales. fo. 148.

con vnpoco de mayz, y bebela el q̄
siente demasiado calor: la yrua se
come cozida haze se por los mayzales
y por las montañas.

.54.

Ay otra yerua medicinal que
se llama Xoxocoioltic, tiene vna ra
ma larga y otras rramjllas que sa
len della, tiene las hojas a manera
del coraçon harpadillas y coloradillas
no son para nada prouechosas, tiene,
vna rrayz sola y redonda como pie
dra: la rrayz en la sobre haz es ber
meja, y de dentro es blanca y es amar
ga. Es medicinal para los que tienē
dañado el mjembro echando con xe
rinca dentro y tambien para los q̄
estan restrenjdos de la camara to
mandola por tristel a sse de mez
clar con vn poco de pulcre blanco
o sin mezcla y gomjtara cō ella y
tambien echara fuera la materia
que esta dentro en el mjembro. Auj
endo la tomado desta manera toma
ra el enfermo vn poco de caldo de
ave o puchas que llaman yolatolli:
[illegible]tomado esto: comera pero no a
de biber agua fria. haze se esta
yerua en los riscos y peñas.

.55.

Ay otra yerua medicinal que
se llama Tlacoxihujtl. Es mata y
tiene toda las rramas verdes como
las mjsmas hojas. las flores tiene a
marillas. las rramas tiene las es
qujnadas tiene las rrayzes delgadas

lan, necutic; iuhquj in xicama:
tlaolli moneloa, iquac in toto
nja tenacaio ommjh: auh inj xi
uhio mopaoaci. çan novian
mjlpan tepepan in mochioa.

.54.

¶ Xoxocoioltic xivitl; ixchichil
tic, mapatlactotonti, chichiltic
injquauhio, iuhquj in hiixe, a
motle inecoca injxiuhio. Injnel
hoaio çan centeca ololtontli; in
panj achi tlatlauhquj, injitic
iztac, chichic. In aqujn mjtla
coa, anoço maxixtzaqua; xerḡn
catica qujteca, injitic tototouh:
yoan iztac octli moneloz, anoço
çan iuhquj, ic mjçotlaz. Yoa no
ic qujçaiaoa, intonetlacol: te
malli qujçaz tocujtlapampa,
çequj maxixa: çan novian in
mochioa in texcalla. yoan
totolaiotl achtopa conjz: yoā
iollatolli iamanquj in conjz: ça
tepan tlaquaz, aiamo qujz in
itztic atl.

.55.

¶ Tlacoxivitl: mjec in moma
na, iuhqujn tlacotl ic momana,
xoxoctic: çan qujtotocatiuh inj
amatlapal, coztic injxochio, ix
qujch in Rosales: tlacoxiuhyiac
nauhcampa nacaçe injquauhio.

300

with a little bit of maize, and someone who has a <u>fever</u> drinks it. The herb is eaten cooked. It grows around the maize fields and in the mountains.

.54. There is another medicinal herb that is called *xoxocoyoltic*. It has one long stalk and other little branches that sprout from it. Its leaves are heart shaped, somewhat serrated, and reddish. They are completely useless. It has a single root that is round like a stone. The root is red on the surface and white inside, and it is bitter. It is medicinal for those who have <u>injured their [genital] member</u>, when it is injected inside with a syringe; and [it is] also [medicinal] for those who are <u>constipated</u>, when it is administered as an enema. It should be mixed with a little bit of white pulque, or else without mixing it, and it will make [the patient] vomit. And he will also expel the matter that is inside the member. Having taken it in this way, the sick person will drink a bit of poultry broth or the porridge that they call *yollatolli*. Having drunk this, the patient will eat; but this person should not drink cold water. This herb grows on the cliffs and crags.

.55. There is another medicinal herb that is called *tlacoxihuitl*. It is a shrub, and all of its branches are green, like the leaves themselves. It has yellow flowers. Its branches have square corners. Its roots are thin

**Figure S29. Description of fever and other diseases in Florentine Codex.** Sahagún, Bernardino de, Antonio Valeriano, Alonso Vegerano, Martín Jacobita, Pedro de San Buenaventura, Diego de Grado, Bonifacio Maximiliano, Mateo Severino, et al. *General History of the Things of New Spain: Books 1–11.* Translated from Spanish to English by León García Garagarza. Available at Digital Florentine Codex/Códice Florentino

Digital, edited by Kim N. Richter, Alicia Maria Houtrouw, Kevin Terraciano, Jeanette Peterson, Diana Magaloni, and Lisa Sousa, bk. 11, fol. 148r. Los Angeles: Getty Research Institute, 2023. https://florentinecodex.getty.edu/en/book/11/folio/148r?spTexts=&nhTexts= . Accessed 2 October 2026.

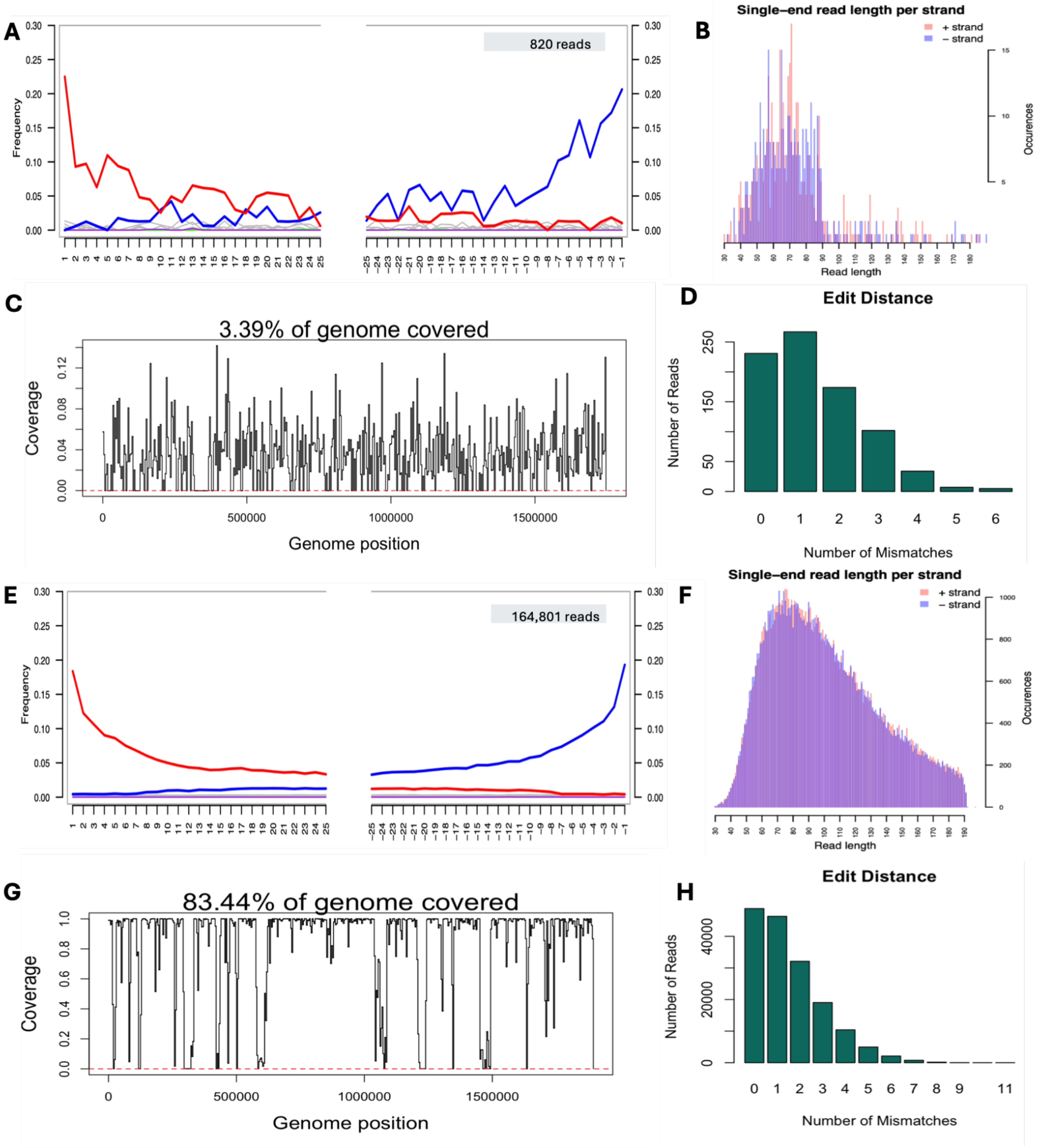


**Fig. S30. Ancient authentication of *Streptococcus pyogenes* in individual 025-H259 (HSJN).** Mapping features of the pre-enrichment (A to D) and of the final assembly combining pre- and post-enrichment libraries (E to H). (A and E) Cytosine deamination frequency at read ends. Red, C-to-T at the 5′ end; blue, G-to-A at the 3′ end. Mapped reads are indicated. (B and F) Read length distribution by strand. (C and G) Breadth of genome coverage (pre-enrichment, 3.39%; post-enrichment, 83.44%). (D and H) Edit distance to closely related contemporary genomes; ancient pathogens are defined as those with a maximum mismatch frequency of ≤2.

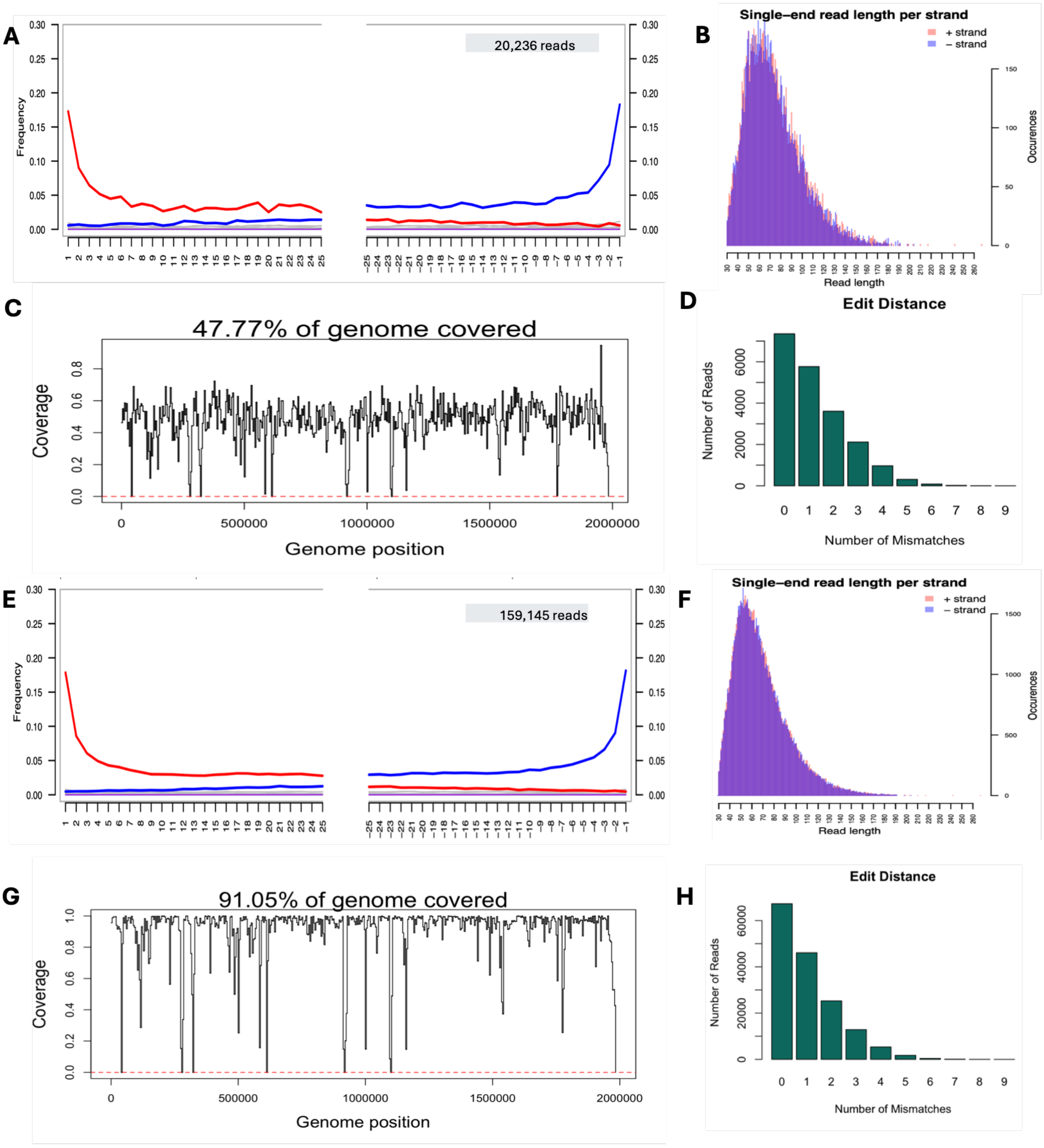



**Fig. S31. Ancient authentication of *Streptococcus pneumoniae* in individual E199 (La Conchita).** Mapping features of the pre-enrichment (A to D) and of the final assembly combining pre- and post-enrichment libraries (E to H). (A and E) Cytosine deamination frequency at read ends. Red, C-to-T at the 5′ end; blue, G-to-A at the 3′ end. Mapped reads are indicated. (B and F) Read length distribution by strand. (C and G) Breadth of genome coverage (pre-enrichment, 13.52%; post-enrichment, 88.99%). (D and H) Edit distance to closely related contemporary genomes; ancient pathogens are defined as those with a maximum mismatch frequency of ≤2.

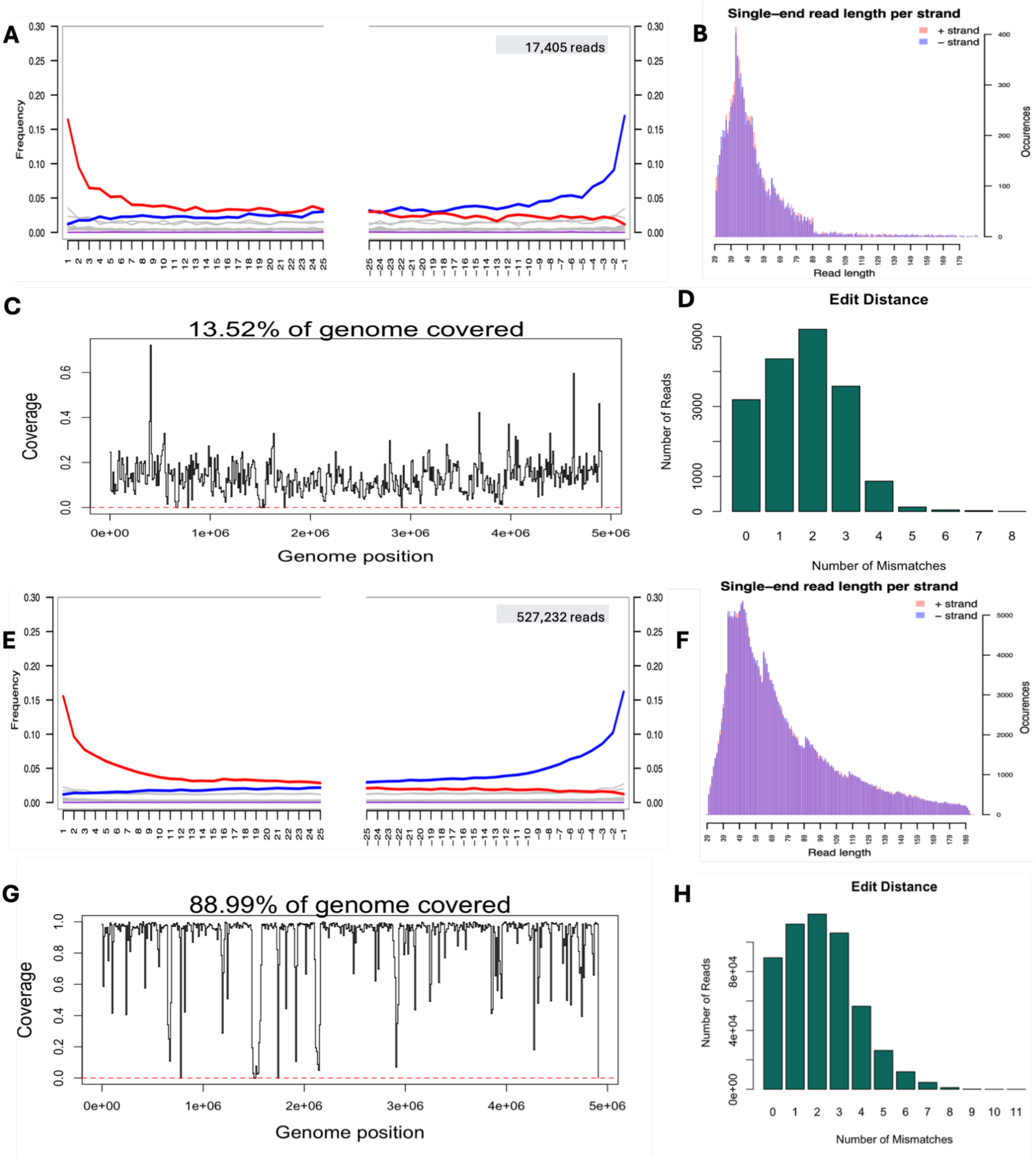


**Fig. S32. Ancient authentication of *Citrobacter freundii* in individual 029-H263 (HSJN).** Mapping features of the pre-enrichment (A to D) and of the final assembly combining pre- and post-enrichment libraries (E to H). (A and E) Cytosine deamination frequency at read ends. Red, C-to-T at the 5′ end; blue, G-to-A at the 3′ end. Mapped reads are indicated. (B and F) Read length distribution by strand. (C and G) Breadth of genome coverage (pre-enrichment, 13.52%; post-enrichment, 88.99%). (D and H) Edit distance to closely related contemporary genomes; ancient pathogens are defined as those with a maximum mismatch frequency of ≤2.

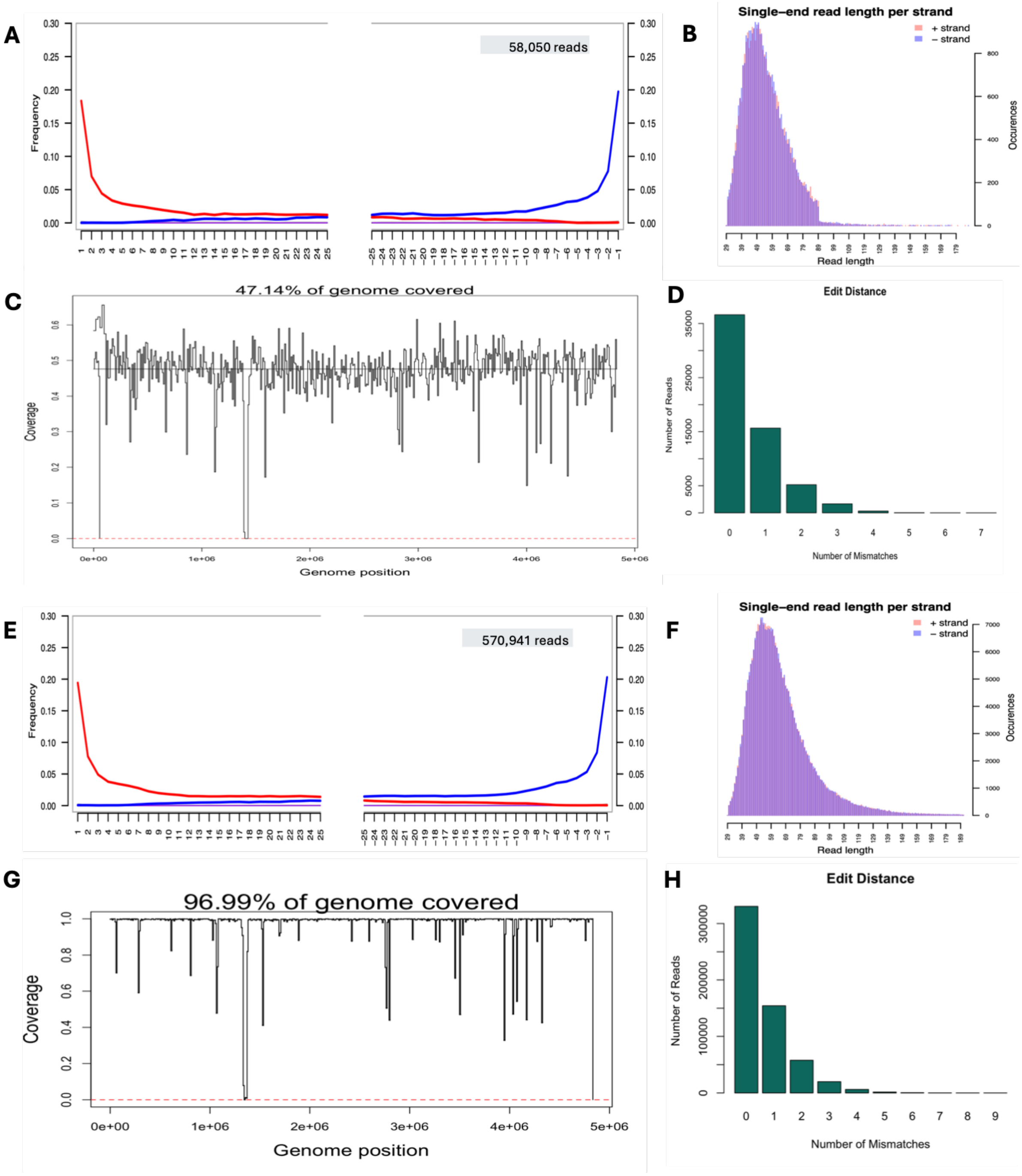


**Fig. S33. Ancient authentication of *Salmonella enterica* subsp. *enterica* Paratyphi C in individual 021-H238 (HSJN).** Mapping features of the pre-enrichment (A to D) and of the final assembly combining pre- and post-enrichment libraries (E to H). (A and E) Cytosine deamination frequency at read ends. Red, C-to-T at the 5′ end; blue, G-to-A at the 3′ end. Mapped reads are indicated. (B and F) Read length distribution by strand. (C and G) Breadth of genome coverage (pre-enrichment, 47.14%; post-enrichment, 96.99%). (D and H) Edit distance to closely related contemporary genomes; ancient pathogens are defined as those with a maximum mismatch frequency of ≤2.

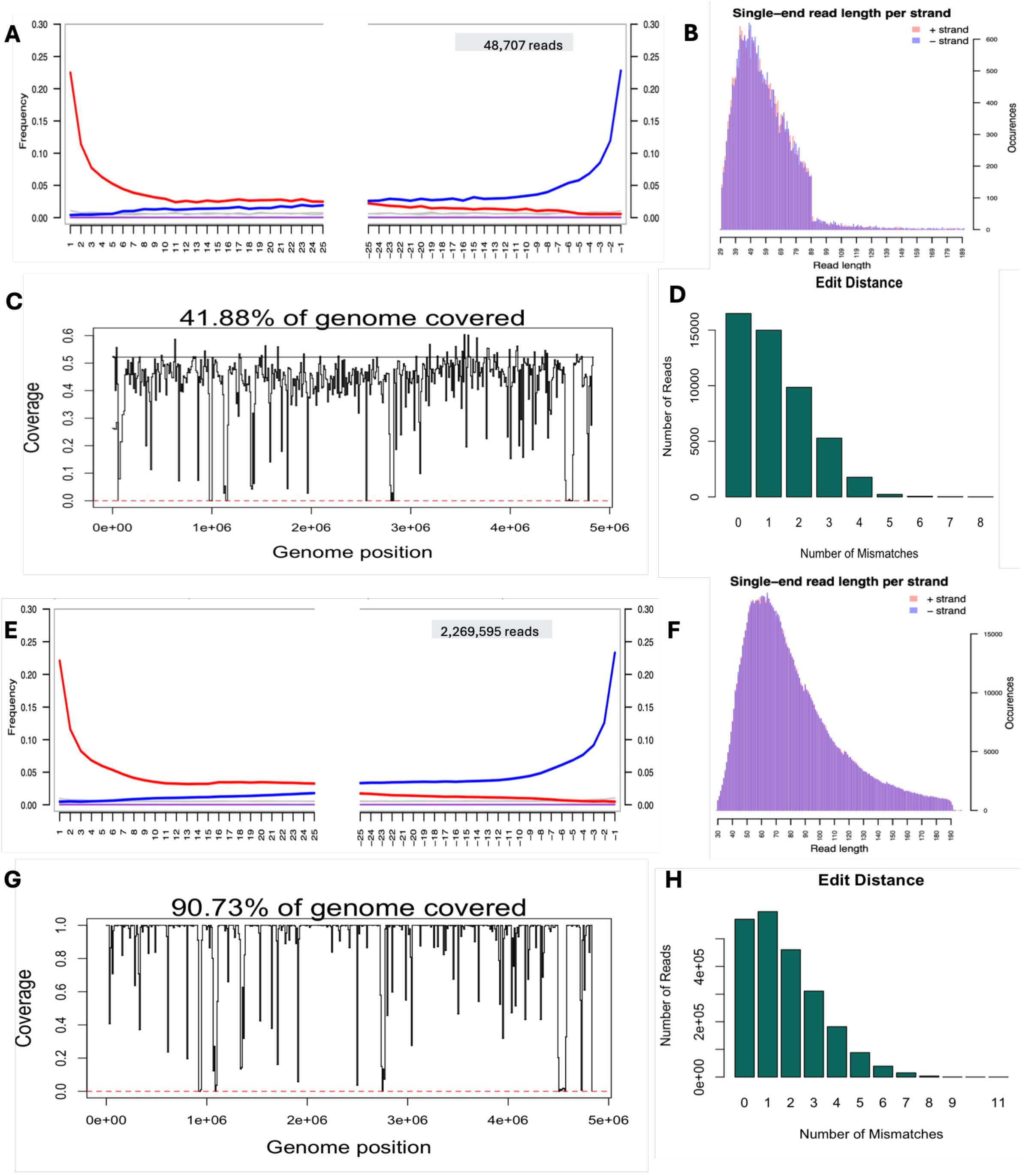


**Fig. S34. Ancient authentication of *Salmonella enterica* subsp. *enterica* Paratyphi C in individual 091-H337bis (HSJN).** Mapping features of the pre-enrichment (A to D) and of the final assembly combining pre- and post-enrichment libraries (E to H). (A and E) Cytosine deamination frequency at read ends. Red, C-to-T at the 5′ end; blue, G-to-A at the 3′ end. Mapped reads are indicated. (B and F) Read length distribution by strand. (C and G) Breadth of genome coverage (pre-enrichment, 41.88%; post-enrichment, 90.73%). (D and H) Edit distance to closely related contemporary genomes; ancient pathogens are defined as those with a maximum mismatch frequency of ≤2.

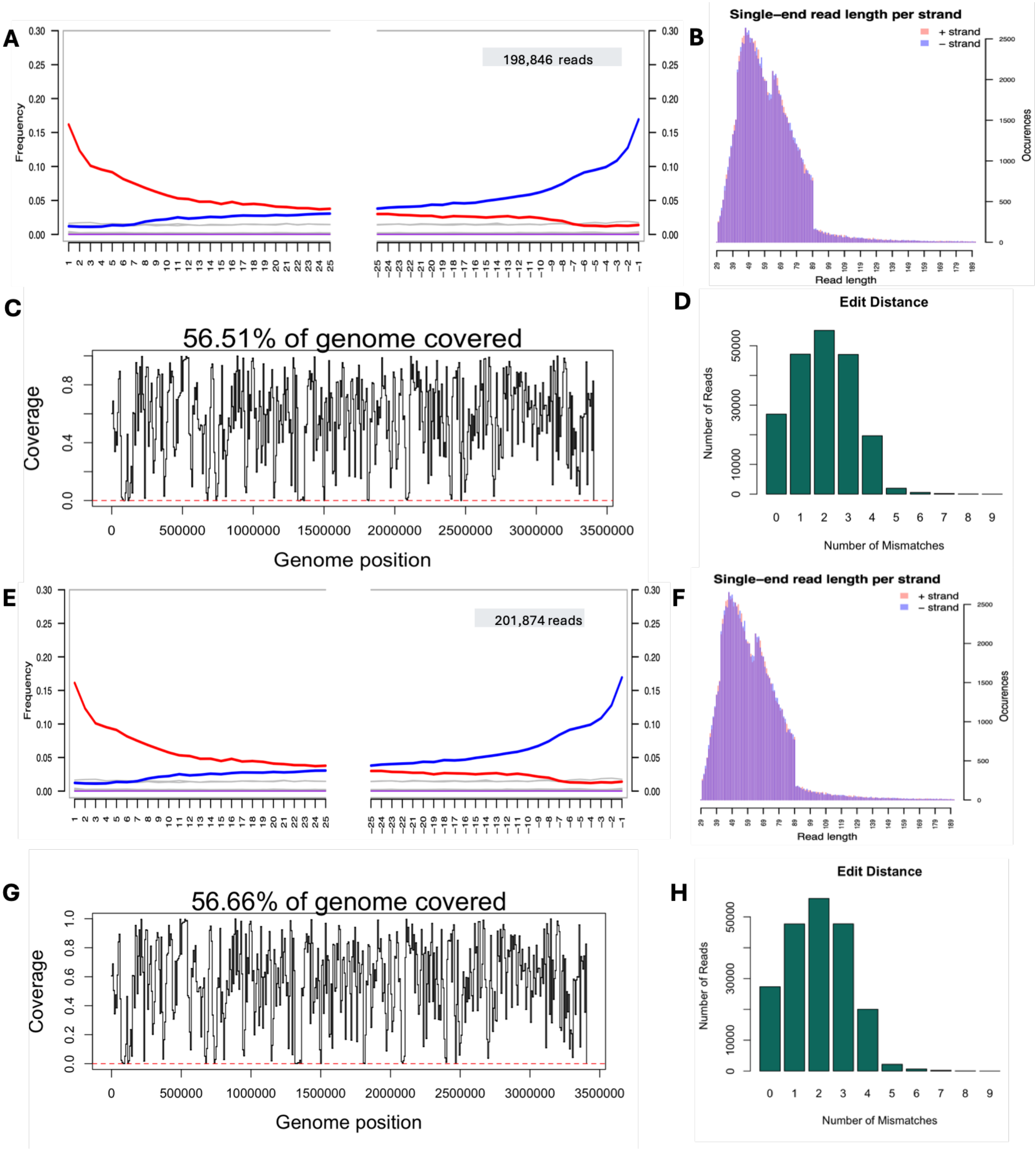


**Fig. S35. Ancient authentication of *Tannerella forsythia* in individual 041-H302 (HSJN).** Mapping features of the pre-enrichment (A to D) and of the final assembly combining pre- and post-enrichment libraries (E to H). (A and E) Cytosine deamination frequency at read ends. Red, C-to-T at the 5′ end; blue, G-to-A at the 3′ end. Mapped reads are indicated. (B and F) Read length distribution by strand. (C and G) Breadth of genome coverage (pre-enrichment, 56.51%; post-enrichment, 56.66%). (D and H) Edit distance to closely related contemporary genomes; ancient pathogens are defined as those with a maximum mismatch frequency of ≤2.

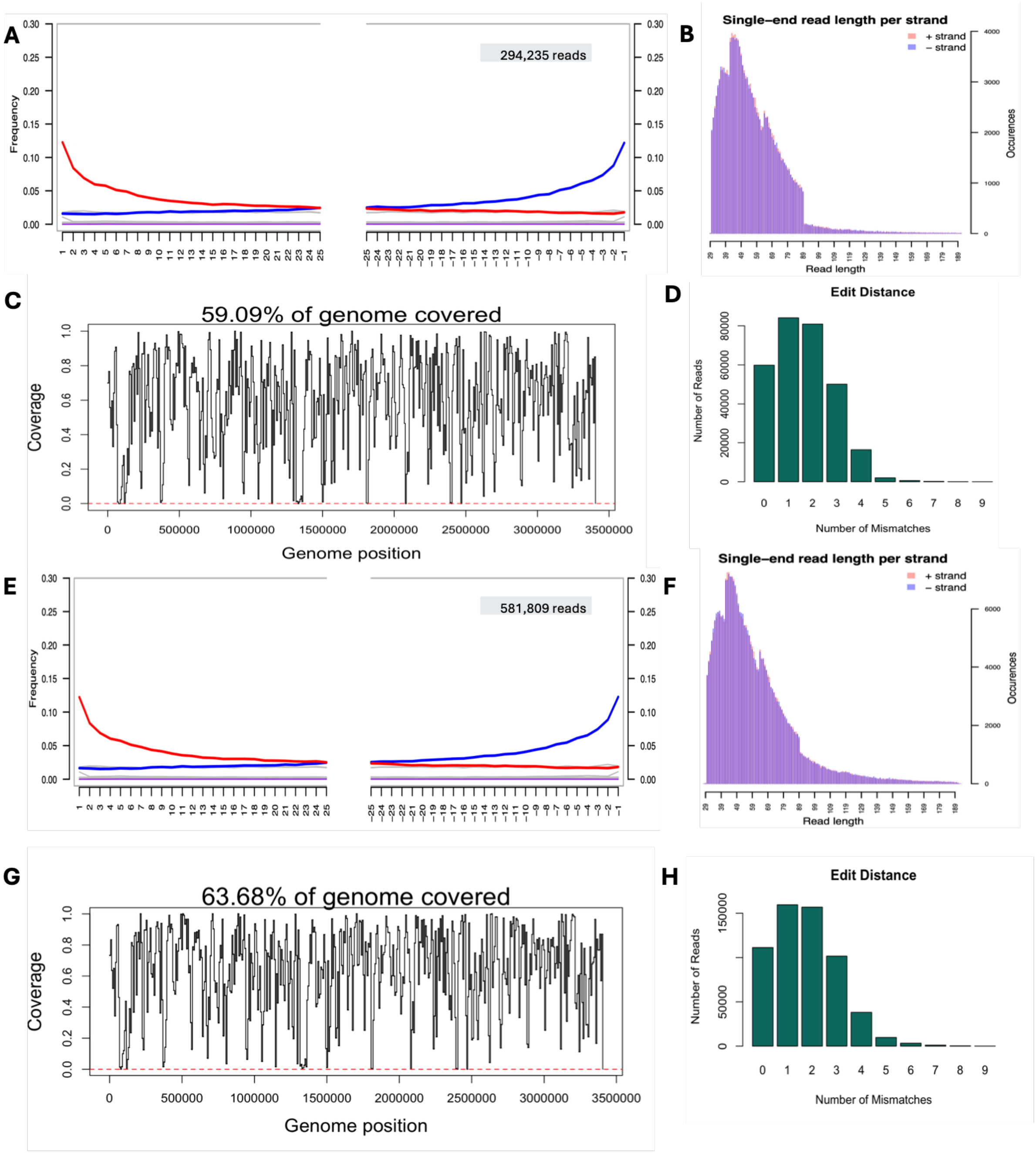


**Fig. S36. Ancient authentication of *Tannerella forsythia* in individual 106-H158c (HSJN).** Mapping features of the pre-enrichment (A to D) and of the final assembly combining pre- and post-enrichment libraries (E to H). (A and E) Cytosine deamination frequency at read ends. Red, C-to-T at the 5′ end; blue, G-to-A at the 3′ end. Mapped reads are indicated. (B and F) Read length distribution by strand. (C and G) Breadth of genome coverage (pre-enrichment, 59.09%; post-enrichment, 63.68%). (D and H) Edit distance to closely related contemporary genomes; ancient pathogens are defined as those with a maximum mismatch frequency of ≤2.

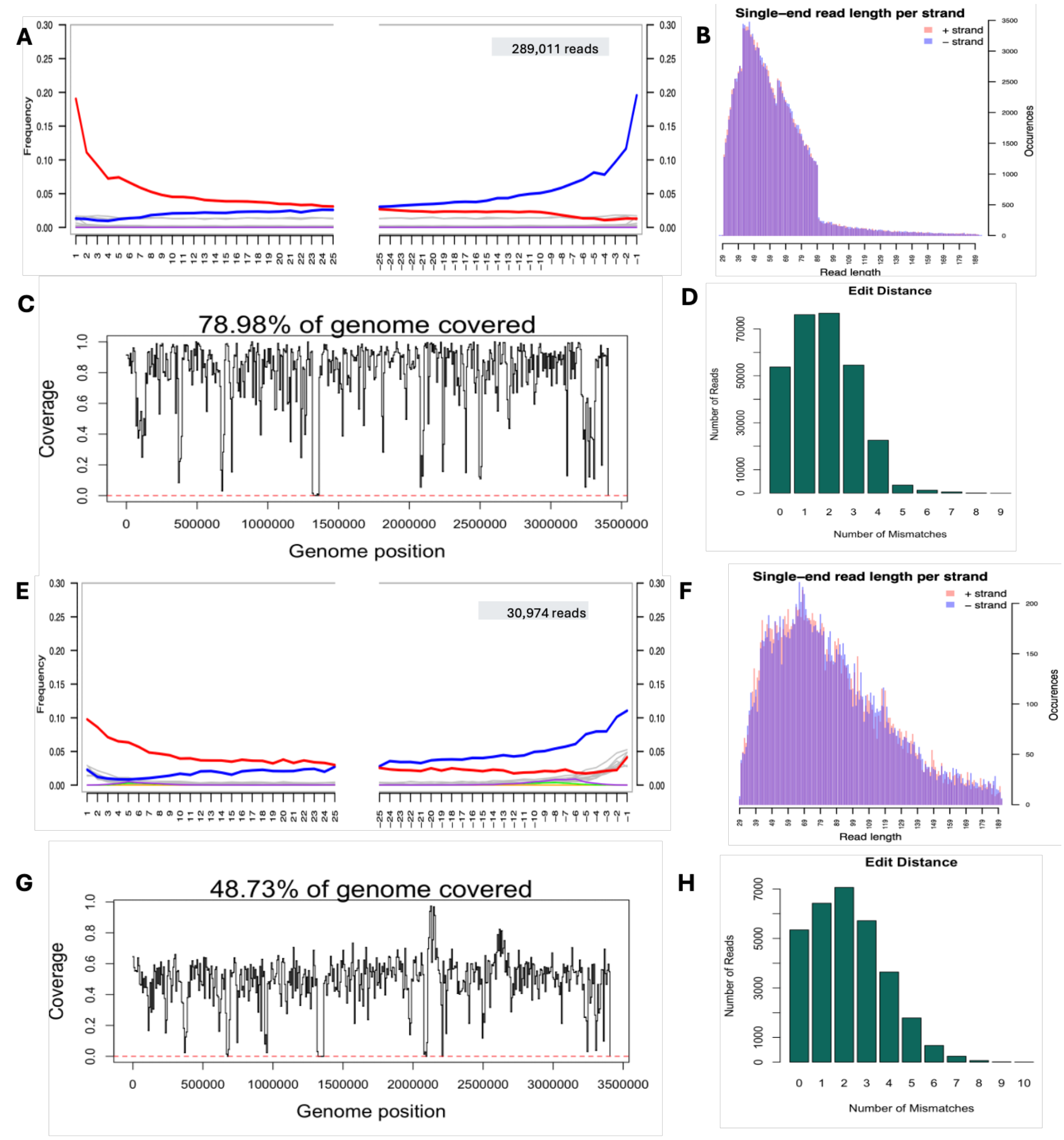


**Fig. S37. Ancient authentication of *Tannerella forsythia* in individual 110-H410c (HSJN, A-D) and CO-20 (La Conchita) (E-H).** (A and E) Cytosine deamination frequency at read ends. Red, C-to-T at the 5′ end; blue, G-to-A at the 3′ end. Mapped reads are indicated. (B and F) Read length distribution by strand. (C and G) Breadth of genome coverage (D and H) Edit distance to closely related contemporary genomes; ancient pathogens are defined as those with a maximum mismatch frequency of ≤2.

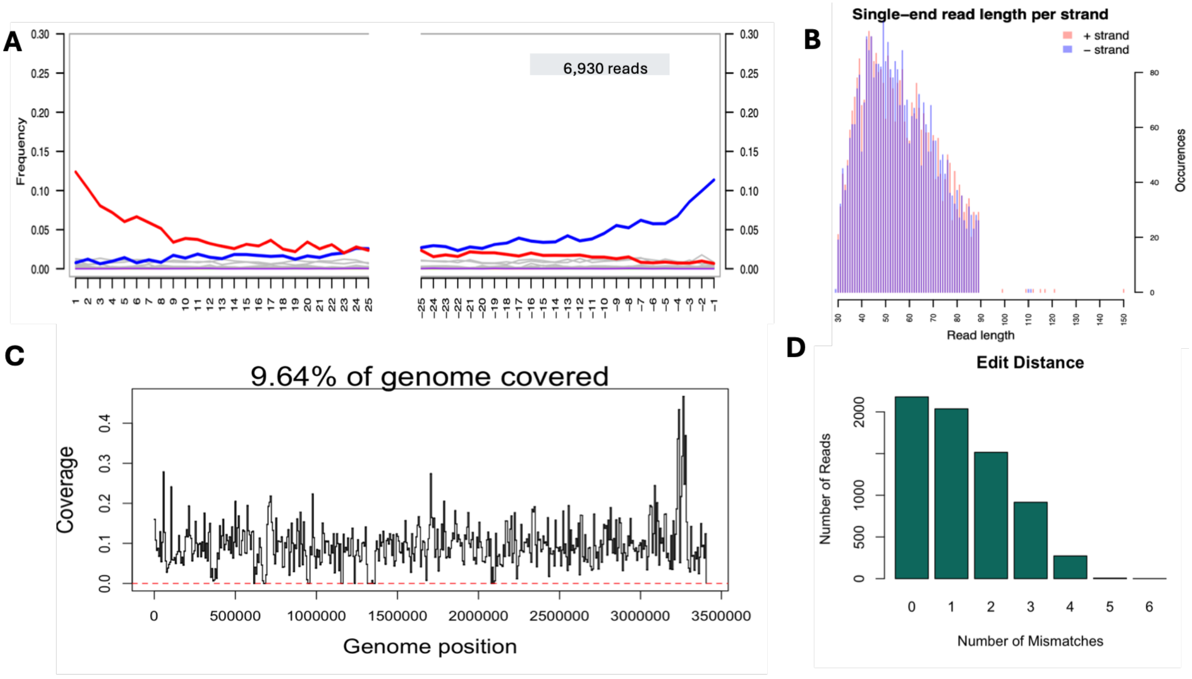


**Fig. S38. Ancient authentication of *Tannerella forsythia* in individual 017-H226 (HSJN).** Mapping features of the pre-enrichment (A to D). (A) Cytosine deamination frequency at read ends. Red, C-to-T at the 5′ end; blue, G-to-A at the 3′ end. Mapped reads are indicated. (B) Read length distribution by strand. (C) Breadth of genome coverage. (D) Edit distance to closely related contemporary genomes; ancient pathogens are defined as those with a maximum mismatch frequency of ≤2.

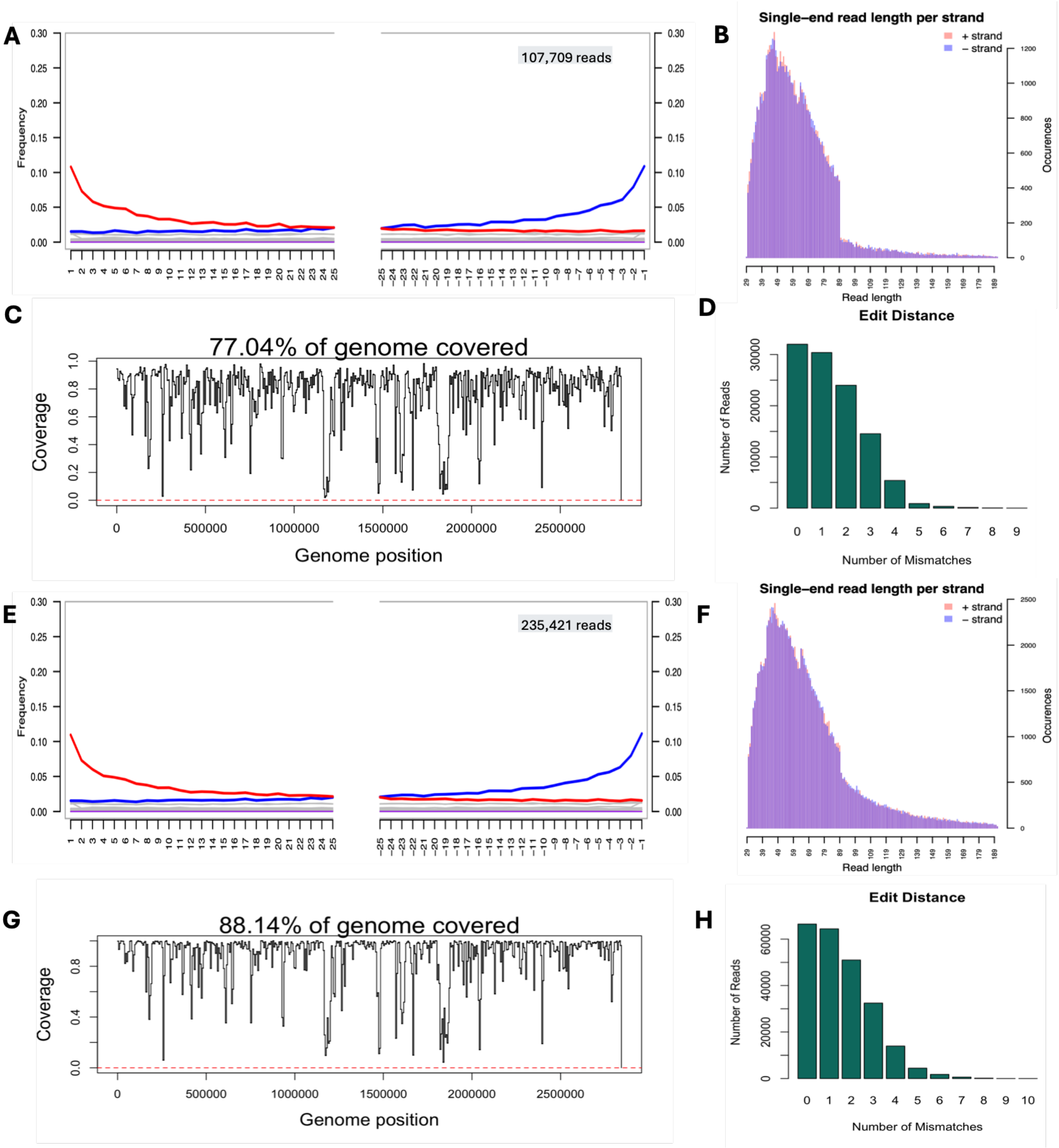



**Fig. S39. Ancient authentication of *Treponema denticola* in individual 106-H158c (HSJN).** Mapping features of the pre-enrichment (A to D) and of the final assembly combining pre- and post-enrichment libraries (E to H). (A and E) Cytosine deamination frequency at read ends. Red, C-to-T at the 5′ end; blue, G-to-A at the 3′ end. Mapped reads are indicated. (B and F) Read length distribution by strand. (C and G) Breadth of genome coverage (pre-enrichment, 77.04%; post-enrichment, 88.14%). (D and H) Edit distance to closely related contemporary genomes; ancient pathogens are defined as those with a maximum mismatch frequency of ≤2.

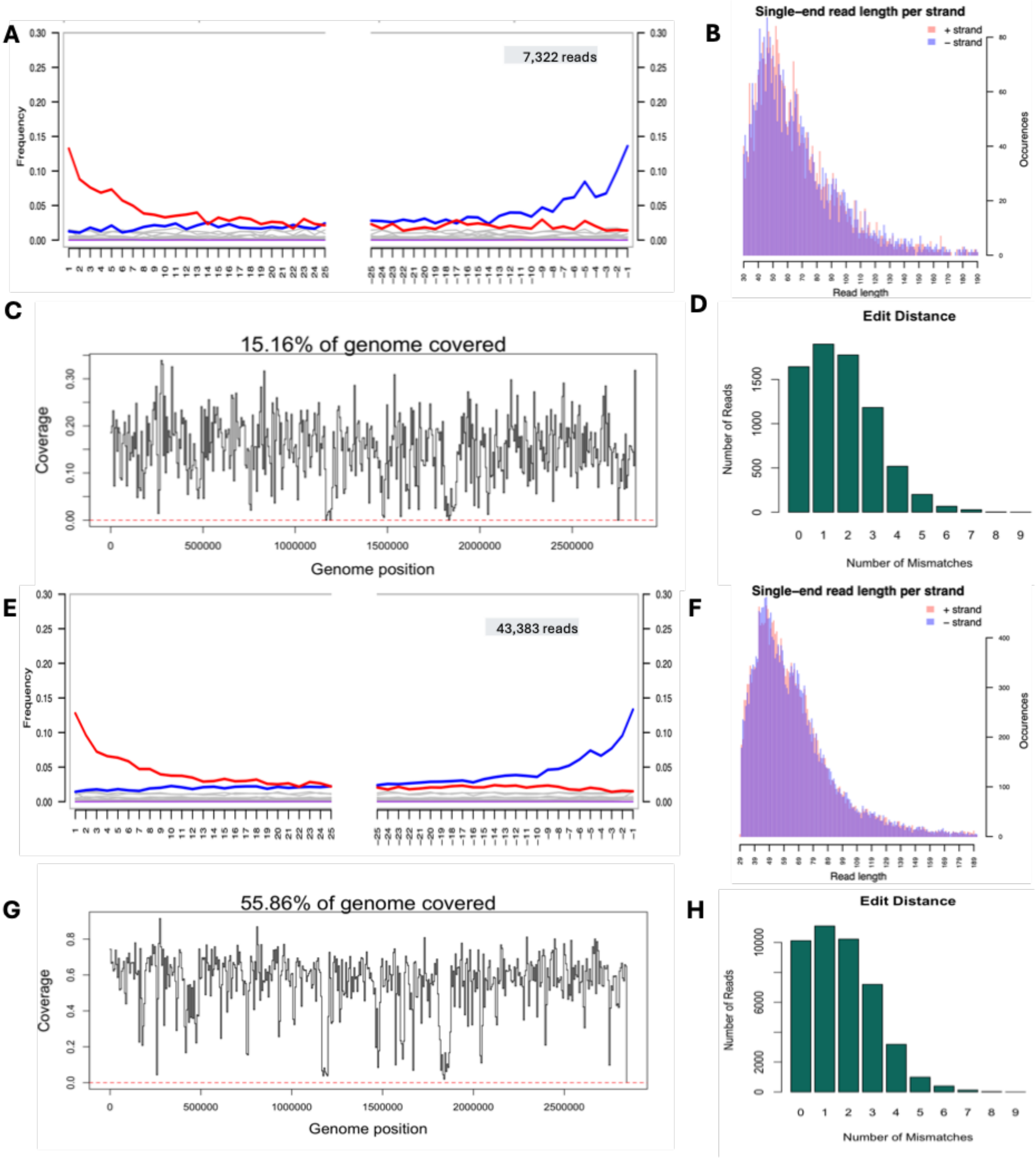


**Fig. S40. Ancient authentication of *Treponema denticola* in individual 108-H330c (HSJN).** Mapping features of the pre-enrichment (A to D) and of the final assembly combining pre- and post-enrichment libraries (E to H). (A and E) Cytosine deamination frequency at read ends. Red, C-to-T at the 5′ end; blue, G-to-A at the 3′ end. Mapped reads are indicated. (B and F) Read length distribution by strand. (C and G) Breadth of genome coverage (pre-enrichment, 15.16%; post-enrichment, 55.86%). (D and H) Edit distance to closely related contemporary genomes; ancient pathogens are defined as those with a maximum mismatch frequency of ≤2.

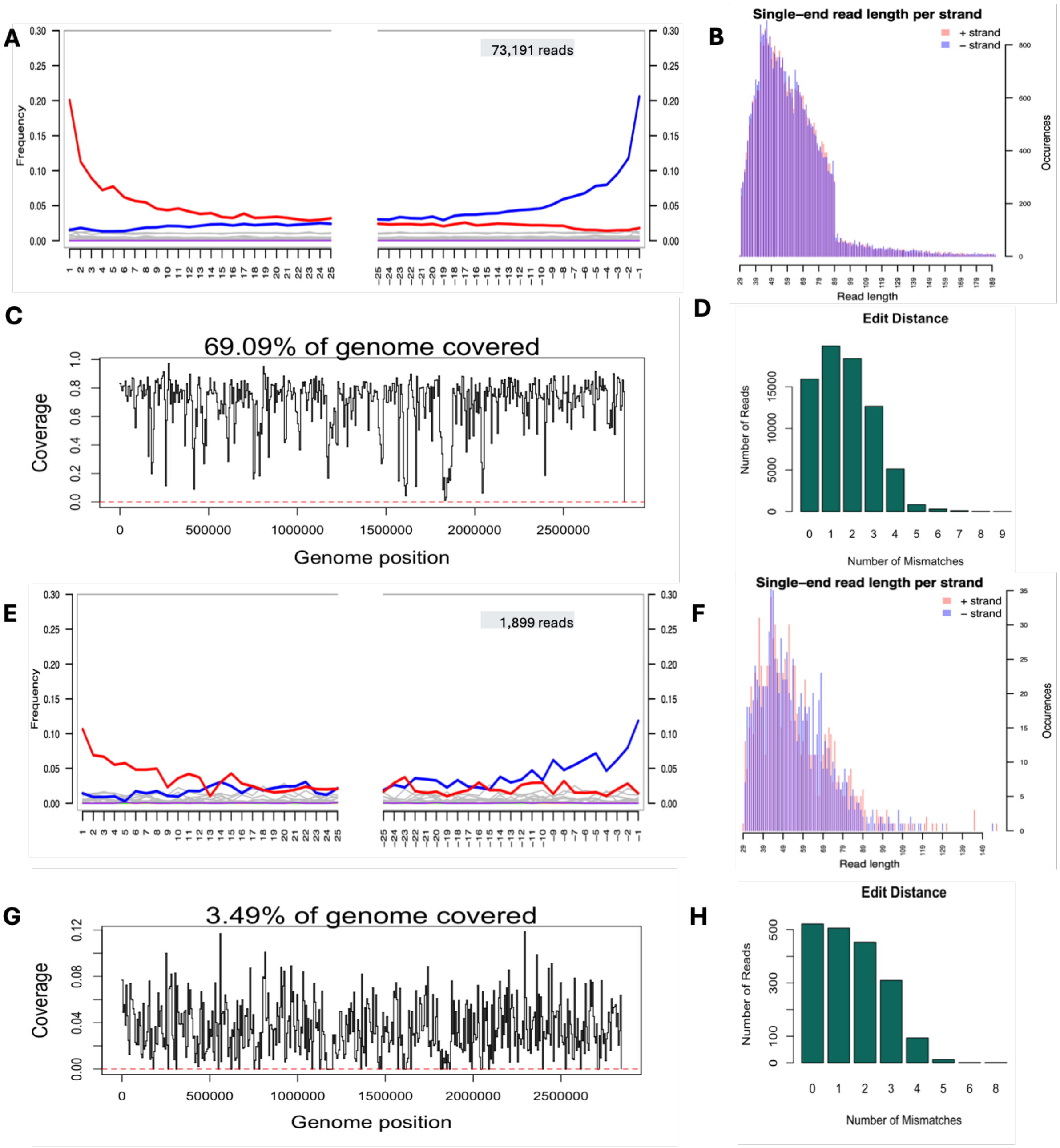



**Fig. S41. Ancient authentication of *Treponema denticola* in individual 110-H410c (A-D) and 099-H402 (E-H).** (A and E) Cytosine deamination frequency at read ends. Red, C-to-T at the 5′ end; blue, G-to-A at the 3′ end. Mapped reads are indicated. (B and F) Read length distribution by strand. (C and G) Breadth of genome coverage. (D and H) Edit distance to closely related contemporary genomes; ancient pathogens are defined as those with a maximum mismatch frequency of ≤2.

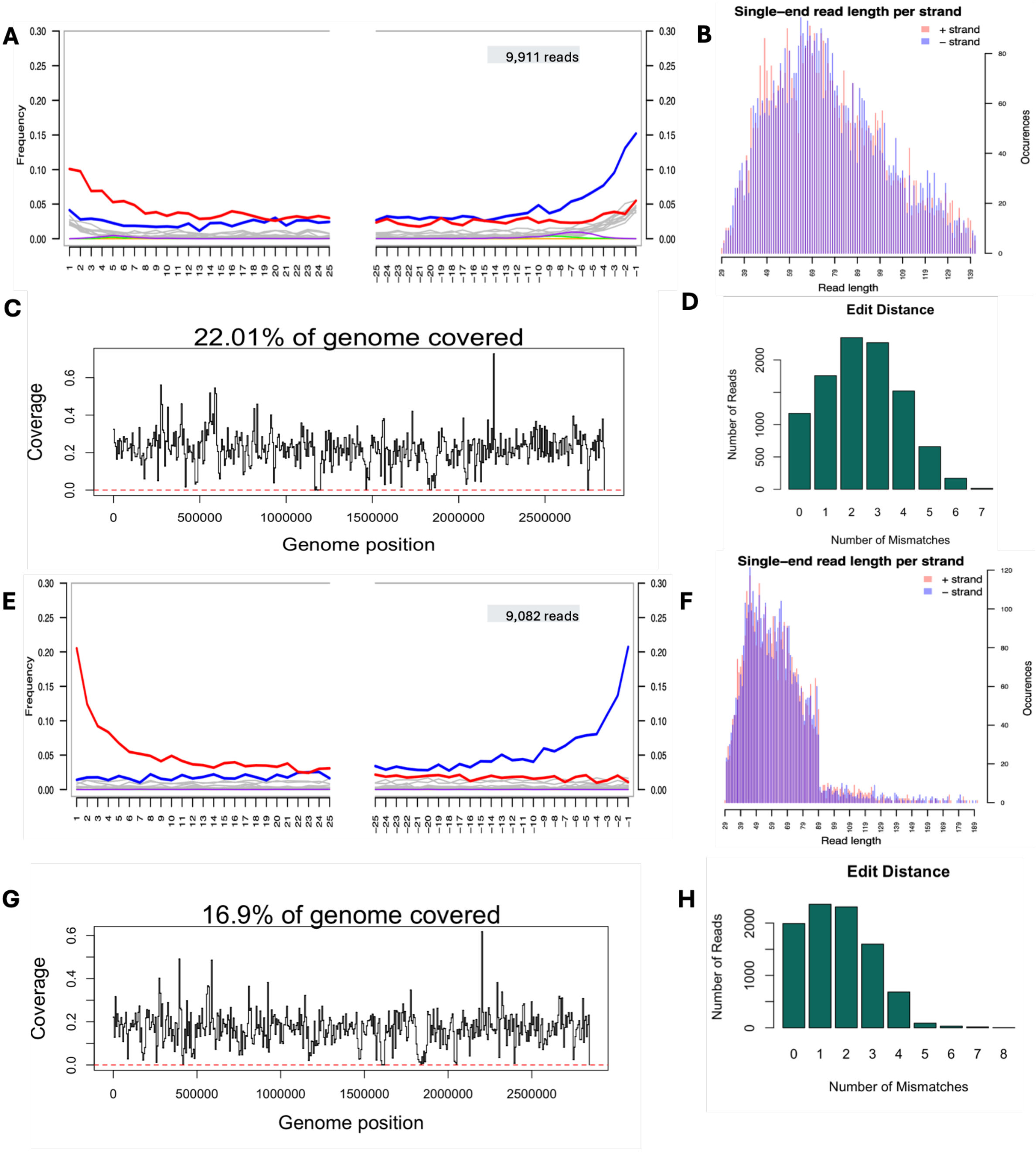



**Fig. S42. Ancient authentication of *Treponema denticola* in individual CO-09 (La Conchita, A-D) and 109-H402c (HSJN, E-H).** (A and E) Cytosine deamination frequency at read ends. Red, C-to-T at the 5′ end; blue, G-to-A at the 3′ end. Mapped reads are indicated. (B and F) Read length distribution by strand. (C and G) Breadth of genome coverage. (D and H) Edit distance to closely related contemporary genomes; ancient pathogens are defined as those with a maximum mismatch frequency of ≤2.

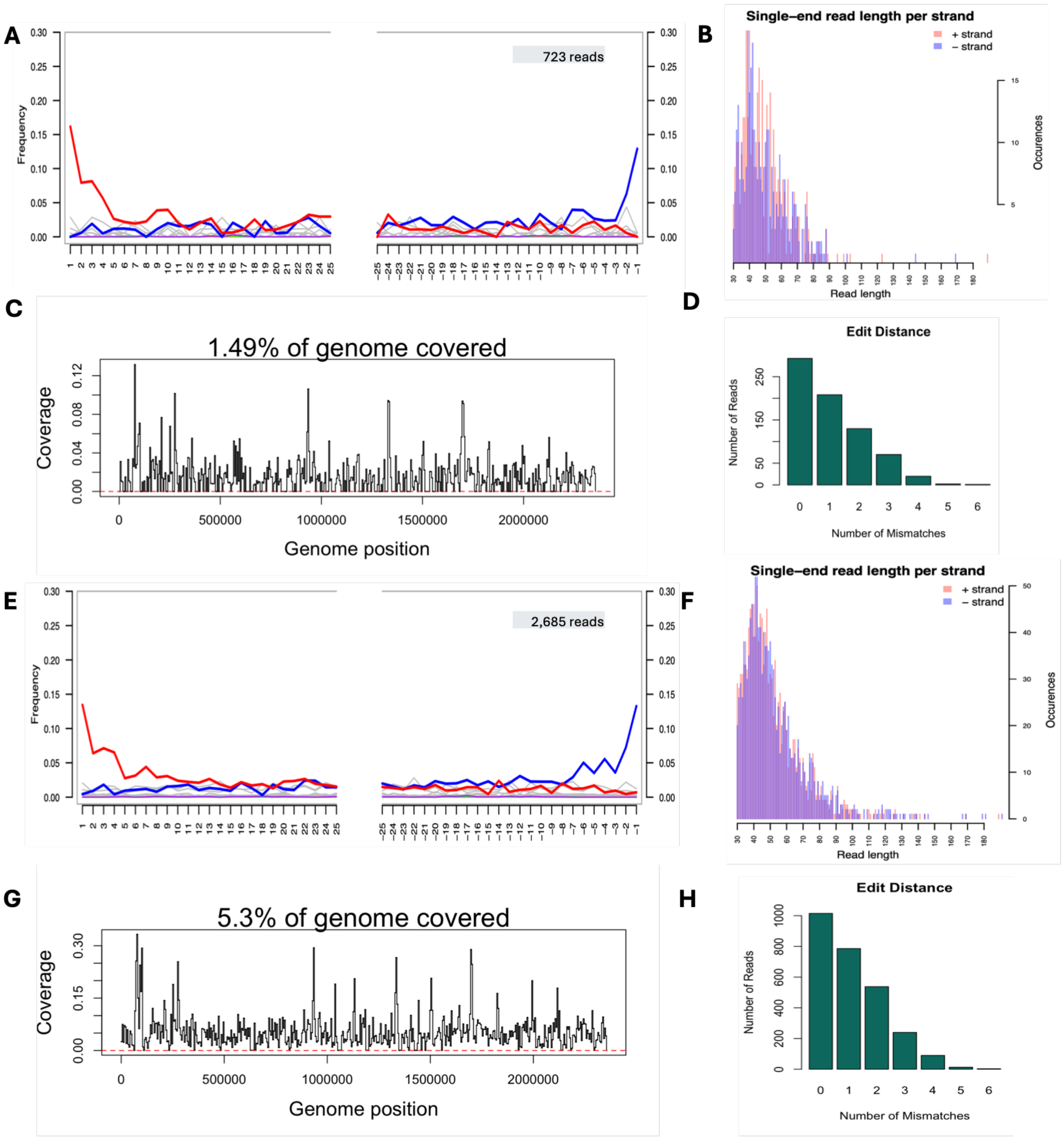


**Fig. S43. Ancient authentication of *Porphyromonas gingivalis* in individual 091-H337 (HSJN).** Mapping features of the pre-enrichment (A to D) and of the final assembly combining pre- and post-enrichment libraries (E to H). (A and E) Cytosine deamination frequency at read ends. Red, C-to-T at the 5′ end; blue, G-to-A at the 3′ end. Mapped reads are indicated. (B and F) Read length distribution by strand. (C and G) Breadth of genome (pre-enrichment, 1.49%; post-enrichment, 5.3%). (D and H) Edit distance to closely related contemporary genomes; ancient pathogens are defined as those with a maximum mismatch frequency of ≤2.

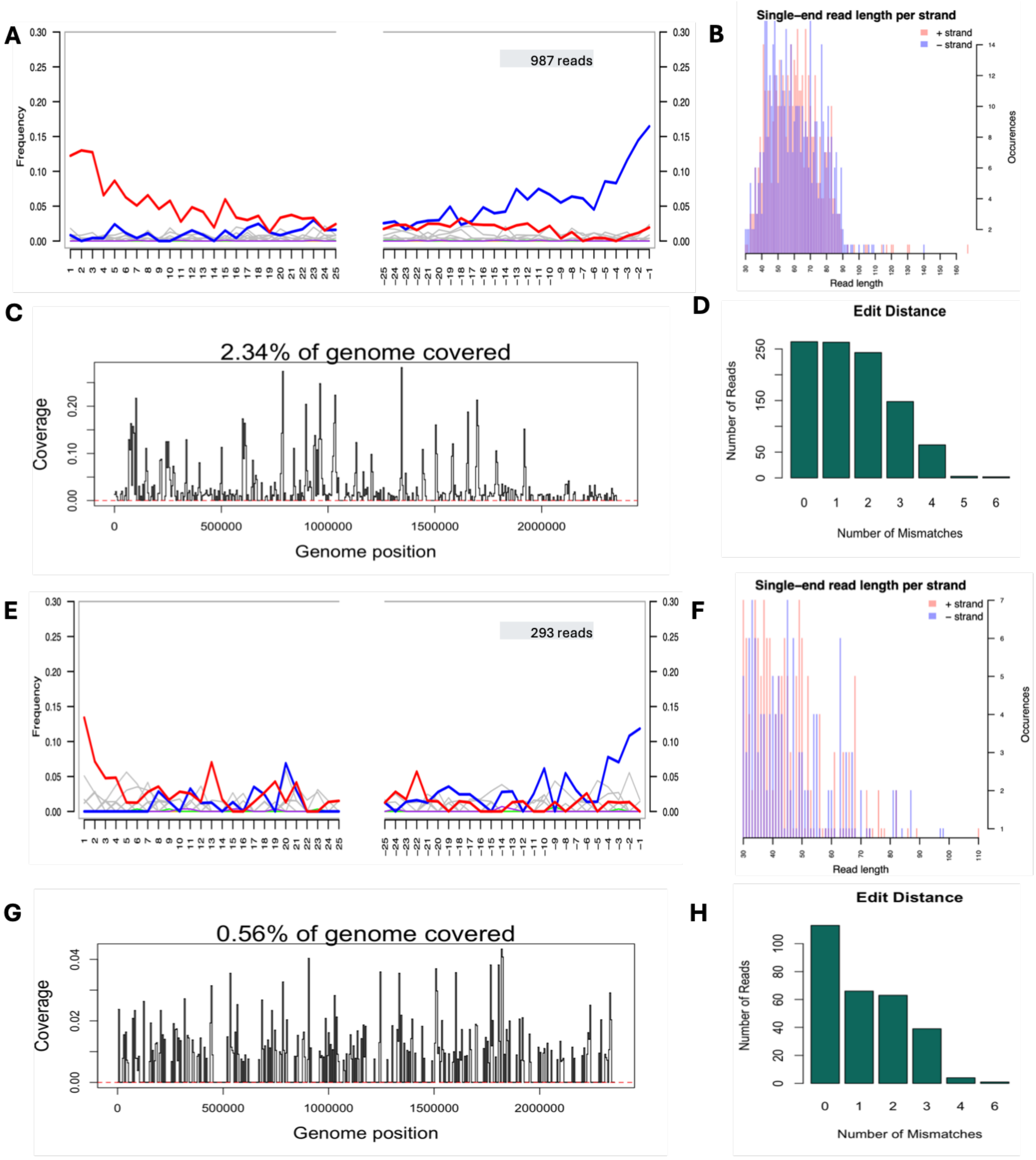


**Fig. S44. Ancient authentication of *Porphyromonas gingivalis* in individual 063-H338 (A-D) and 022-H239 (E-H) from HSJN.** (A and E) Cytosine deamination frequency at read ends. Red, C-to-T at the 5′ end; blue, G-to-A at the 3′ end. Mapped reads are indicated. (B and F) Read length distribution by strand. (C and G) Breadth of genome coverage. (D and H) Edit distance to closely related contemporary genomes; ancient pathogens are defined as those with a maximum mismatch frequency of ≤2

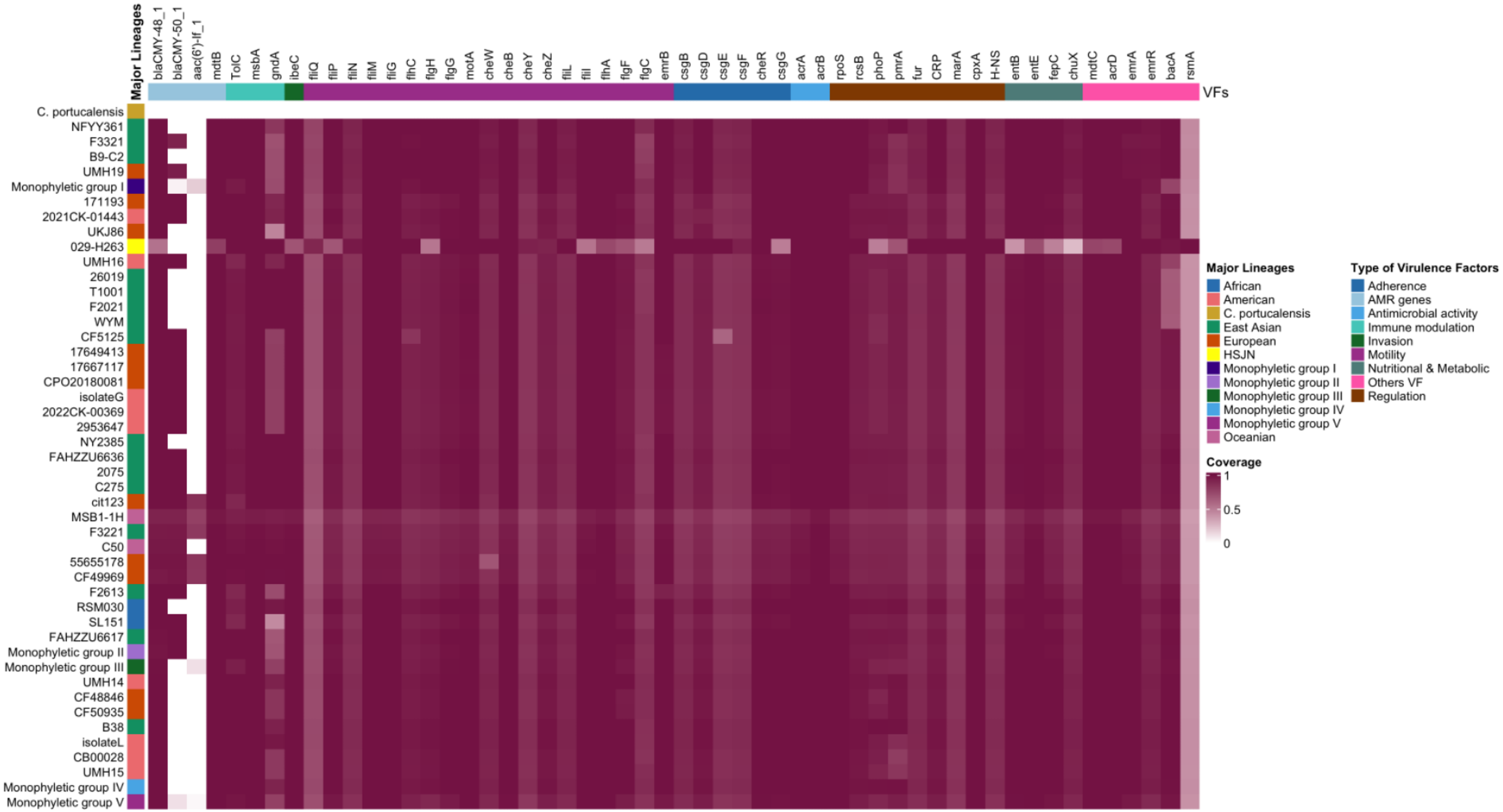


**Figure S45. Absence and presence heatmap of *Citrobacter freundii*** across the ancient and modern lineages aligned with the phylogeny in Fig. S46.

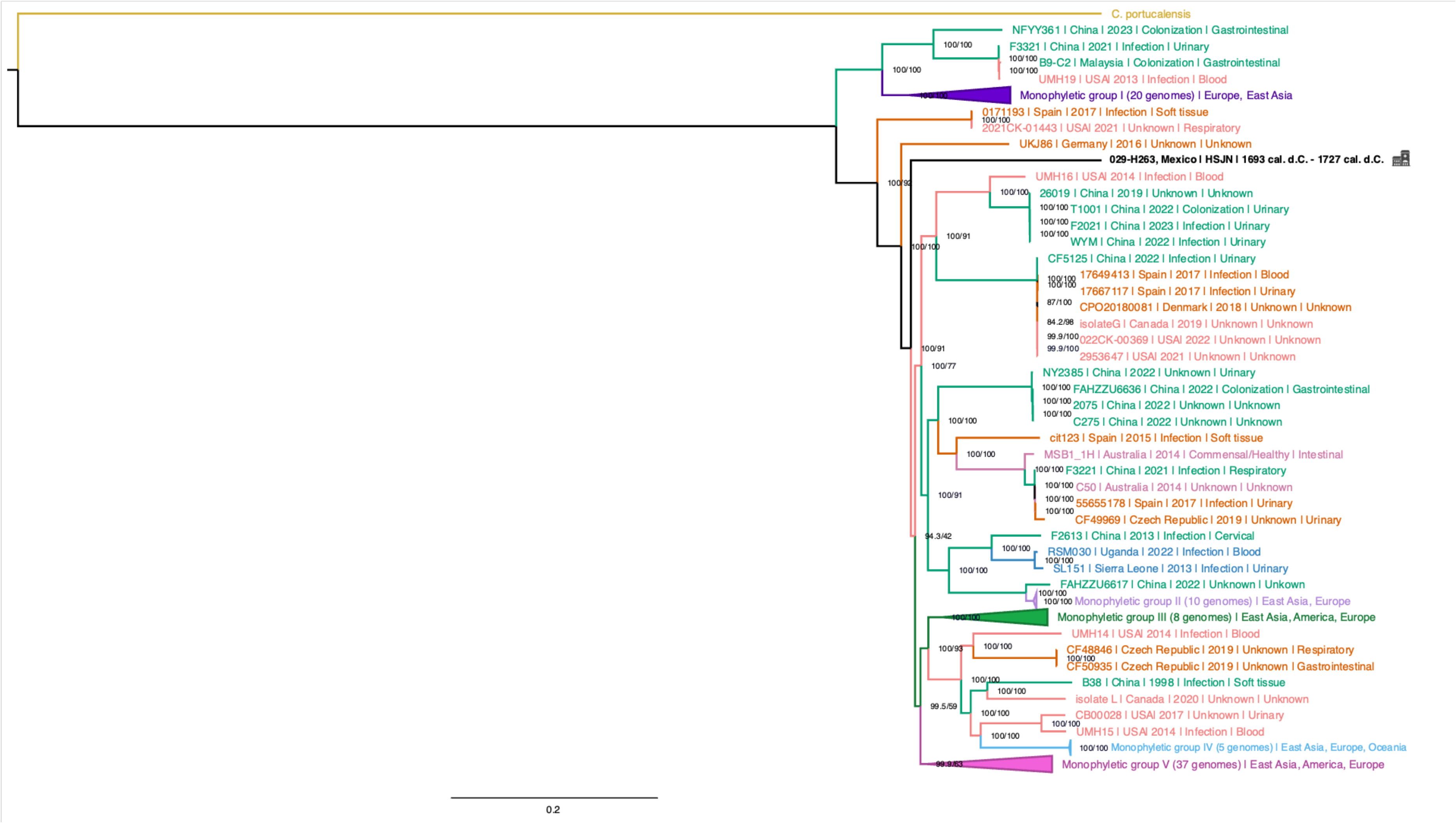



**Figure S46. Phylogeny of *Citrobacter freundii*.** ML phylogenetic tree highlighting the historical genome recovered from the HSJN highlighted in yellow.

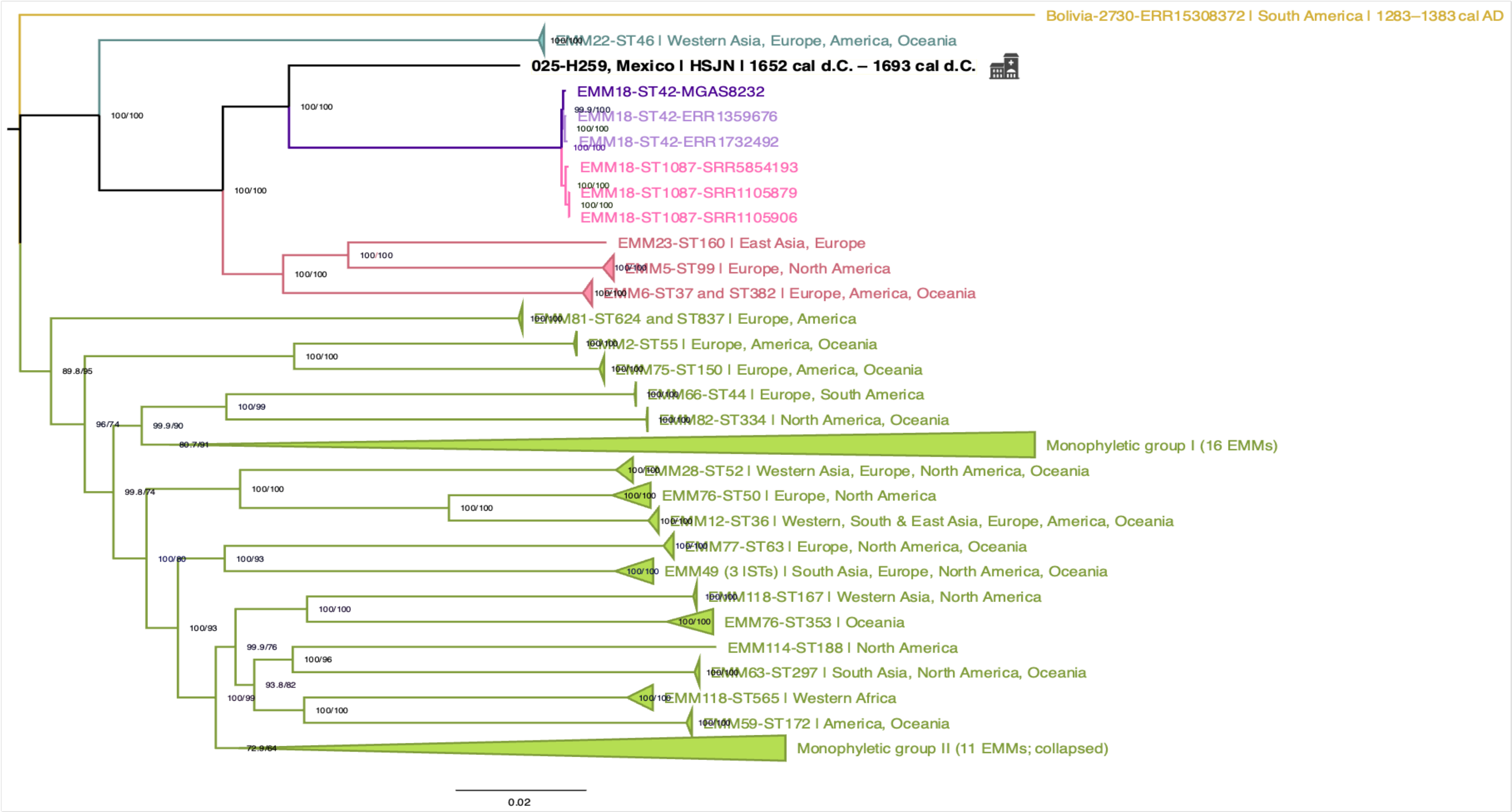


**Fig. S47. Evolutionary relationships of ancient and modern *Streptococcus pyogenes* genomes.** Maximum-likelihood (ML) phylogenetic tree comparing ancient and modern *S. pyogenes* genomes. The ancient genome reconstructed in this study (025-H259, colonial Mexico City) is highlighted in bold text with a site icon. A previously published ancient genome from South America (Bolivia-2730-ERR15308372) occupies a basal position.

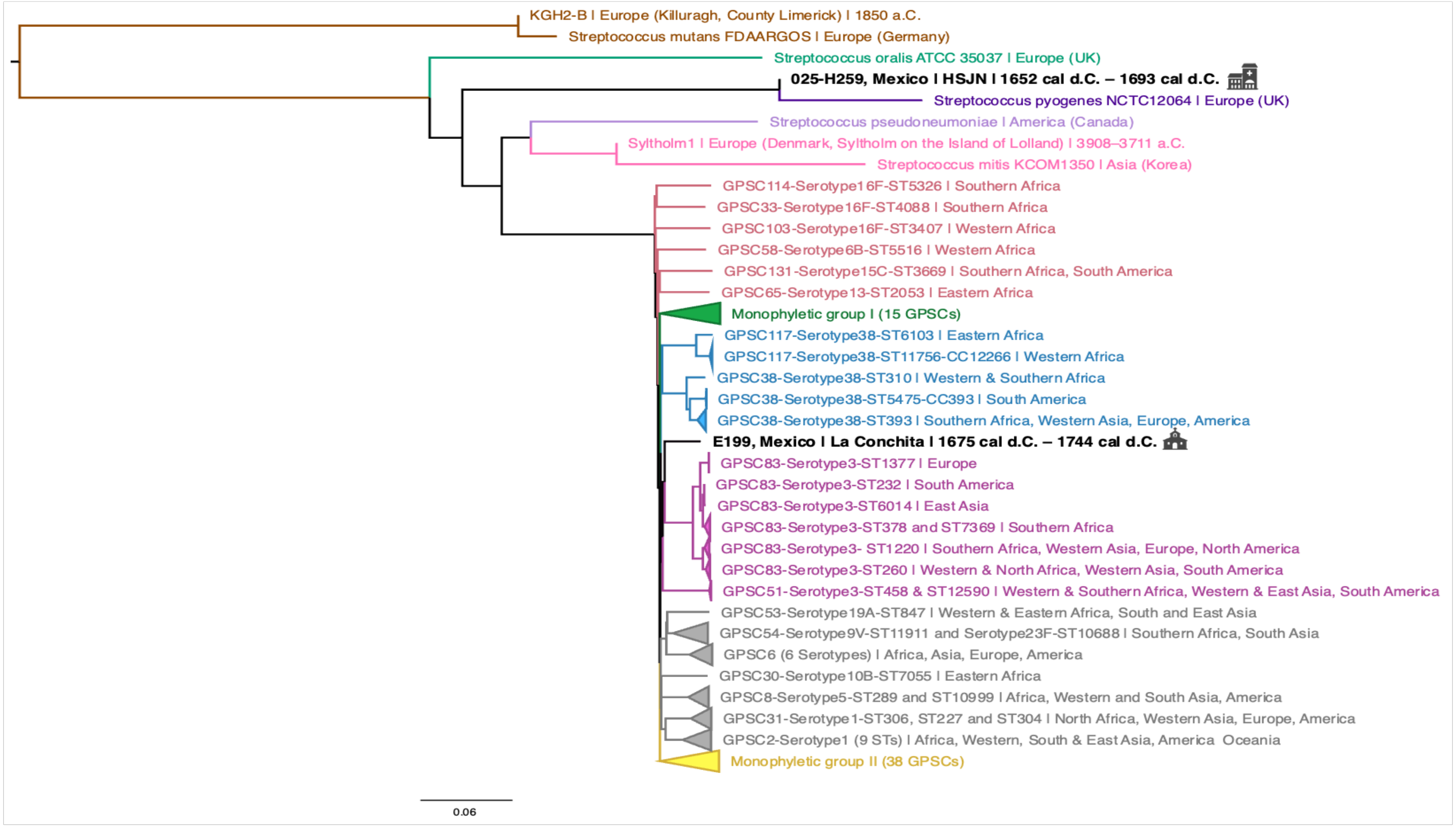

KGH2-B | Europe (Killuragh, County Limerick) | 1850 a.C.
Streptococcus mutans FDAARGOS | Europe (Germany)
Streptococcus oralis ATCC 35037 | Europe (UK)
025-H259, Mexico | HSJN | 1652 cal d.C. – 1693 cal d.C.
Streptococcus pyogenes NCTC12064 | Europe (UK)
Streptococcus pseudoneumoniae | America (Canada)
Syltholm1 | Europe (Denmark, Syltholm on the Island of Lolland) | 3908–3711 a.C.
Streptococcus mitis KCOM1350 | Asia (Korea)
GPSC114-Serotype16F-ST5326 | Southern Africa
GPSC33-Serotype16F-ST4088 | Southern Africa
GPSC103-Serotype16F-ST3407 | Western Africa
GPSC58-Serotype6B-ST5516 | Western Africa
GPSC131-Serotype15C-ST3669 | Southern Africa, South America
GPSC65-Serotype13-ST2053 | Eastern Africa
Monophyletic group I (15 GPSCs)
GPSC117-Serotype38-ST6103 | Eastern Africa
GPSC117-Serotype38-ST11756-CC12266 | Western Africa
GPSC38-Serotype38-ST310 | Western & Southern Africa
GPSC38-Serotype38-ST5475-CC393 | South America
GPSC38-Serotype38-ST393 | Southern Africa, Western Asia, Europe, America
E199, Mexico | La Conchita | 1675 cal d.C. – 1744 cal d.C.
GPSC83-Serotype3-ST1377 | Europe
GPSC83-Serotype3-ST232 | South America
GPSC83-Serotype3-ST6014 | East Asia
GPSC83-Serotype3-ST378 and ST7369 | Southern Africa
GPSC83-Serotype3- ST1220 | Southern Africa, Western Asia, Europe, North America
GPSC83-Serotype3-ST260 | Western & North Africa, Western Asia, South America
GPSC51-Serotype3-ST458 & ST12590 | Western & Southern Africa, Western & East Asia, South America
GPSC53-Serotype19A-ST847 | Western & Eastern Africa, South and East Asia
GPSC54-Serotype9V-ST11911 and Serotype23F-ST10688 | Southern Africa, South Asia
GPSC6 (6 Serotypes) | Africa, Asia, Europe, America
GPSC30-Serotype10B-ST7055 | Eastern Africa
GPSC8-Serotype5-ST289 and ST10999 | Africa, Western and South Asia, America
GPSC31-Serotype1-ST306, ST227 and ST304 | North Africa, Western Asia, Europe, America
GPSC2-Serotype1 (9 STs) | Africa, Western, South & East Asia, America  Oceania
Monophyletic group II (38 GPSCs)
0.06

**Figure S48. Phylogeny of ancient colonial *Streptococcus* genomes.** Neighbor-Joining (NJ) phylogenetic tree illustrating the evolutionary relationships of ancient and modern reference streptococcal genomes. Genomes reconstructed in this study from colonial Mexico City context are highlighted in bold text with site icons: 025-H259 (*Streptococcus pyogenes*, HSJN) and E199 (*Streptococcus pneumoniae*, La Conchita). Previously published ancient genomes (*S. mutans* and *S. mitis*) are included for comparison alongside modern reference lineages, and Global Pneumococcal Sequence Clusters (GPSCs).

#### Tables

Suplementary Material File 1

36. Ávila-Arcos MC, Sandoval-Velasco M, Schroeder H, Carpenter ML, Malaspinas AS, Wales N, et al. Comparative performance of two whole-genome capture methodologies on

ancient DNA Illumina libraries. Methods Ecol Evol. 2015 Jun 1;6(6):725–34. doi:10.1111/2041-210X.12353
